# A quantitative law for predicting genetic perturbation responses from fewer measurements

**DOI:** 10.64898/2026.12.18.775408

**Authors:** Lijiayu Deng, Jiayu Wen

**Affiliations:** John Curtin School of Medical Research, Australian National University, Canberra, Australia; ARC Centre of Excellence for the Mathematical Analysis of Cellular Systems, Canberra, Australia

**Author notes:** Contributing authors.

**Keywords:** Perturb-seq, perturbation response prediction, response decomposition, partner-coverage law, molecular organization, complex coherence, predictive experimental design, perturbation selection

## Abstract

Perturbation atlases cannot measure every knockdown in every cellular context. A central challenge is to determine which additional measurements will improve prediction and by how much. Here we introduce Quorum, a framework that links molecular response sharing and experimental coverage to the expected predictive gains from new measurements. Decomposing transcriptional responses into magnitude along a common response and orthogonal direction reveals distinct determinants: genetic dependencies inform magnitude, whereas measured complex partners inform direction. Withholding partner responses reduced direction recovery among complex members by 80–90% in four cell lines despite unchanged annotations. We derive a partner-coverage law that distinguishes insufficient coverage from limited shared information and forecasts gains from additional partner measurements. Recovery forecasts fell within observed 95% confidence intervals in 53 of 58 partner-count groups across nine datasets spanning seven cell types. In an independent retrospective genome-wide screen, selection by expected gain achieved matched direction recovery with 35–51% fewer knockdowns than random selection. Completing partner coverage of assigned molecular complexes was predicted to recover only 3.4–6.1% of missing direction, while shared transcriptional programmes revealed opportunities for complementary measurements. Quorum turns perturbation predictability into a quantitative guide for experimental design, identifying which measurements can expand the predictive reach of an atlas and where complementary information is needed.

## Introduction

Perturb-seq couples pooled genetic perturbations with single-cell RNA sequencing, profiling thousands of transcriptional responses in one experiment[1, 2]. Because these responses vary across cell types and states[3], exhaustive measurement is impractical, and a central ambition of virtual-cell research is to predict the consequences of unmeasured perturbations[4, 5]. The predictive reach of an atlas depends on which perturbations it contains, yet the value of a measurement for predicting the others is rarely quantified. After a pilot screen, should the next experiment measure another subunit of an already sampled protein complex or the first member of a different assembly? These choices may differ substantially in how much they improve predictions of the remaining unmeasured perturbations. We ask what determines that improvement and whether it can be estimated before the experiment is performed.

Computational approaches exploit prior biological knowledge through networks of gene relationships, heterogeneous knowledge graphs and pretrained representations[6–11]. Despite these advances, simple models remain competitive with more complex architectures in several prediction settings[12–15], although calibrated metrics can change this ranking[16]. This raises a fundamental question about the sources of predictive information. If existing biological knowledge and measurements contain the information needed to predict a response, better models may unlock it. If the relevant information is absent from these resources, improving prediction requires additional biological knowledge or experimental observations. Distinguishing these possibilities helps determine how progress can be made through better models, richer biological knowledge and more informative experiments.

Aggregate prediction scores can obscure the sources of predictive information because they combine performance on different response components. Responses to different knockdowns can share broad transcriptional changes while retaining variation that distinguishes the interventions. Knockdowns of a mitochondrial gene and an RNA-processing gene, for example, may induce similar changes in proliferation and stress programmes while differing elsewhere in the transcriptome. A model that reproduces only the common response can achieve a high score while recovering little of what distinguishes the two interventions. Recent studies have shown that common responses contribute substantially to conventional metrics and that considerable structure lies beyond them[17–20]. Identifying the sources of predictive information therefore requires assessing variation along the common response separately from the remaining response direction.

The molecular organization of the cell provides a biological basis for understanding how response direction is shared among perturbations. Disrupting different members of a protein complex can produce related consequences, and response similarity recovers known complexes[2]. Genes with similar fitness effects across cell lines frequently share molecular functions[21, 22], while resources such as CORUM and hu.MAP describe protein assemblies in increasing detail[23, 24]. Knowing that two genes belong to the same complex does not specify the consequences of knocking down either. The annotation identifies a relationship through which the measured response of one gene may inform the unmeasured response of the other. Its predictive value may therefore depend on which related perturbations have already been measured: the same relationship may be highly informative in one screen and contribute little in another.

This distinction identifies two different limitations of prediction through complex partners. Consider two genes that are equally poorly predicted. The first belongs to a complex whose members respond similarly but have rarely been measured; the second belongs to a complex whose members share little of their responses. Measuring additional partners of the first could substantially improve its prediction, whereas measuring every partner of the second may add little. Existing annotations identify which genes are related, but do not quantify how much of their responses is shared, how much of that shared information existing measurements have already captured, or how much remains to be gained. Our central aim is to establish a quantitative relationship between molecular response sharing, existing experimental coverage and the predictive gains available from additional measurements.

These quantities have direct consequences for experimental design. Selection methods such as IterPert, which incorporates biological priors into rounds of active learning, and GraphReach, which prioritizes perturbations by their reach across a knowledge graph, guide the choice of informative experiments[25, 26]; related work has examined how measurements complement prior knowledge[27]. The predictive value of a candidate measurement depends on how much information it can add to what is already known. A highly connected gene may be informative when its partners are rarely sampled, yet add little once their shared responses are characterized. Estimating these marginal gains would allow experimental budgets to account for diminishing returns and identify where other sources of information are needed. Genomic selection offers a conceptual precedent, using expected prediction reliability to guide the choice of individuals to phenotype[28]. We investigate whether molecular response sharing provides an analogous basis for the design of genetic perturbation screens.

Here we introduce Quorum, a framework for quantifying how predictive information is organized across perturbation responses, how it accumulates through measurement, and where additional sources of information are needed. Separating each response into its magnitude along the common response and its orthogonal direction reveals distinct predictive determinants: genetic dependencies inform magnitude, whereas direction depends strongly on measured responses of partners identified through complex annotations. We derive a partner-coverage law, *R*(*n*) = *ρn/*(*n* + *λ*), in which the coherence *ρ* is the fraction of direction shared among complex members, *n* is the number of measured partners and the half-saturation count *λ* is the number of measured partners at which half of that shared fraction is recovered. The law distinguishes limited experimental coverage from limited shared information and forecasts the benefit of additional measurements. We further show how molecular cores, functional co-dependency and the representation of molecular assemblies in a screen shape the predictive value of particular partners. These principles guide the selection of informative perturbations in retrospective acquisition experiments, including independent genome-wide screens. Finally, by examining reproducible direction beyond annotated complex coverage, we identify shared transcriptional programmes and complementary opportunities for prediction through cross-context and selected-readout measurements. Quorum thus connects the molecular organization of the cell to the design of perturbation atlases whose predictive reach extends beyond the responses they directly measure.

## Results

### Study design linking perturbation predictability to experimental selection

Estimating the predictive value of a new measurement requires understanding what makes perturbation responses predictable, how these predictive relationships vary across cellular contexts, and whether they can guide experimental selection in independent screens. We therefore analysed CRISPR interference (CRISPRi) Perturb-seq datasets that serve these three purposes (Fig. 1a). Essential-gene screens of K562, RPE1, HepG2 and Jurkat cells (1,338–1,534 targets per line) provided the development datasets, with a separate genome-wide K562 screen providing an independent experimental measurement[2, 3]. Screens of induced pluripotent stem cells (iPSCs) and primary CD4^+^ T cells at rest and following stimulation allowed us to investigate how predictability varies across cellular contexts[29, 30]. Independent genome-wide screens of HCT116 and HEK293T (16,500 HCT116 targets after the cell-count and knockdown filters (16,317 after further filters) and 15,799 HEK293T targets after all filters) enabled external tests of experimental selection[31].

**Fig. 1.**
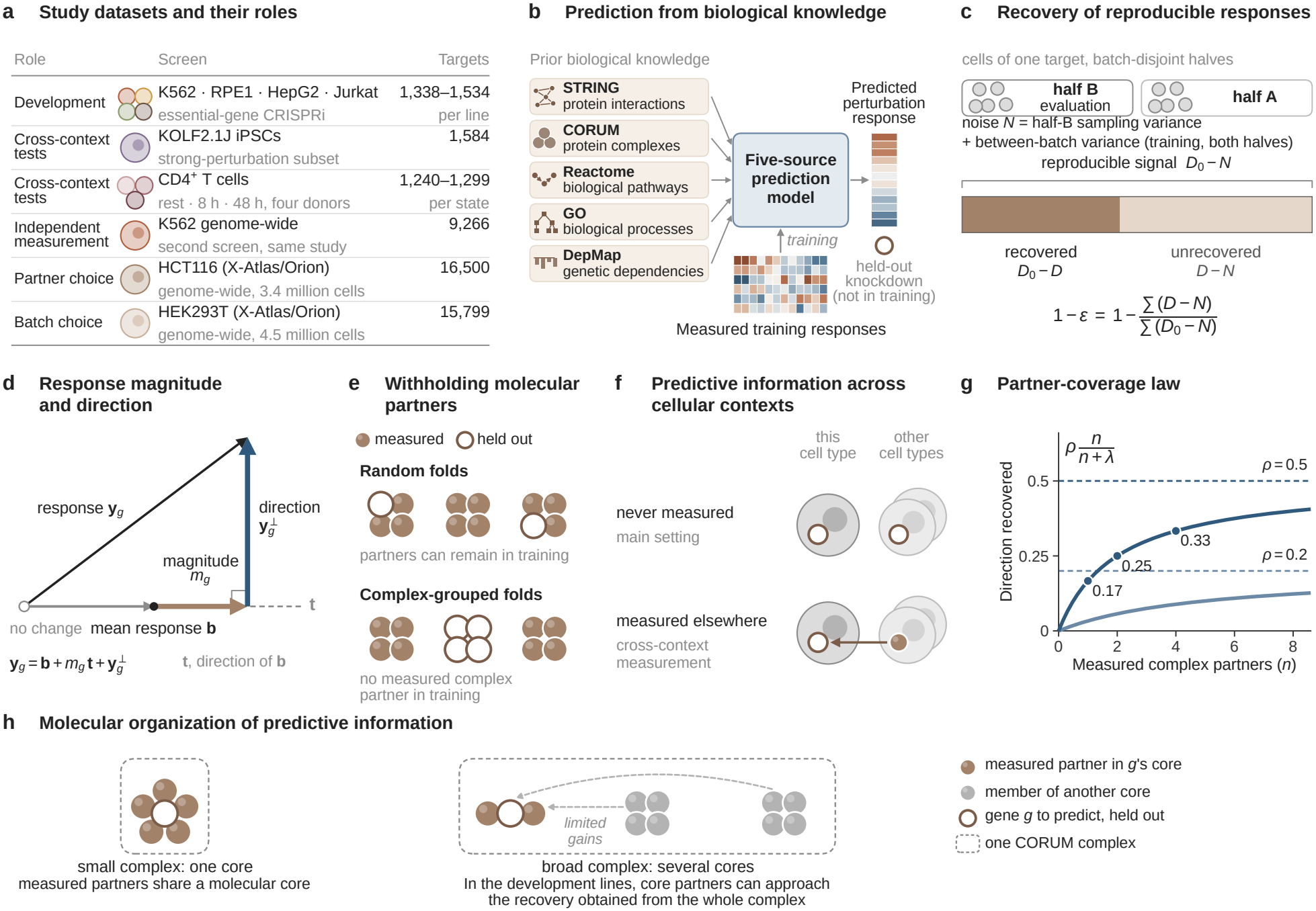
Study design linking molecular organization, perturbation predictability and experimental selection. **a**, Study datasets and their roles. CRISPR interference (CRISPRi) Perturb-seq screens used for development, evaluation and experimental selection. Development: essential-gene screens of K562, RPE1, HepG2 and Jurkat (1,338–1,534 targets per line). Cross-context tests: the strong-perturbation subset of the KOLF2.1J iPSC screen (1,584 targets) and primary CD4^+^ T cells from four donors at rest and 8 or 48 h after stimulation (1,240–1,299 targets per state). Independent measurement: genome-wide K562 (9,266 of 9,865 targets analysed). External partner and batch selection: genome-wide X-Atlas/Orion HCT116 (16,500 targets after initial filtering; 16,317 after additional filters; 3.4 million cells) and HEK293T (15,799 targets; 4.5 million cells), respectively. Count-based screens use a common normalization and response-quantification procedure; T-cell analyses use released donor-level estimates. **b**, Prediction from biological knowledge. Within each cellular context, multi-output ridge regression with source-specific penalties (the five-source model) maps five knowledge sources (STRING protein interactions, CORUM complexes, Reactome pathways, Gene Ontology biological processes and DepMap genetic dependencies; 64 features per source) to transcriptional responses across 2,000 readouts (7,932 in T cells). Models are trained on measured responses of other knockdowns; the evaluated target is withheld from the training fold. **c**, Recovery of reproducible responses. Target responses are estimated from two halves drawn from disjoint experimental batches (disjoint donor groups for T cells). Predictions are scored against half B; measurement noise *N* includes half-B sampling variance and between-batch variation estimated using training responses from both halves. With *D* and *D*_0_ denoting squared errors of the prediction and mean training response **b**, respectively, the estimated reproducible signal *D*_0_ – *N* comprises recovered signal *D*_0_ − *D* and unrecovered signal *D* − *N*. The recovered fraction 1−*ε* = 1 − ∑ (*D* −*N*)/ ∑ (*D*_0_ −*N*) pools these quantities over targets and valid splits. Zero denotes the mean-response baseline, one denotes recovery of all estimated reproducible signal, and negative values indicate greater error than the baseline. **d**, Response magnitude and direction. Each response is decomposed as 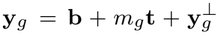, where **t** is the unit vector along the mean training response **b**. The signed projection *m*_*g*_ quantifies variation along this axis (*magnitude*), and the orthogonal expression vector 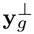 describes the remaining response (*direction*). The corresponding recovered fractions are 1 − *ε*_*M*_ and 1 − *ε*_⊥_. **e**, Withholding molecular partners. In random gene folds, measured complex partners of a held-out target (open ring) can remain in training (filled circles). Complex-grouped folds hold out CORUM complex members together; the matched comparison includes targets whose measured complex partners are all excluded from training. The same gene knowledge is available in both settings. **f**, Predictive information across cellular contexts. In the primary prediction setting, the target’s measured response is withheld in the evaluation context and is not supplied from other contexts. In the cross-context setting, a measurement of the same target in another cellular context supplies additional response information (arrow). **g**, Partner-coverage law. Under the shared-response model, expected direction recovery from *n* measured complex partners is *R*(*n*) = *ρ n/*(*n* + *λ*), approaching the coherence *ρ* (dashed lines) and reaching half of *ρ* at *n* = *λ*. Dark blue, illustrative coherent complex (*ρ* = 0.5, *λ* = 2; recovery 0.17, 0.25 and 0.33 at *n* = 1, 2 and 4); light blue, weakly coherent complex (*ρ* = 0.2, *λ* = 5). With no measured partner, expected recovery by the partner predictor is zero. **h**, Molecular organization of predictive information. Schematic illustrating a small, single-core complex and a broad complex comprising several molecular cores. A target *g* (open ring) can share different amounts of its response with members of its own core and with other members of the broader assembly. Coloured filled symbols, measured partners in the target’s core; grey filled symbols, partners in other cores; the illustrated near-equivalence of core and whole-complex recovery applies to the development lines; dashed boxes, CORUM complexes; cores, hu.MAP 3.0 level-1 assemblies.

To identify the sources of predictive information, we sought to evaluate different types of biological knowledge within a common modelling and evaluation framework. We integrated five sources of gene knowledge—protein interactions (STRING), complex membership (CORUM), pathways (Reactome), biological processes (Gene Ontology) and genetic dependency profiles (DepMap)—into a multi-output ridge regression, termed the five-source model (Fig. 1b; Methods)[23, 32–37]. Because measured responses are themselves subject to experimental variability, we quantified performance as the fraction of reproducible response recovered, 1 − *ε*, with experimental variability estimated from disjoint batches or donor groups (Fig. 1c; equation (7)). This common scale allows the predictive information supplied by different knowledge sources and additional measurements to be compared directly.

A single prediction score can, however, be dominated by the response that many knockdowns share. We therefore decomposed each response relative to the training mean into two orthogonal components: *magnitude*, the signed coordinate along the mean-response axis, and *direction*, the remaining expression pattern that captures differences among knockdown responses (Fig. 1d; equation (6)). For each component, we asked how much predictive information is provided by existing biological knowledge and how much depends on having measured the responses of molecular partners. To distinguish these contributions, we compared random gene folds with complex-grouped folds, evaluating the same targets when all measured complex partners were withheld while retaining access to the same gene knowledge (Fig. 1e). To examine an alternative source of predictive information, we also considered the setting in which the target itself had been measured in another cellular context (Fig. 1f).

These comparisons motivated a further question: how does predictive information accumulate as more molecular partners are measured, and how much recovery can ultimately be achieved through these relationships? We addressed this question by developing a quantitative relationship between molecular coherence, partner coverage and expected response recovery (Fig. 1g). We tested its forecasts by hiding and revealing partner measurements, used the expected gains to prioritize additional perturbations, and examined complementary measurements for recovering response information beyond annotated complex coverage.

### Genetic dependencies and measured complex partners shape perturbation predictability

We first asked whether the common response and the changes that distinguish perturbations draw on different sources of gene knowledge. Under five-fold cross-validation over targets, the five-source model recovered 40%, 44%, 47% and 35% of the reproducible response variation left unexplained by the mean training response in K562, RPE1, HepG2 and Jurkat, respectively (Fig. 2a). Separated into components, it recovered 45–62% of reproducible magnitude and 28–39% of direction under random gene folds (Fig. 2b). Shapley attribution apportioned these gains among overlapping sources: DepMap accounted for 43–52% of recovered magnitude but only 10–14% of recovered direction, whereas the four relational sources accounted for 86–90% of recovered direction (equation (12)). The same distinction emerged when these sources were evaluated separately: DepMap alone recovered 45–59% of magnitude, while the relational sources recovered 27–38% of direction, both approaching the corresponding performance of the full model (Fig. 2b). Magnitude also tracked the fraction of DepMap cell lines dependent on the target (Spearman *r*_*s*_ = 0.51–0.64; Fig. 2b), linking the common response to genetic essentiality. Genetic dependencies thus inform variation along the common transcriptional response, whereas molecular relationships provide much of the predictive information about expression patterns that distinguish perturbations.

**Fig. 2.**
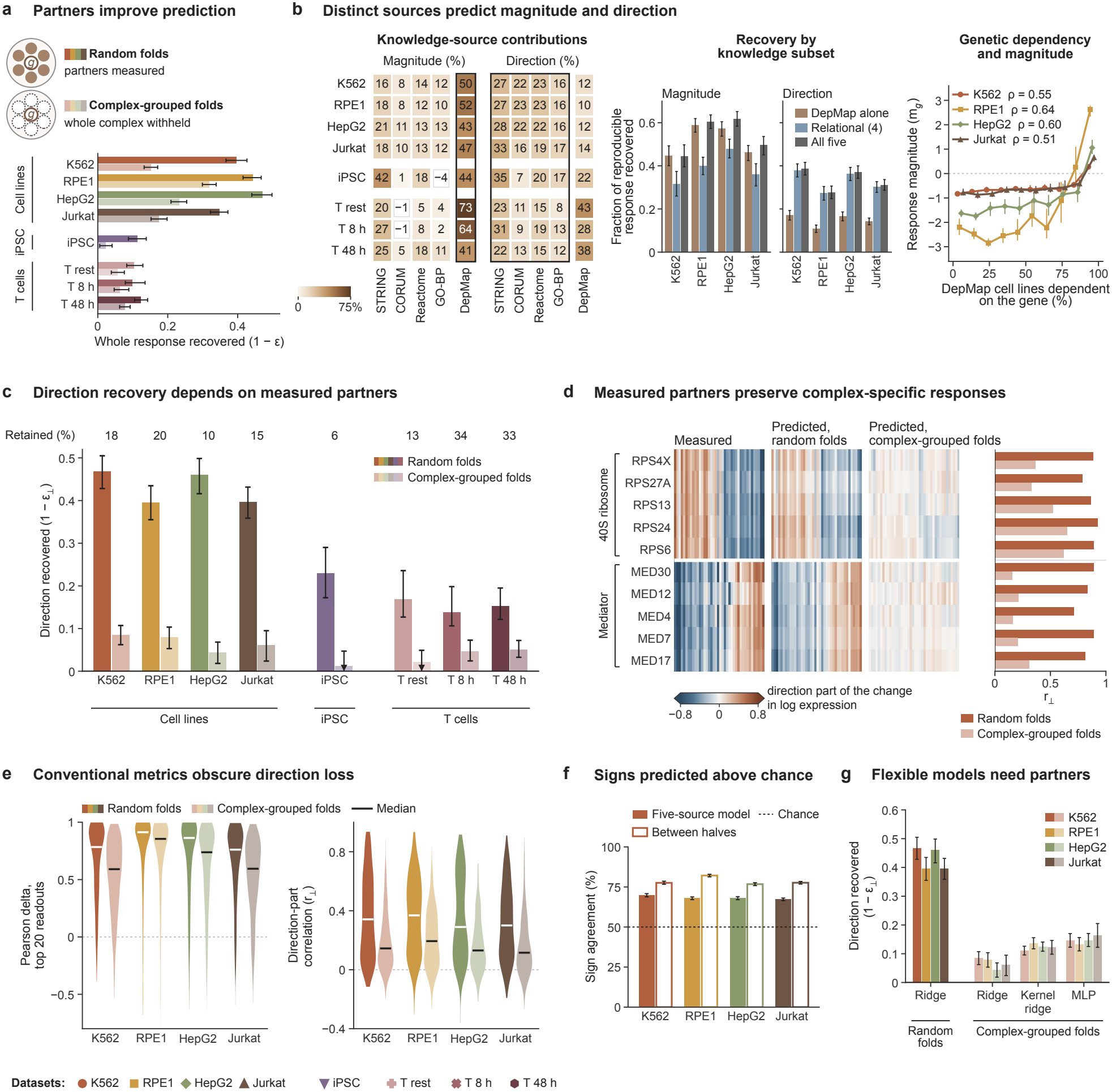
Genetic dependencies predict response magnitude, whereas direction depends on measured complex partners. **a**, Fraction of reproducible whole-response variation recovered (1 − *ε*) by the five-source model under random gene folds (dark; measured partners can remain in training) and complex-grouped folds (light; complex members held out together) in the four development lines, iPSCs and primary CD4^+^ T cells at rest and 8 or 48 h after stimulation. Error bars, 95% CIs from 1,000 bootstrap resamples of the held-out genes. **b**, Distinct contributions of knowledge sources to magnitude and direction. Left, normalized Shapley contributions of STRING, CORUM, Reactome, GO biological processes (GO-BP) and DepMap to recovered magnitude and to recovered direction under random gene folds in the eight datasets, expressed as percentages of the recovery achieved by the five-source model for each component (colour scale, 0–75%). Shapley values average the improvement from adding each source over all orders in which the five sources can be combined; negative values indicate that adding the source reduces recovery on average. Middle, fractions of reproducible magnitude (left) and direction (right) recovered by models using DepMap alone, the four relational sources (STRING, CORUM, Reactome and GO-BP) or all five sources, evaluated on the same held-out knockdowns under random gene folds in the development lines. DepMap alone recovers 45–59% of magnitude and the four relational sources recover 27–38% of direction in the development lines, compared with 45–62% and 28–39% for the five-source model. Error bars for recovered fractions, 95% CIs from 1,000 bootstrap resamples of held-out genes. Right, measured response magnitude *m*_*g*_ against the percentage of DepMap cell lines dependent on the targeted gene (gene effect below −0.5); points, medians of response magnitude within 10-percentage-point bins of genetic dependency; error bars, 95% CIs from 1,000 bootstrap resamples of the genes within each bin. *r*_*s*_ (labelled *ρ* in the panel), Spearman correlation across individual targets within each development line (0.51–0.64). **c**, Direction recovered (1 − *ε*_⊥_) under random gene folds (dark) and complex-grouped folds (light), on the same CORUM-annotated genes in both fold types, namely those whose measured complex partners are all withheld under complex-grouped folds (588–672 genes per development line, 392 in iPSCs and 380–437 per T-cell state). Numbers above, percentage of random-fold recovery retained after withholding partners (10–20% in the development lines; 6– 34% in iPSCs and T cells). In the development lines, direction recovery decreases from 0.40–0.47 to 0.04–0.09. Intervals that extend below the axis end in an arrowhead. Error bars, 95% CIs from 1,000 bootstrap resamples of the held-out genes. **d**, Measured and predicted direction of the responses to knockdown of five 40S ribosomal-protein genes and five Mediator subunits in K562 cells, shown across the 40 readouts with the greatest measured-direction variance across 25 selected knockdowns from five complexes, ordered by the mean measured 40S-minus-Mediator direction. Heatmaps, direction from all cells of each knockdown, the prediction under random gene folds and the prediction under complex-grouped folds (colour scale, change in log expression, −0.8 to 0.8). Right, Pearson correlation *r*_⊥_ between predicted and measured direction for each knockdown under random (dark) and complex-grouped (light) folds. **e**, Conventional and direction-based metrics for the genes in **c**. Left, Pearson delta, the correlation between predicted and measured expression changes relative to control cells over the 20 readouts with the largest absolute measured changes. Right, Pearson correlation *r*_⊥_ between predicted and measured direction, after removing the component along the mean-response axis. Violins, distributions across held-out knockdowns under random (dark) and complex-grouped (light) folds; horizontal lines, medians. **f**, Signs of individual expression changes. For each held-out knockdown under random gene folds, the 50 readouts with the largest absolute direction changes in half A were selected, and the percentage of readouts with the same sign was calculated between the five-source prediction and half B (filled bars; 67–70%) and between the two measured halves (open bars; 77–82%), the latter providing a reference for experimental reproducibility. Dashed line, 50% (chance). Error bars, 95% CIs from 1,000 bootstrap resamples of the held-out genes. **g**, Model flexibility and partner availability. Direction recovery by ridge regression, kernel ridge regression and multi-layer perceptrons (MLPs; mean of five training seeds) under complex-grouped folds, compared with ridge regression under random folds. All models use the same five knowledge sources and matched targets in **c**. Under complex holdout, nonlinear models recover 0.11–0.16 of direction, compared with 0.04–0.09 for ridge regression and 0.40–0.47 for ridge regression under random folds. Error bars, 95% CIs from 1,000 bootstrap resamples of the held-out genes.

Given the distinction between an annotated relationship and its measured consequences, how much of the predictive value of molecular relationships depends on having measured the responses of related genes? To address this question, we held out members of the same complex together (complex-grouped folds), removing measured partners while leaving gene knowledge unchanged. This reduced full-response recovery in all eight datasets (Fig. 2a). For matched targets whose measured CORUM partners were all withheld (588–672 per development line), direction recovery fell from 0.40–0.47 to 0.04–0.09, an 80–90% loss; iPSCs and primary T cells likewise retained only 6–34% of their original direction recovery (Fig. 2c). Magnitude recovery was more robust: the five-source model retained 38–85% of its magnitude recovery and DepMap alone retained 81–100% in the development lines (Supplementary Table 1). In K562, the characteristic direction patterns of the 40S ribosome and Mediator were recovered when partners had been measured and substantially weakened when partner responses were withheld (Fig. 2d). Molecular annotations thus identify relationships through which predictive information can be shared, while the measured responses of complex partners supply much of that information.

A loss of this size is only weakly visible in conventional prediction metrics. After partner holdout, median Pearson delta over the 20 largest measured expression changes remained 0.59–0.85, compared with 0.76– 0.91 under random folds, whereas median direction correlation fell from 0.29–0.37 to 0.12–0.19 (Fig. 2e). The substantial contribution of the common response to conventional prediction scores was evident from the mean-response baseline, which alone achieved 72–88% of the five-source model’s mean Pearson delta under random folds in the development lines (Supplementary Fig. 1a). Recovering direction enabled prediction of expression changes that distinguish individual perturbations: predictions agreed with the sign of 67–70% of the 50 readouts with the largest absolute direction changes selected from an independent half, against 77–82% agreement between measured halves (Fig. 2f). Separating magnitude from direction therefore reveals both the dependence on measured partners and the recovery of distinct transcriptional responses that conventional metrics can obscure.

This dependence returns us to the question posed in the Introduction: is the missing information absent, or merely unused by a linear model? Kernel ridge regression and multilayer perceptrons recovered 0.11–0.16 of direction when partners were withheld, compared with 0.04–0.09 for ridge regression and 0.40–0.47 for ridge regression with partners available (Fig. 2g). Under random folds, nonlinear models improved full-response recovery by at most 0.033, or 0.056 for an ensemble of five MLPs (Supplementary Results, Section 2.1). In the evaluated settings, greater model flexibility recovered only a fraction of the predictive information lost through partner holdout, identifying experimental coverage as a major determinant of direction recovery. These findings motivate the next question: how does predictive information accumulate as more partners are measured, how much recovery can these relationships ultimately support, and can the benefit of an additional measurement be forecast?

### Complex coherence and partner coverage determine the value of additional measurements

The strong dependence of direction recovery on measured partners suggests that the predictive value of a new measurement depends on two quantities: how much of their responses molecular partners share and how many partners have already been measured. Members of a molecular complex may share a transcriptional response while exhibiting distinct changes associated with their individual functions, so averaging measured partners estimates the shared response while reducing member-specific variation and experimental noise (Fig. 3a). We modelled direction as the sum of a shared component and a member-specific component, observed with measurement error, with expected squared norms *T, S* and *V*, respectively. When member-specific deviations and errors are uncorrelated across partners, averaging *n* measured partners reduces their combined contribution to (*S* + *V*)*/n*. Minimizing the expected squared prediction error gives a predictor that shrinks the partner mean by *n/*(*n* + *λ*) and an expected fraction of reproducible direction recovered of

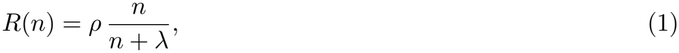

where *ρ* = *T/*(*T* + *S*) is the *coherence*, the fraction of reproducible direction shared within the complex under the model, and *λ* = (*S* + *V*)*/T* is the *half-saturation count*, the number of measured partners at which expected recovery reaches half of *ρ* (Methods; Supplementary Methods, Section 1.5). The mathematical form of the law draws on established principles of prediction reliability[38–41]. Its significance for perturbation prediction is that it separates the amount of information shared among molecular partners from the extent to which that information has been recovered through measurement.

**Fig. 3.**
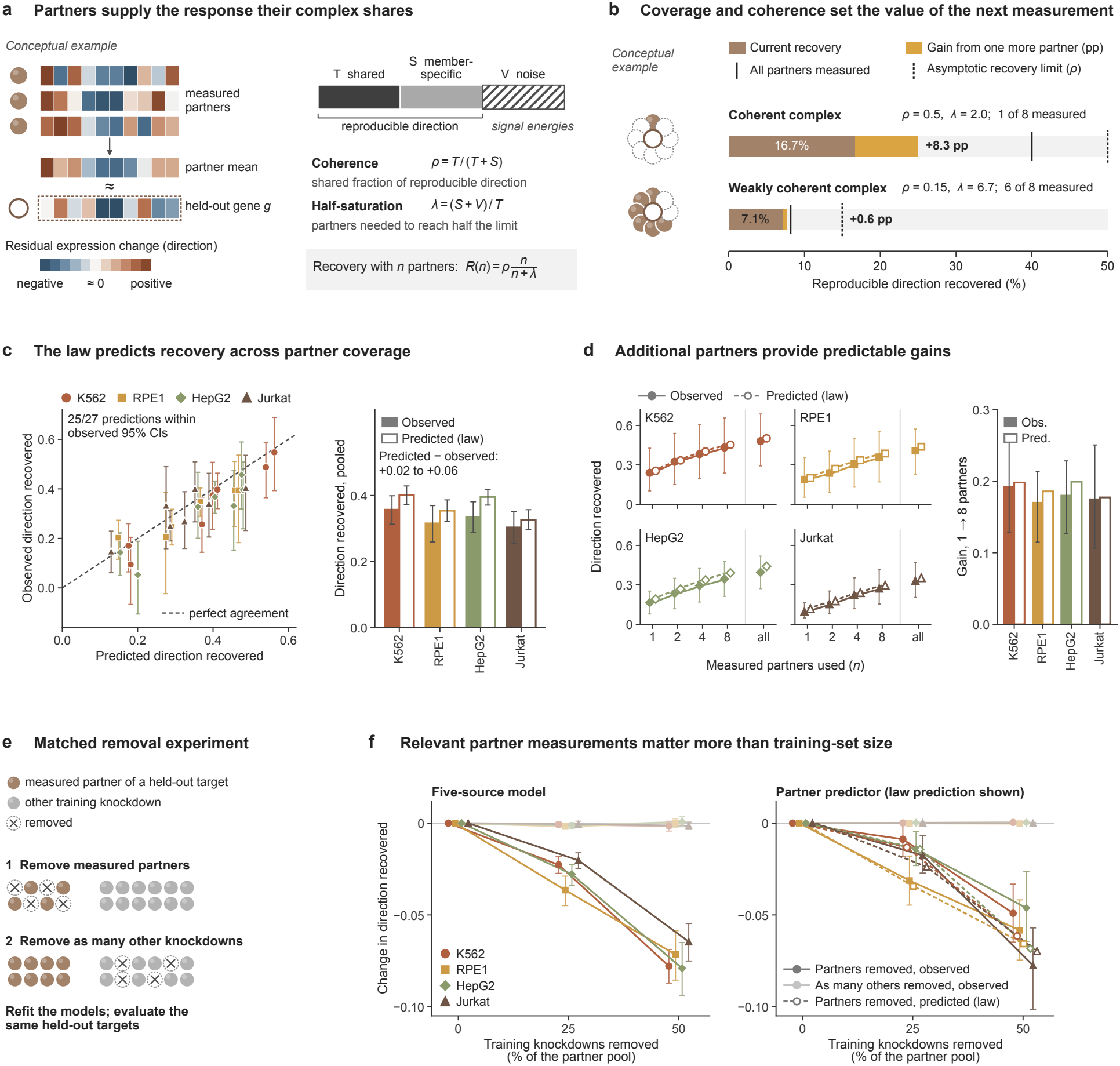
Complex coherence and partner coverage determine the value of additional measurements. **a**, Shared-response model underlying the partner-coverage law (conceptual example). Each member’s direction comprises a shared component of expected squared norm *T*, a member-specific component of expected squared norm *S* and measurement error of expected squared norm *V*; *T* + *S* is its expected reproducible direction energy. Under the model’s uncorrelated-deviation and error assumptions, averaging *n* measured partners (heatmap rows; colour, residual expression change) reduces the member-specific and error contributions to (*S* + *V*)*/n*. Shrinking the partner mean by *n/*(*n* + *λ*) gives the prediction for held-out target *g* (open ring). Coherence *ρ* = *T/*(*T* + *S*) is the shared fraction and the asymptotic recovery of this predictor under the model; the half-saturation count *λ* = (*S* + *V*)*/T* specifies the coverage at which expected recovery reaches half of *ρ*. Expected recovery is *R*(*n*) = *ρ n/*(*n* + *λ*). **b**, Coverage and coherence set the value of the next measurement. Two hypothetical targets, each with eight potential partners. Top, a coherent complex (*ρ* = 0.5, *λ* = 2.0) with one partner measured: current recovery 16.7%, and a second partner is expected to add 8.3 percentage points (pp; ochre). Bottom, a weakly coherent complex (*ρ* = 0.15, *λ* = 6.7) with six partners measured: current recovery 7.1%, and a seventh partner is expected to add 0.6 pp. Solid vertical line, recovery with all eight partners measured; dotted line, the asymptotic limit *ρ*. **c**, Calibration in the development lines. Held-out targets under random folds were grouped by the number of distinct measured partners across their CORUM complexes (1, 2, 3–4, 5–8, 9–16, 17–32 and ≥ 33; 9–16 and 17–32 merged in RPE1), yielding 27 groups of 36–193 targets (705, 749, 656 and 712 targets in K562, RPE1, HepG2 and Jurkat). Left, observed direction recovery (1 − *ε*_⊥_) by the partner predictor versus the law’s forecast (dataset symbols); dashed line, identity. The unified complex rule uses the eligible complex with the most measured members, complex-specific coherence, cross-line priors for sparse estimates and an energy cap; screen-wide parameters and union partners are used when no complex contains a measured pair. Forecasts lie within the observed 95% CIs in 25 of 27 groups, or 26 of 27 using local estimates alone. Right, observed (filled) and forecast (open) recovery pooled over all targets with a measured partner; forecast excess, 0.02–0.06. Parameters are fitted on training responses; retrospective group forecasts use measured reproducible direction energies as weights. Error bars, 95% CIs from 1,000 bootstrap resamples of the genes. **d**, Within-complex test. Each held-out gene in a complex with at least nine measured members (236–271 genes in 15– 20 complexes per line) was predicted from *n* = 1, 2, 4 or 8 of its measured partners (mean of 20 random subsets) or from all of them (“all”). Left, observed (filled symbols, solid lines) and forecast (open symbols, dashed lines) direction recovered for each line. Right, gain from one to eight partners, observed (filled bars; 0.17–0.19) and forecast (open bars; 0.18–0.20). All counts use matched targets and a common scoring reference; 15 of 16 forecast increases across the evaluated counts fall within the observed intervals. Error bars, 95% CIs from 1,000 bootstrap resamples of the complexes. **e**, Matched-removal design. From each training fold, 25% or 50% of the training knockdowns that are measured partners of held-out targets were removed (1), or the same number of other training knockdowns (2); the models were refitted and evaluated on the same held-out targets. **f**, Change in direction recovered for held-out targets with at least one measured partner (656–749 per line; random folds, mean of three random draws) when partners (dark lines) or as many other knockdowns (light lines) were removed, plotted against the percentage of the partner pool removed. Left, five-source model: removing half of the partners reduces recovery by 0.065–0.079, and removing as many other knockdowns by at most 0.002. Right, partner predictor (observed reductions of 0.046–0.078; predicted reductions of 0.061–0.070), with the law’s forecast for partner removal (open symbols, dashed lines). Error bars, 95% CIs from 1,000 bootstrap resamples of the genes, paired between removal conditions.

For experimental design, the key quantity is the expected gain from one additional partner, *ρλ/*[(*n* + *λ*)(*n* + 1 + *λ*)], which diminishes as coverage increases. Screen-wide coherence was 0.45–0.52 and *λ* was 1.8– 2.7 in the four development lines (Supplementary Results, Section 2.2): two partners recover approximately half, and four approximately two-thirds, of the information available through partner prediction. The law thereby distinguishes two fundamentally different limitations of partner-based prediction (Fig. 3b). For a coherent complex (*ρ* = 0.5, *λ* = 2) with one measured partner, expected recovery is 16.7%, and a second is expected to add 8.3 percentage points. For a weakly coherent complex (*ρ* = 0.15, *λ* = 6.7) with six measured partners, expected recovery is 7.1%, a seventh adds only 0.6 percentage points, and even completing coverage of its eight partners would yield approximately 8% recovery. The two cases therefore present different experimental opportunities: substantial gains remain accessible through partner measurements in the first, whereas substantial further improvement in the second requires complementary sources of information.

To apply the law to individual complexes, we estimated coherence from their measured members, stabilizing sparse estimates with information from other development lines while excluding held-out target genes. Pooling the forecasts for held-out targets with measured partners by reproducible direction energy (the noise-adjusted direction energy beyond the mean response) (equation (22)), predicted recovery fell within the observed 95% intervals in 25 of 27 partner-count groups across the development lines, and in 26 of 27 groups with local coherence estimates alone. Pooled forecasts exceeded observed recovery by 0.02–0.06 (Fig. 3c; Supplementary Results, Section 2.2). Because agreement across partner-count groups could also reflect differences between complexes, we isolated the effect of coverage by varying the number of measured partners used to predict the same 236–271 held-out targets per line. Increasing coverage from one to eight partners improved recovery by 0.17–0.19, compared with predicted gains of 0.18–0.20; 15 of 16 predicted improvements fell within the observed intervals for counts of two, four, eight and all partners relative to one (Fig. 3d; Supplementary Results, Section 2.2). These experiments demonstrate that coherence estimated from existing measurements can forecast both the recovery achievable at a given coverage and the gains from increasing it.

If molecular partners carry shared response information, the predictive value of a training set should depend on which perturbations it contains as well as how many. Removing half of the training knockdowns that were partners of held-out targets reduced five-source direction recovery by 0.065–0.079, whereas removing the same number of other training knockdowns reduced it by at most 0.002. For the shrinkage-weighted partner-mean predictor, the observed loss of 0.046–0.078 was comparable to the forecast of 0.061–0.070 (Fig. 3e,f; Supplementary Table 2). Increasing partner coverage also improved sign prediction for individual expression changes by the partner predictor (Supplementary Fig. 1c–j; Supplementary Results, Section 2.2). These results establish that the predictive information supplied by a screen depends on the molecular relationships represented in its measurements, providing a quantitative basis for experimental selection.

The modest forecast excess provided an opportunity to examine heterogeneity in the responses shared by individual complex members. Across the development lines and iPSCs, held-out targets assigned to a complex shared 4–12% less directional energy with their partners, above the non-partner baseline, than estimated from measured member pairs when targets were weighted equally. Part of this difference arose from overlapping complex membership, and the forecast excess was concentrated among perturbations with weak responses. Molecular substructure provided additional explanatory information: after standardizing over response-strength quintiles, the forecast excess was 0.129 greater for targets predicted exclusively from outside-core partners than for those predicted exclusively from partners sharing a hu.MAP core with the target (95% CI, 0.035–0.229; pooled across the four development lines; Supplementary Table 3; Supplementary Results, Section 2.2). The line-specific evidence was clearest in RPE1, the only line whose interval excluded zero. These findings suggest that predictive information is distributed unevenly among members of a molecular complex. Can the internal molecular organization of a complex identify which of its members provide the most informative measurements?

### Molecular substructure and screen composition shape the value of partner measurements

Protein complexes frequently contain smaller groups of subunits with distinct molecular functions, and partners within the same molecular module may share more of their responses than members of the broader complex. We therefore asked whether knowledge of this internal organization could identify informative partners at a fixed measurement count (Fig. 1h). We defined molecular cores using high-confidence level-1 hu.MAP 3.0 assemblies[24] and compared predictions based on measured core partners with equally sized random partner subsets and all measured complex partners (Fig. 4a,b). Across targets with both measured core and non-core partners in the same CORUM complex, core selection improved direction recovery over random selection by 0.079–0.130 in the development lines and 0.046–0.097 in iPSCs and T cells, with confidence intervals excluding zero in all eight datasets (Fig. 4c). The advantage persisted after excluding the spliceosome and mitochondrial ribosome and in complexes with fewer than ten screened members (Fig. 4c; Supplementary Fig. 2c,d).

**Fig. 4.**
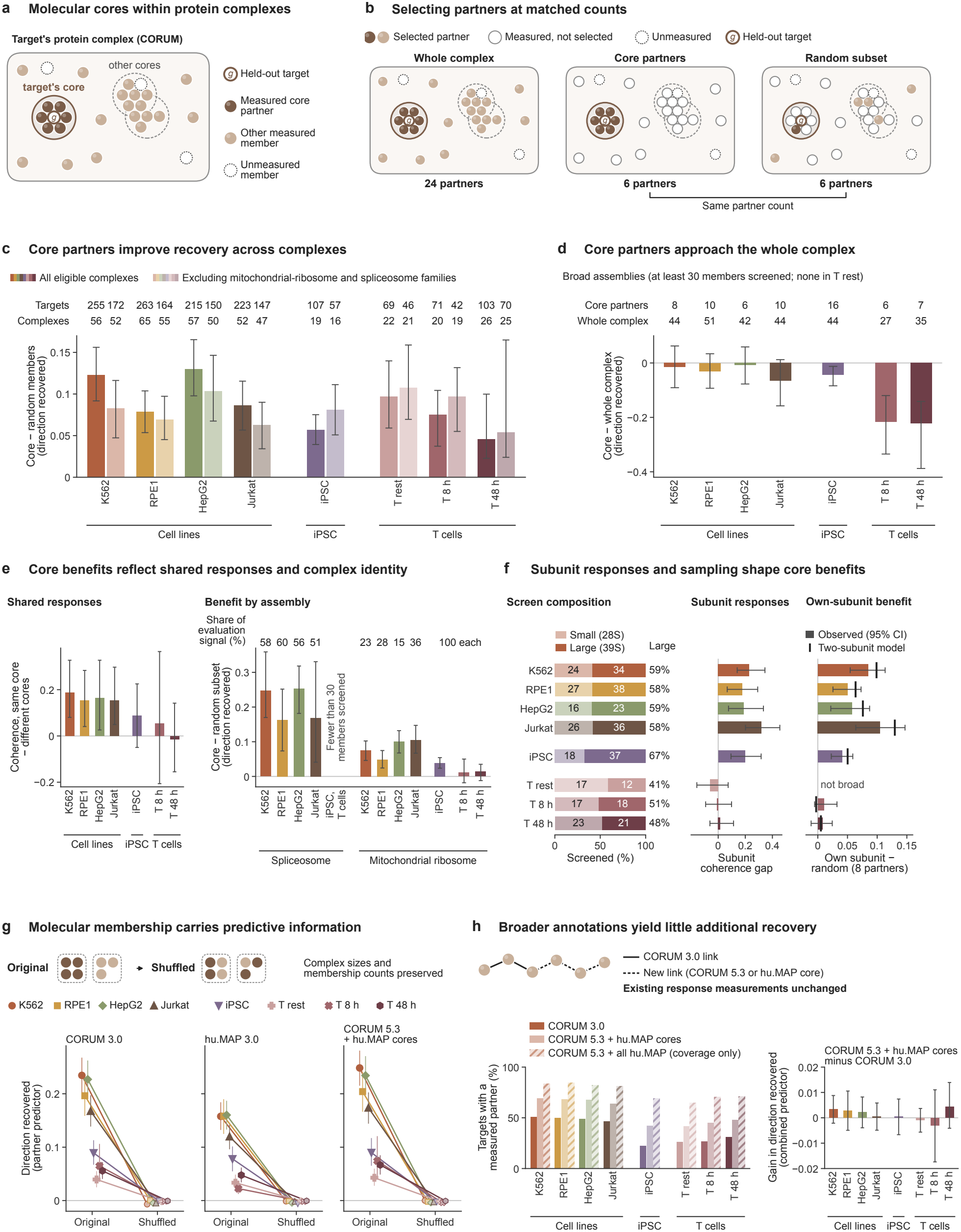
Molecular substructure and screen composition shape the value of partner measurements. **a**, Molecular cores within protein complexes. Within a target’s CORUM complex, its core partners are the measured members that share a hu.MAP 3.0 high-confidence level-1 assembly (core) with the target *g* (dark filled circles); other measured members (light filled circles) may belong to other cores; dashed circles, unmeasured members. **b**, Partner selection at matched counts. For each held-out target, the partner predictor uses all measured members of its complex (24 in the example), measured core partners (6) or an equally sized random subset of measured members (6; five draws for broad complexes and 20 for all eligible complexes). All comparisons use the same shrinkage rule; core versus random subsets isolates partner identity at matched counts. **c**, Core partners improve recovery across complexes. Difference in direction recovered (1 − *ε*_⊥_) between core partners and random members of matched size, for held-out targets with at least one measured core partner and one measured non-core partner, each assigned to its CORUM complex with the most training members among complexes with at least two. Dark bars, all eligible complexes (core minus random 0.079–0.130 in the development lines, 215–263 targets in 52–65 complexes per line; 0.046–0.097 in iPSCs and T cells); light bars, excluding the mitochondrial-ribosome and spliceosome families and their annotated sub-complexes (0.063–0.104 in the development lines, 147–172 targets in 47–55 complexes per line). Numbers above, targets and complexes in each comparison. The 95% CIs exclude zero in all eight datasets for both sets. Error bars, 95% gene-bootstrap CIs (1,000 draws, paired for predictor differences). **d**, Core partners approach the whole complex. Difference in direction recovered (1 − *ε*_⊥_) between predictions using measured core partners and all measured members of the assigned broad CORUM complex (at least 30 screened members). Each target with a measured core partner is assigned to its largest eligible broad complex by screened membership. Numbers above the bars give the mean numbers of measured core and whole-complex partners, rounded to integers (6–10 and 42–51, respectively, in the development lines). Core-minus-whole-complex differences range from −0.066 to −0.007 in the development lines, −0.044 in iPSCs, and −0.216 and −0.223 in T 8 h and T 48 h, respectively. No complex in T rest met the size criterion. Error bars, 95% gene-bootstrap CIs (1,000 draws, paired for predictor differences). **e**, Core benefits reflect shared responses and complex identity. Left, coherence of member pairs that share a hu.MAP core minus that of pairs in different cores, within the broad complexes in **d** (0.15–0.19 in the development lines; 0.09 in iPSCs; 0.05 and −0.01 in T 8 h and T 48 h). Right, core minus random subset within the spliceosome (0.16–0.25) and the 55S mitochondrial ribosome (0.05–0.10) in the development lines, and within the mitochondrial ribosome in iPSCs and stimulated T cells. Numbers above, each assembly’s share of the reproducible direction energy used to weight the broad-complex evaluation (spliceosome 51–60% in the development lines). The spliceosome had fewer than 30 screened members in iPSCs and stimulated T cells, where the mitochondrial ribosome accounts for all evaluated targets (100%). Error bars, 95% gene-bootstrap CIs (1,000 draws, paired for predictor differences). **f**, Subunit responses and sampling in the mitochondrial ribosome, whose hu.MAP cores largely correspond to the small (28S) and large (39S) subunits. Left, screened members of each subunit (numbers in bars) and the percentage in the large subunit (67% in iPSCs, 58–59% in the development lines). Middle, subunit coherence gap: coherence of same-subunit minus different-subunit member pairs (0.18–0.32 in the development lines and iPSCs; near zero in T cells). Right, own-subunit benefit: direction recovered from eight own-subunit partners minus eight random members of the complex, observed (bars, 95% CI) and predicted by a two-subunit extension of the law that uses each subunit’s coherence and representation in the screen (black ticks). The mitochondrial ribosome does not meet the broad-complex size criterion in T rest. Error bars, 95% gene-bootstrap CIs (1,000 draws, paired for predictor differences). **g**, Molecular membership and partner recovery. Direction recovered by the partner predictor over all held-out genes using original or shuffled complex memberships, for CORUM 3.0, all hu.MAP 3.0 complexes, and CORUM 5.3 with hu.MAP cores. Original and shuffled memberships were evaluated using identical predictor settings. Shuffling preserves complex sizes and memberships per gene and reduces recovery to approximately zero in all datasets and resources. Paired confidence intervals for the difference between original and shuffled memberships exclude zero in all 24 dataset–resource comparisons. Error bars, 95% gene-bootstrap CIs (1,000 draws, paired for predictor differences). **h**, Expanded annotation coverage and complementary recovery. Left, percentage of targets with at least one measured partner under CORUM 3.0 (dark; 46–51% in development lines, 22% in iPSCs), CORUM 5.3 with hu.MAP cores (light; 64–69% and 42%) and CORUM 5.3 with all hu.MAP complexes (hatched; coverage only). Right, change in direction recovery over all held-out genes when the fixed five-source prediction is combined with partner predictions from CORUM 5.3 and hu.MAP cores instead of CORUM 3.0, with measured responses held fixed. Combination weights were estimated using nested cross-fitted five-source predictions of training genes. Gains are less than 0.004 in the development lines, with 95% CIs including zero across all eight datasets. Error bars, 95% gene-bootstrap CIs (1,000 draws, paired for predictor differences).

Resolving molecular cores should be particularly informative in broad complexes where highly coherent modules are embedded within heterogeneous complexes. Indeed, in CORUM complexes containing at least 30 screened members, a mean of 6–10 core partners per target across lines approached the recovery from 42–51 whole-complex partners in the four development lines (Fig. 4d), and at matched counts core partners improved direction recovery over random subsets by 0.11–0.21 (Supplementary Fig. 2a; Supplementary Table 4). The spliceosome illustrates why: despite low broad-complex coherence (0.13–0.26), modules including the CORUM LSm1–7 group (evaluated members shared with the spliceosomal LSm2–8 ring), CDC5L/PRPF19 and SF3b exhibited coherence of approximately 0.8–1.0 (Supplementary Results, Section 2.3). Why, then, was the core advantage smaller in iPSCs and stimulated T cells? Same-core pairs exhibited greater coherence than different-core pairs by 0.15–0.19 in the development lines, but this difference was smaller in iPSCs and stimulated T cells (Fig. 4e). Moreover, the broad-complex comparisons in the development lines were dominated by the spliceosome and mitochondrial ribosome, while those in iPSCs and stimulated T cells comprised only the mitochondrial ribosome. Within the development lines, core selection improved recovery over matched random subsets by 0.16–0.25 in the spliceosome and 0.05–0.10 in the mitochondrial ribosome (Fig. 4e, right). Resolving molecular modules identifies informative partners within heterogeneous assemblies, while the representation of those assemblies shapes the benefit observed across a screen.

The mitochondrial ribosome, represented in the broad-complex comparisons across these contexts, allowed us to distinguish differences in response sharing from differences in experimental sampling within the same molecular assembly. Its hu.MAP cores largely correspond to its 28S and 39S subunits. Same-subunit coherence exceeded between-subunit coherence by 0.18–0.32 in the development lines and iPSCs, whereas the differences in T cells were small (Fig. 4f), indicating that shared responses in T cells extend across subunits. In iPSCs, by contrast, the large subunit accounted for 37 of 55 screened members and 36 of 44 evaluated targets, so random partners frequently belonged to the target’s own subunit. Both circumstances reduce the advantage of explicit core selection through distinct biological and sampling mechanisms. In iPSCs, the core, matched-random and whole-complex predictors recovered 0.740, 0.701 and 0.784 of direction, respectively (Supplementary Table 4). In T cells at 8 and 48 h, core-minus-random gains were 0.011 and 0.014 (Supplementary Table 4), whereas using the whole complex increased recovery over core partners by 0.216 and 0.223 (Fig. 4d). Knowledge of molecular substructure is thus particularly informative when molecular modules exhibit distinct responses and informative partners are not already preferentially represented in the screen.

To test whether these two mechanisms account for the differences quantitatively, we extended the coverage model to include within- and between-module response moments (Methods; Supplementary Methods, Section 1.7). The two-subunit model reproduced the small advantage of selecting same-subunit partners in iPSCs and its near absence in stimulated T cells at a fixed count of eight partners (Fig. 4f). At target-specific core sizes, the predicted iPSC advantage was 0.032 versus 0.039 observed. Substituting development-line subunit representation increased the forecast to 0.054, whereas changing the half-saturation count had little effect, identifying screen composition as an important determinant of the small iPSC advantage. Generalizing the moment model to hu.MAP-defined modules predicted aggregate recovery within approximately 0.03 in the development lines; estimating incremental core gains was more challenging in some T-cell states (Supplementary Results, Section 2.3). The predictive value of a measurement therefore depends jointly on how shared responses are distributed among molecular modules and how those modules are sampled.

Would richer annotations then improve prediction across a screen? Substructure was informative beyond hu.MAP: CORUM sub-complexes also improved recovery over matched random subsets in all eight datasets (Supplementary Fig. 2d). Shuffling complex memberships while preserving complex sizes and memberships per gene reduced partner recovery to approximately zero, with paired confidence intervals for the difference between original and shuffled memberships excluding zero in all 24 dataset–resource comparisons (Fig. 4g). Expanding annotations to CORUM 5.3 and hu.MAP cores increased the fraction of targets with a measured partner from 46–51% to 64–69% in the development lines and from 22% to 42% in iPSCs[42], yet combining the five-source model with the partner predictor based on expanded annotations increased direction recovery by less than 0.004 in the development lines, with confidence intervals including zero across all eight datasets (Fig. 4h; Supplementary Table 5). Many newly covered targets were already partly predictable using the five-source model. Molecular substructure therefore identifies particularly informative relationships, while the predictive benefit of expanding annotations depends on how much additional response information those relationships make accessible beyond existing knowledge and measurements.

### Structural and functional relationships shape shared and distinct complex responses

The partner-coverage law identifies coherence as the limiting recovery achievable as partner coverage increases. Yet coherence varied widely among complexes. What makes a complex coherent? We considered the fraction of member pairs sharing a hu.MAP core and the mean pairwise correlation of their 64-dimensional DepMap feature vectors, termed *co-dependency*, reflecting shared contributions to cellular fitness[21, 22] (Fig. 5a). Across 236 complexes in the four development lines, coherence increased with co-dependency and was higher within each co-dependency group for complexes with a core fraction of at least 0.5 (Fig. 5b). The two features can also diverge: in K562, the eIF2B *β*–*ε* pair had no annotated shared core but exhibited co-dependency of 0.98 and coherence of 1.00, whereas shelterin shared cores but exhibited negative co-dependency (−0.28) and coherence of 0.02. Structural and functional relationships thus provide complementary information about shared responses.

**Fig. 5.**
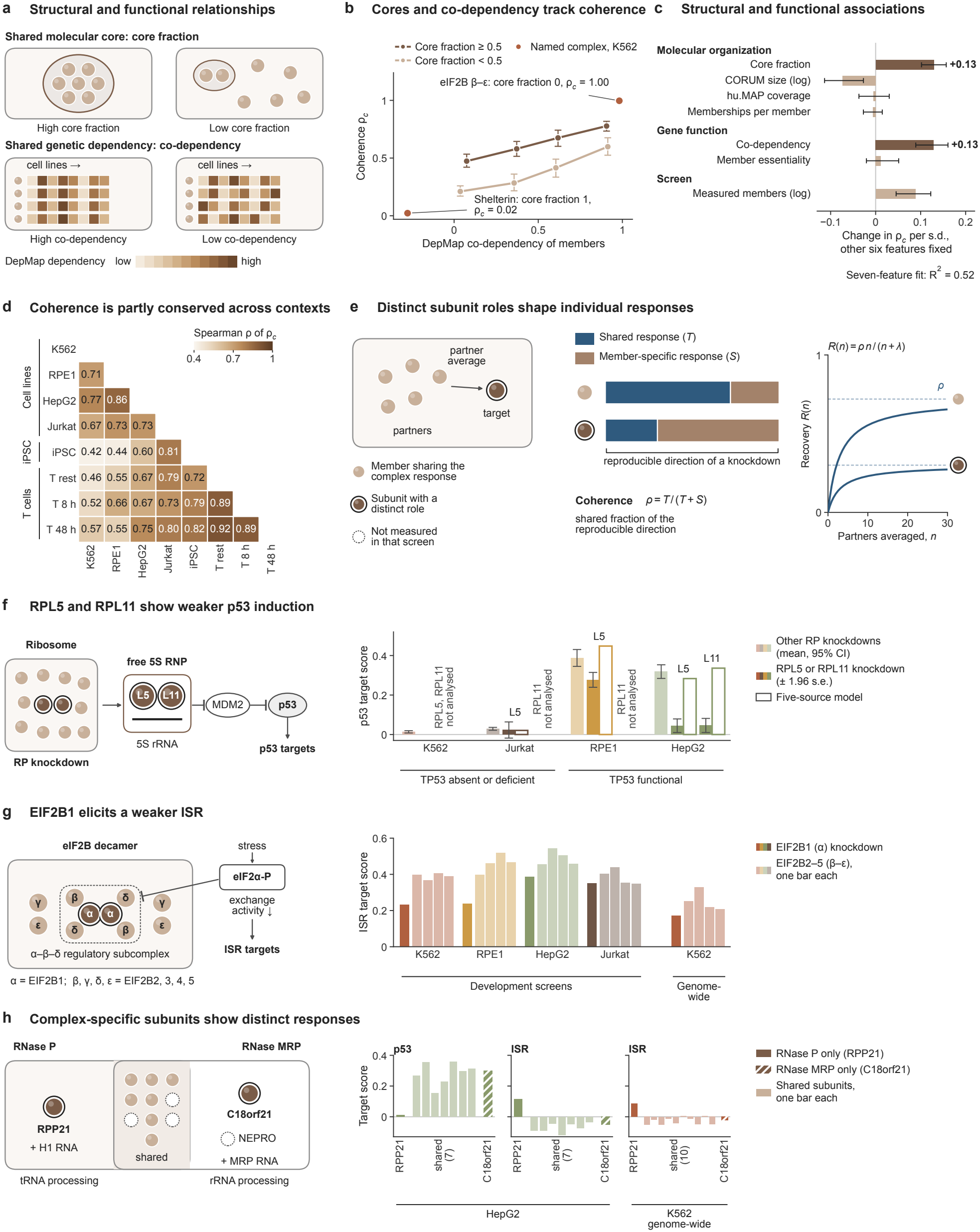
Structural and functional relationships shape shared and distinct complex responses. **a**, Two complex features. Coherence *ρ*_*c*_ estimates the fraction of reproducible direction shared among complex members under the shared-response model, separately for each complex and cell line. Core fraction, the fraction of member pairs that share a hu.MAP 3.0 core (structural relationship). Co-dependency, the mean pairwise correlation between the members’ 64-dimensional DepMap feature vectors (functional relationship). **b**, Cores and co-dependency track coherence. Mean *ρ*_*c*_ by bins of co-dependency for complexes with a core fraction of at least 0.5 (dark) and below 0.5 (light), over 667 complex–line pairs from 236 CORUM complexes in the development lines (30–66 complexes per bin). Two named K562 complexes illustrate the two features: the *β*–*ε* subunits of eIF2B share no hu.MAP core but have a co-dependency of 0.98 and *ρ*_*c*_ = 1.00; shelterin has a core fraction of 1 but negative co-dependency (−0.28) and *ρ*_*c*_ = 0.02. Error bars, 95% CIs from resampling complexes (2,000 draws). **c**, Associations of complex properties with coherence. Joint regression of *ρ*_*c*_ on seven features describing molecular organization (core fraction, CORUM size, hu.MAP coverage, memberships per member), function (co-dependency, member essentiality) and screening (measured members) across 667 complex–cell-line observations, with separate line intercepts (*R*^2^ = 0.52). Bars, change in *ρ*_*c*_ per standard-deviation increase in each feature, conditional on the other six (log-transformed CORUM size and measured-member count); dark, core fraction and co-dependency (approximately +0.13 each); whiskers, 95% CIs from 1,000 complex-bootstrap draws. **d**, Coherence is partly conserved across contexts. Spearman correlation of *ρ*_*c*_ between each pair of the eight datasets, over complexes with at least four measured members in both (28–132 complexes per pair; 115–132 for pairs of development lines and 60–64 for pairs of T-cell states). Correlations are 0.67–0.86 among development lines, 0.89–0.92 among T-cell states and 0.42–0.81 between iPSCs and development lines. **e**, Shared responses and distinct subunit functions (schematic). Partners with similar responses are informative for predicting the shared component (light circles). Subunits with specialized functions (outlined) can exhibit greater member-specific variation relative to the shared response, reducing the information available from partner averages. Under the shared-response model, lower coherence implies a lower asymptotic recovery *ρ*. Dashed circles, unscreened members. **f**, RPL5 and RPL11 show weaker p53 induction. Left, after ribosomal-protein (RP) knockdown, RPL5 and RPL11 with 5S rRNA form a free 5S ribonucleoprotein that inhibits MDM2 and activates p53. Right, p53-target score (mean change in log expression over the p53 targets among the model readouts) in lines with absent or deficient (K562, Jurkat) and functional (RPE1, HepG2) TP53. The same p53 readouts and target-specific masks are used for measured and predicted scores (8, 12, 10 and 9 readouts in K562, RPE1, HepG2 and Jurkat, respectively). Light bars, mean scores of other RP knockdowns (47, 47, 58 and 44 knockdowns, respectively), with 95% CIs from 1,000 bootstrap resamples of knockdowns. Dark filled bars, measured RPL5 or RPL11 scores (error bars, *±*1.96 sampling s.e.). Open bars, corresponding out-of-fold five-source predictions. Mean measured scores for other RP knockdowns were 0.389 in RPE1 and 0.318 in HepG2. HepG2 RPL5 and RPL11 elicited measured scores of 0.045 and 0.046, respectively, each below 95% of the other RP knockdowns. RPL11 was absent from the analysed targets in RPE1 and Jurkat, and neither RPL5 nor RPL11 was among the analysed K562 targets. **g**, EIF2B1 elicits a weaker integrated stress response (ISR). Left, eIF2B decamer, highlighting the regulatory *α* subunit (EIF2B1). During stress, phosphorylated eIF2*α* inhibits eIF2B-mediated nucleotide exchange through interactions with the *α*–*β*–*δ* regulatory subcomplex. Right, ISR-target score after knockdown of EIF2B1 (dark bar) and of each of EIF2B2–5 (*β*–*ε*; light bars, one per subunit) in the four development screens and the genome-wide K562 screen (EIF2B1 0.17, other subunits 0.21–0.33). **h**, Complex-specific subunits of RNase P and RNase MRP. Left, the two ribonucleases share most protein subunits; RPP21 is specific to RNase P (tRNA processing) and C18orf21 to RNase MRP (rRNA processing); dashed circles, unscreened subunits. Right, p53- and ISR-target scores in HepG2 and ISR-target scores in the genome-wide K562 screen for RPP21 (solid), C18orf21 (hatched) and each shared subunit (light bars; number screened in parentheses).

How much do structural and functional relationships contribute to coherence independently of other complex properties? In a joint regression of seven features across 667 complex–cell-line observations, the core fraction and co-dependency showed the strongest positive associations with coherence (approximately 0.13 per standard deviation for each, conditional on other features). Coherence also increased with measured-member count and decreased with annotated complex size, consistent with the modular responses of broad complexes. The features and cell-line effects explained 52% of the variation in coherence (Fig. 5c). Genetic dependency information is therefore informative at two levels: a gene’s dependency profile informs its response magnitude, while similarity between the 64-dimensional dependency features is associated with the direction shared by molecular partners. Because coherence estimates from sparsely measured complexes may benefit from information obtained in other contexts, we asked whether differences in coherence among complexes are conserved across cell types and states. Complex coherence was correlated across contexts (Spearman *r*_*s*_ = 0.67–0.86 among development lines, 0.89–0.92 among T-cell states and 0.42–0.81 between iPSCs and development lines; Fig. 5d), supporting the use of cross-context coherence information for sparsely measured complexes.

Coherence summarizes what members share, but individual members can depart from the shared response, and such departures limit recovery from partner averages (Fig. 5e). To understand their biological basis, we examined three assemblies in which subunits have specialized functions. Ribosomal stress activates p53 through the 5S ribonucleoprotein complex containing RPL5 and RPL11, which inhibits MDM2[43], so depleting either subunit can compromise this regulatory route even while disrupting the ribosome. Ribosomal-protein knockdowns induced p53 targets[44] in TP53-functional RPE1 and HepG2 (mean scores 0.39 and 0.32 for other ribosomal proteins), with little induction in K562 and Jurkat. In HepG2, however, RPL5 and RPL11 elicited scores of only 0.045 and 0.046, each below 95% of other ribosomal-protein knockdowns (Supplementary Results, Section 2.4). RPL5 also elicited weaker induction in RPE1, where RPL11 was absent from the analysed knockdown-filtered dataset. The five-source model predicted stronger p53 induction for these three knockdowns, with predicted scores at or above the mean predicted response of other ribosomal proteins in the corresponding cell line (Fig. 5f). The specialized regulatory functions of RPL5 and RPL11 provide a biological interpretation of these departures from the shared ribosomal response.

Specialized subunit functions also provide a basis for interpreting distinct responses in other molecular assemblies. The *α* subunit of eIF2B (EIF2B1) has specialized structural and regulatory roles in the integrated stress response (ISR)[45, 46]. Despite efficient depletion, its knockdown induced ISR targets less strongly than the other four subunits in K562, RPE1 and HepG2, with recurrence in the independent genome-wide K562 screen (0.17 versus 0.21–0.33; Fig. 5g; Supplementary Results, Section 2.4). In the overlapping RNase P and RNase MRP assemblies, which process precursor tRNA and rRNA, respectively[47], the RNase P-specific subunit RPP21 induced ISR targets in HepG2 (0.12), while shared subunits and the MRP-specific C18orf21 elicited p53 induction. The distinct ISR response of RPP21 recurred in genome-wide K562 (0.087 versus −0.053 to 0.006 for the compared subunits; Fig. 5h). Together, these examples provide a biological interpretation of the two response components underlying the partner-coverage law. Common molecular functions contribute to the shared responses that make complex partners mutually predictive, while specialized regulatory and biochemical functions can generate distinct responses whose recovery may require complementary information.

### The partner-coverage law predicts gains from additional measurements

Having established the biological determinants of coherence and its recurrence across cellular contexts, we asked whether the partner-coverage law could forecast the predictive benefit of new measurements before their responses were observed. We designed retrospective hide-and-reveal experiments in which 25%, 50% or 75% of training knockdowns that were partners of held-out targets were hidden. Using the remaining measurements, we estimated coherence and half-saturation for the partner predictor and forecast each target’s gain as the difference in expected recovery between the expanded and initial sets, reapplying the unified complex rule at both coverage levels (Fig. 6a; equation (23)). Candidate identities and memberships were available for forecasting, but their responses were revealed only subsequently; predictors were then refitted and evaluated against the same reference. Retrospective aggregate forecasts were weighted by measured reproducible direction energy (Supplementary Methods, Section 1.8).

**Fig. 6.**
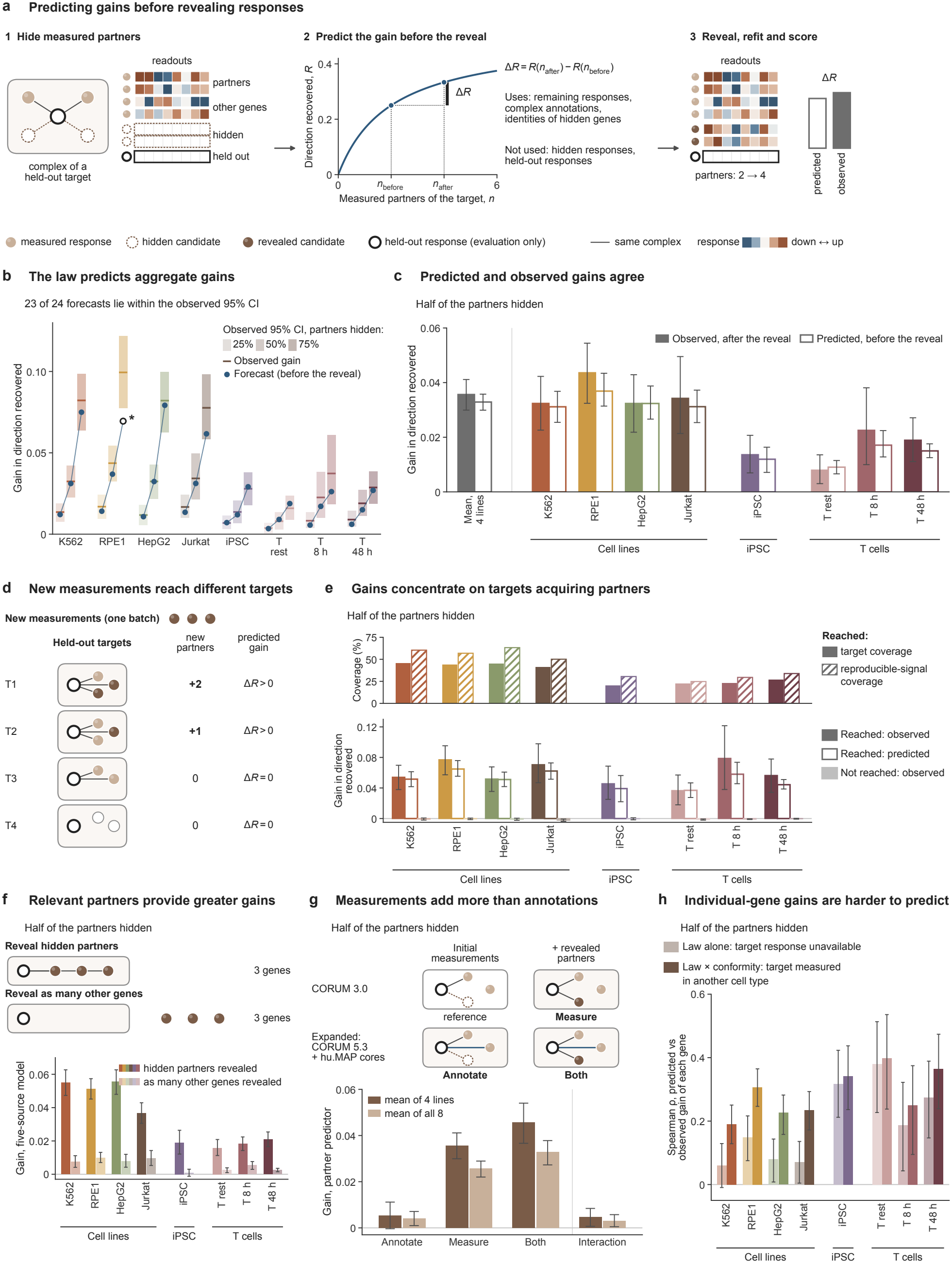
The partner-coverage law predicts gains from additional measurements before they are made. **a**, Retrospective hide-and-reveal design. (1) Within each cross-validation fold, 25%, 50% or 75% of training genes that are complex partners of held-out targets are hidden (dashed circles). (2) Coherence and half-saturation are estimated from the remaining responses, and each target’s expected gain Δ*R* = *R*(*n*_after_) −*R*(*n*_before_) is forecast with the unified complex rule applied at both coverage levels. Candidate identities and annotations are available, but their responses are hidden. (3) Candidate responses are revealed, predictors refitted and realized gains scored on the same held-out targets against a common reference (example, 2 → 4 partners). Aggregate forecasts in this retrospective analysis are weighted by measured reproducible direction energy. Gains are changes in direction recovered (1 − *ε*_⊥_) by the partner predictor unless stated, pooled over held-out genes with reproducible direction energies as weights; 857–1,491 held-out genes per dataset; three random repeats. **b**, The law predicts aggregate gains. Observed gain over all held-out targets (horizontal line, mean of three repeats; box, 95% CI) and forecast made before the reveal (blue points), with 25%, 50% or 75% of partners hidden (light to dark; left to right within each dataset). Forecasts lie within the observed 95% CIs in 23 of 24 comparisons and represent 84–92% of the mean realized gains in the development lines; the exception (asterisk, open symbol) is RPE1 with 75% hidden, where the forecast of 0.069 is below the observed gain of 0.099 (0.077–0.122). 95% CIs use 1,000 paired bootstrap resamples of genes. **c**, Predicted and observed gains with half of the partners hidden. Observed gain after reveal (filled) and forecast before reveal (open). Grey, mean of the development lines (observed 0.036, 95% CI 0.030–0.041; forecast 0.033, 95% CI 0.030–0.036). In iPSCs and T cells, forecasts of 0.009–0.017 fall within the intervals of observed gains of 0.008–0.023. 95% CIs use 1,000 paired bootstrap resamples of genes. **d**, New measurements reach different targets. A batch of new measurements (filled circles) raises the partner count of some held-out targets (T1, +2; T2, +1), which receive a positive forecast gain, but not of others (T3, T4), whose forecast gain is zero. **e**, Gains concentrate on targets acquiring partners (half hidden). Top, percentage of held-out targets that gain at least one measured partner on the reveal (target coverage, solid; 41–46% in the development lines, 20–27% in iPSCs and T cells) and their share of the reproducible direction energy (reproducible-signal coverage, hatched; 50–63% and 25–34%). Bottom, gain for reached targets, observed (filled) and forecast (open), and observed gain for targets not reached (grey), which is approximately zero. In the development lines, observed and forecast gains among reached targets are 0.063 and 0.057, respectively. 95% CIs use 1,000 paired bootstrap resamples of genes. **f**, Predictive value of relevant measurements. Gain in five-source direction recovery when half of the initially measured partner pool is hidden and then revealed (dark), or an equally sized set of training genes that are partners of no held-out target is revealed (light). Development-line means are 0.050 (95% CI 0.046–0.053) and 0.009 (0.007–0.011), respectively; paired difference, 0.041 (0.037–0.045). 95% CIs use 1,000 paired bootstrap resamples of genes. **g**, Individual and combined gains from annotations and measurements. Factorial comparison with half of the partner pool hidden and a common scoring reference: expanding CORUM 3.0 to CORUM 5.3 with hu.MAP 3.0 cores before reveal (annotate), revealing partners under CORUM 3.0 (measure), both changes, and their interaction (combined gain minus the sum of individual gains). Dark, mean of the development lines: annotate, 0.005 (95% CI −0.0004 to 0.011); measure, 0.036 (0.030–0.041); both, 0.046 (0.037–0.054); interaction, 0.005 (0.001–0.008). Light, mean of all eight datasets. 95% CIs use 1,000 paired bootstrap resamples of genes. **h**, Target-level gain forecasts and cross-context conformity. Spearman rank correlation (*r*_*s*_) of predicted and observed gains for individual targets acquiring partners (half hidden; three repeats pooled), restricted to targets measured in another context. Light, the law alone; dark, the forecast multiplied by target conformity, defined as the mean cosine similarity to its partner means across available source contexts, clipped to [0, 1]. Correlations were 0.06–0.15 and 0.19– 0.31 in the development lines and 0.19–0.38 and 0.25–0.40 in iPSCs and T cells, respectively; evidence of improvement was clearest in the development lines and T cells at 48 h. Error bars, 95% CIs from 1,000 bootstrap resamples of genes, retaining their repeat observations together.

Across eight datasets and three hiding fractions, 23 of 24 predicted gains fell within the observed 95% intervals (Fig. 6b). In the development lines, predicted gains represented 84–92% of the mean realized gains. With half of the partners hidden, the predicted aggregate gain was 0.033 (0.030–0.036), compared with 0.036 (0.030–0.041) observed (Fig. 6c). The law also captured the smaller aggregate gains in iPSCs and T cells (predicted 0.009–0.017, observed 0.008–0.023), where coverage is sparser. The exception was RPE1 with 75% of partners hidden, where the predicted gain of 0.069 underestimated the observed gain of 0.099 (0.077–0.122; Supplementary Results, Section 2.5). These results establish that the collective predictive benefit of additional measurements can be forecast from the remaining training responses, with retrospective aggregation weighted by the evaluation targets’ measured reproducible direction energy and slightly conservative estimates in the development lines.

An aggregate forecast conceals an uneven distribution of predictive gains: a candidate measurement can inform several targets while others acquire no additional partners (Fig. 6d). What, then, determines a panel’s benefit across a screen? With half of the partner pool hidden, 41–46% of development-line targets acquired partners upon reveal, representing 50–63% of reproducible direction energy. Recovery among these targets improved by 0.063, close to the forecast of 0.057, while recovery remained nearly unchanged for other targets. In iPSCs and T cells, the fraction of targets reached was smaller (20–27%), representing 25–34% of reproducible direction energy, but gains among reached targets (0.037–0.079) overlapped those in the development lines (0.052–0.077) (Fig. 6e). A panel’s predictive value thus depends on three quantities: the number of targets it reaches, their reproducible response energy and the incremental recovery it provides. The smaller aggregate gains in iPSCs and T cells therefore reflect, in part, the more limited reach of additional partner measurements. The importance of molecular relationships extended to the five-source model, for which revealing partners produced greater gains than revealing equally sized sets of other perturbations in the development lines (0.050 versus 0.009; paired difference 0.041, 95% interval 0.037–0.045; Fig. 6f).

Returning to the distinction between biological knowledge and experimental measurements, we asked how their individual and combined contributions shape predictive gains. We therefore crossed the choice of annotation resource with the availability of partner responses. In the development lines, expanding annotations with fixed responses improved partner recovery by 0.005 (95% interval −0.0004 to 0.011), revealing responses with the original annotations by 0.036, and combining both by 0.046, including a positive interaction of 0.005 (95% interval 0.001–0.008; Fig. 6g). More comprehensive molecular knowledge can therefore enhance the predictive value of measured responses, with the greater individual contribution in these comparisons arising from acquiring additional partner measurements.

Aggregate gains were well estimated, yet a forecast for an individual perturbation rests on a complex-level quantity. Among targets acquiring partners with available cross-context measurements, predicted and observed gains had Spearman correlations of 0.06–0.15 in the development lines. Weighting forecasts by *conformity*, the target’s similarity to its partner mean in another context, increased these to 0.19–0.31 (Fig. 6h). In iPSCs and T cells, correlations were 0.19–0.38 for the law alone and 0.25–0.40 with conformity. Evidence for improved gain forecasts was clearest in the development lines and T cells at 48 h; paired intervals for the increase included zero in iPSCs and in T cells at rest and at 8 h. Complex-level coherence therefore provides a basis for estimating collective gains, while measurements of the same target in another context help resolve differences among individual perturbations. These findings motivate a screen-wide acquisition objective in which each candidate experiment is evaluated by its expected contribution to the recovery of the remaining unmeasured responses.

### The partner-coverage law guides experimental selection and measurement allocation

The partner-coverage law provides a basis for experimental selection by quantifying the expected gains from measurements according to the targets they reach and their existing partner coverage. We asked whether selecting experiments by these expected gains could improve prediction under limited measurement budgets. In retrospective sequential replays of the four development screens, ten random splits per line reserved 30% of targets for evaluation and 10% for an initial pilot. Additional batches of 5% of all targets were selected from the remaining candidates, their measured responses revealed and the five-source model refitted (Fig. 7a). Quorum scores each candidate by summing its expected increments in normalized recovery, *n/*(*n* + *λ*), across the unmeasured evaluation targets it reaches, using common coherence, so that the score balances reach against diminishing returns at existing partner coverage (Fig. 7b; equations (26) and (27)). Candidates were selected greedily, updating partner counts after each choice, and *λ* re-estimated after each acquisition round. All selection rules shared the pilot, budgets, evaluation set and predictor, so differences reflect the choice of perturbations alone.

**Fig. 7.**
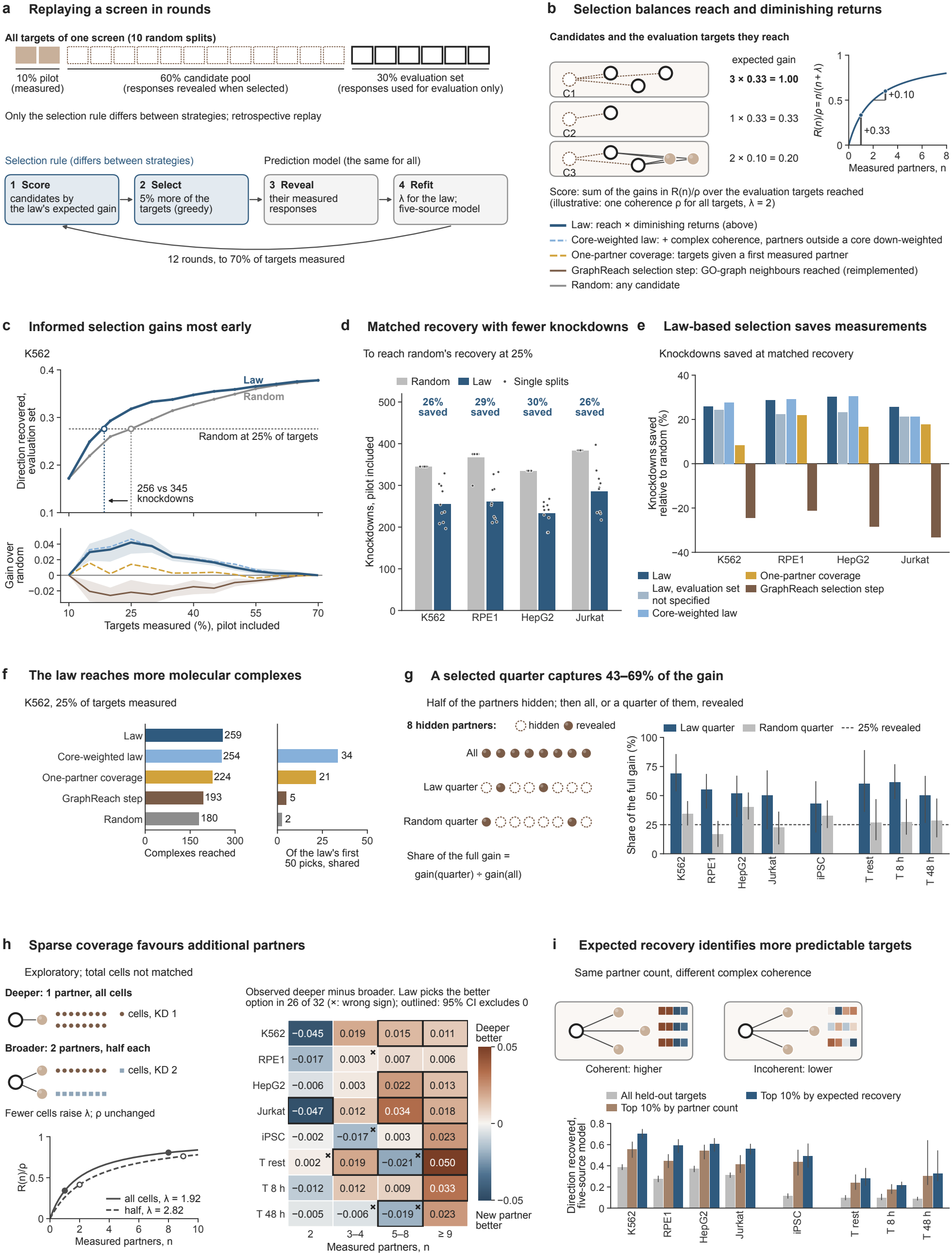
The partner-coverage law guides experimental selection and measurement allocation. **a**, Sequential retrospective acquisition. For each development line and ten random target splits, 30% of targets form an evaluation set, 10% form the measured pilot and 60% form the candidate pool. In each of 12 rounds, a strategy scores and greedily selects another 5% of targets (1, score; 2, select), reveals their measured responses (3) and refits the five-source model (4; *λ* re-estimated for Quorum), until 70% of targets are measured. All strategies use the same pilot, evaluation set, budgets, predictor and scoring reference. **b**, Selection balances reach and diminishing returns. The law scores each candidate by the sum, over the evaluation targets it reaches through shared complexes, of the expected increase in *R*(*n*)*/ρ* = *n/*(*n*+*λ*) given each target’s current partner count (illustrated with one coherence for all targets and *λ* = 2: a candidate that gives three targets their first partner scores 3 *×* 0.33 = 1.00, whereas one that adds a third partner to two targets scores 2 *×* 0.10 = 0.20). Strategies compared: Quorum, the acquisition rule based on the partner-coverage law (dark blue); the core-weighted law, which uses complex-specific coherence and down-weights partners outside the target’s hu.MAP core (light blue, dashed); one-partner coverage, which gives targets a first measured partner and then chooses at random (ochre, dashed); the reimplemented GraphReach selection step based on Gene Ontology-graph reach (brown); and random selection (grey). **c**, Informed selection gains most early (K562). Top, direction recovered (1 − *ε*_⊥_) on the evaluation set against the percentage of targets measured (pilot included), mean of ten splits, for the law and random selection; dotted lines, the law reaches random selection’s recovery at 25% of targets with 256 rather than 345 knockdowns. Bottom, gain over random selection for each strategy; shaded bands, 95% CIs for the law and GraphReach from 1,000 resamples of the ten splits. **d**, Matched recovery with fewer knockdowns. Knockdowns, pilot included, needed by random selection (grey) and the law (blue) to reach random selection’s recovery at 25% of targets, by interpolation between rounds; bars, mean of ten splits; points, individual splits (jittered); percentages, knockdowns saved by the law (26–30%). **e**, Knockdowns saved at matched recovery, relative to random selection, by the law (26–30%), the law with the evaluation set not specified, in which expected gains are summed over all unmeasured targets (21–24%), the core-weighted law, one-partner coverage (8–22%) and the GraphReach selection step (21–33% more knockdowns than random selection). **f**, Molecular coverage and overlap of selected perturbations (K562, 25% of targets measured, mean of ten splits). Left, number of complexes containing evaluation targets reached by each strategy (Quorum 259, core-weighted law 254, one-partner coverage 224, GraphReach 193, random 180). Right, overlap of each strategy with the first 50 post-pilot Quorum selections (approximately 34 for the core-weighted law and five for GraphReach). **g**, A selected quarter captures 43–69% of the gain. In the hide-and-reveal test with half of the partners hidden, a quarter of the hidden partners is revealed, chosen by the law (blue; greedy on the summed forecast with one *λ*) or at random (grey), and the gain is expressed as a share of the gain from revealing all of them (scored with the partner predictor and the unified complex rule; held-out genes with a CORUM 3.0 partner among the targets, 251–762 per dataset; mean of three repeats). Dashed line, 25%, the share expected if gains were evenly spread. The Quorum-selected quarter captures 50–69% in the development lines and 43–62% in iPSCs and T cells, against 17–40% and 27–33% for random quarters, respectively. Paired intervals for the difference in share of the full gain exclude zero in four of eight datasets. Error bars, 95% CIs from 1,000 bootstrap resamples of genes with their repeat observations retained together. **h**, Sparse coverage favours additional partners (exploratory). Left, breadth versus depth: one partner measured with all its cells (deeper) or two partners measured with half of their cells each (broader); in K562, halving the cells per knockdown raises *λ* from 1.92 to 2.82 while *ρ* is unchanged. Right, observed difference in direction recovered between *n* − 1 partners with all cells and *n* partners with half of their cells (deeper minus broader; brown, deeper better; blue, an additional partner better), by dataset and partner-count bin (*n* = 2, 3–4, 5–8 and ≥9; 47–303 genes per cell), with *λ* estimated separately at each depth. Outlined cells, 95% CI excludes zero; *×*, the law’s forecast has the opposite sign (wrong choice); the law picks the better option in 26 of 32 cells and in 11 of the 13 outlined cells. Nominal total cell counts are comparable at *n* = 2; at higher counts, the deeper option generally uses more cells. Thus the high-count comparisons do not represent equal-cell-budget allocations. Confidence intervals are 95% gene-bootstrap CIs (1,000 draws). **i**, Expected recovery identifies more predictable targets. Top, targets with the same partner count can differ in predictability because their complexes differ in coherence. Bottom, direction recovered by the five-source model (pooled) on all held-out targets (grey), on the 10% with the most measured partners (brown) and on the 10% with the highest expected recovery from the law with per-complex estimates (blue); 0.28–0.39, 0.42–0.56 and 0.56–0.71 in the development lines. Error bars, 95% CIs from 1,000 bootstrap resamples of the genes.

In the K562 acquisition trajectory, Quorum’s advantage over random selection was largest early in the acquisition process, when providing first partners to unmeasured targets has high expected value (Fig. 7c). At the recovery attained by random selection with 25% of targets measured, Quorum required 26–30% fewer knockdowns across the development lines, including the pilot (256 versus 345 in K562; Fig. 7d). One-partner coverage, which prioritizes giving unmeasured targets their first measured partner, saved 8–22% of knockdowns relative to random selection, indicating that part of the benefit comes from first partners alone, while the reimplemented GraphReach selection step required 21–33% more knockdowns than random selection at this operating point with the common predictor. To examine experimental selection when future prediction targets have not been specified, we withheld evaluation-target identities from acquisition and instead scored gains across all unmeasured targets. Quorum retained savings of 21–24% in this setting (Fig. 7e).

Which perturbations does the rule choose? At 25% coverage in K562, Quorum reached 259 complexes, compared with 224 for one-partner coverage, 193 for GraphReach and 180 for random selection (Fig. 7f). It therefore distributes measurements widely while investing in additional members where they remain informative. Does molecular substructure, so valuable at a fixed count, also improve screen-wide selection? A core-weighted acquisition rule reached 254 complexes and shared approximately 34 of Quorum’s first 50 selections, compared with five for the GraphReach step (Fig. 7f; Supplementary Fig. 3a), and incorporating complex-specific coherence and core membership produced similar integrated gains (mean difference −0.0001, 95% interval −0.0007 to 0.0005; Supplementary Results, Section 2.6). Molecular substructure thus helps identify informative partners for individual targets, while much of the screen-wide acquisition benefit is captured by distributing measurements according to coverage and diminishing returns. In a complementary partial-reveal experiment, a Quorum-selected quarter of hidden partners recovered 50–69% of the full reveal gain in development lines, compared with 17–40% for a random quarter; corresponding fractions were 43–62% and 27–33% in iPSCs and T cells (Fig. 7g). The gain fraction was higher for the selected quarter in all eight datasets, with paired intervals excluding zero in four. On the absolute direction-recovery scale, the corresponding intervals excluded zero in five datasets (Supplementary Results, Section 2.6). Predictive information is therefore unevenly distributed across candidate measurements.

Experimental design also requires allocating resources between measuring more perturbations and measuring individual responses more precisely. The law describes both: measuring additional partners increases *n*, while sampling more cells can reduce measurement noise and hence *λ*. In K562, halving the cell count increased *λ* from 1.92 to 2.82. Two partners measured at half depth recovered more direction than one at full depth in seven of eight datasets, and across the eight datasets and four count groups the law identified the higher-recovery option in 26 of 32 comparisons, including 11 of 13 with intervals excluding zero (Fig. 7h). In this exploratory comparison, deeper sampling yielded greater recovery at nine or more partners, although it generally used more total cells at these counts. These findings favour increasing measurement breadth at low partner coverage and demonstrate how the law can be used to evaluate the relative benefits of breadth and depth as coverage increases.

The same quantities also indicate which responses are already predictable, before any new measurement is made. In the development lines, five-source direction recovery increased from 0.28–0.39 across all targets to 0.42–0.56 for the top tenth ranked by partner count and 0.56–0.71 for the top tenth ranked by expected recovery. In iPSCs it increased from 0.11 to 0.49, and in T cells from 0.09–0.10 to 0.21–0.33, when ranking by the law (Fig. 7i). Accounting for both molecular coherence and partner coverage therefore identifies predictable responses more effectively than counting measured partners alone. The same principle guides both the acquisition of new predictive information and the assessment of the information a screen already contains.

### Quorum improves experimental selection in external genome-wide screens

An important test of the principles established in the development screens is whether they can guide experimental selection in new cellular contexts. We therefore tested two complementary selection principles in independent genome-wide X-Atlas/Orion screens[31]: selecting informative batches in HEK293T and selecting individual molecular partners in HCT116. These cell types were outside the development datasets and were profiled using a common dual-guide library with substantial guide overlap with the genome-wide K562 screen. For HEK293T (4.5 million cells, 15,799 eligible knockdowns), we fixed the acquisition and evaluation protocol before inspecting outcomes. Ten retrospective replays began with 1,580 randomly selected pilot knockdowns and reserved 4,740 evaluation targets, and each strategy selected one additional batch of 2.5%, 5%, 10% or 20% of all targets before its responses were revealed (Fig. 8a).

**Fig. 8.**
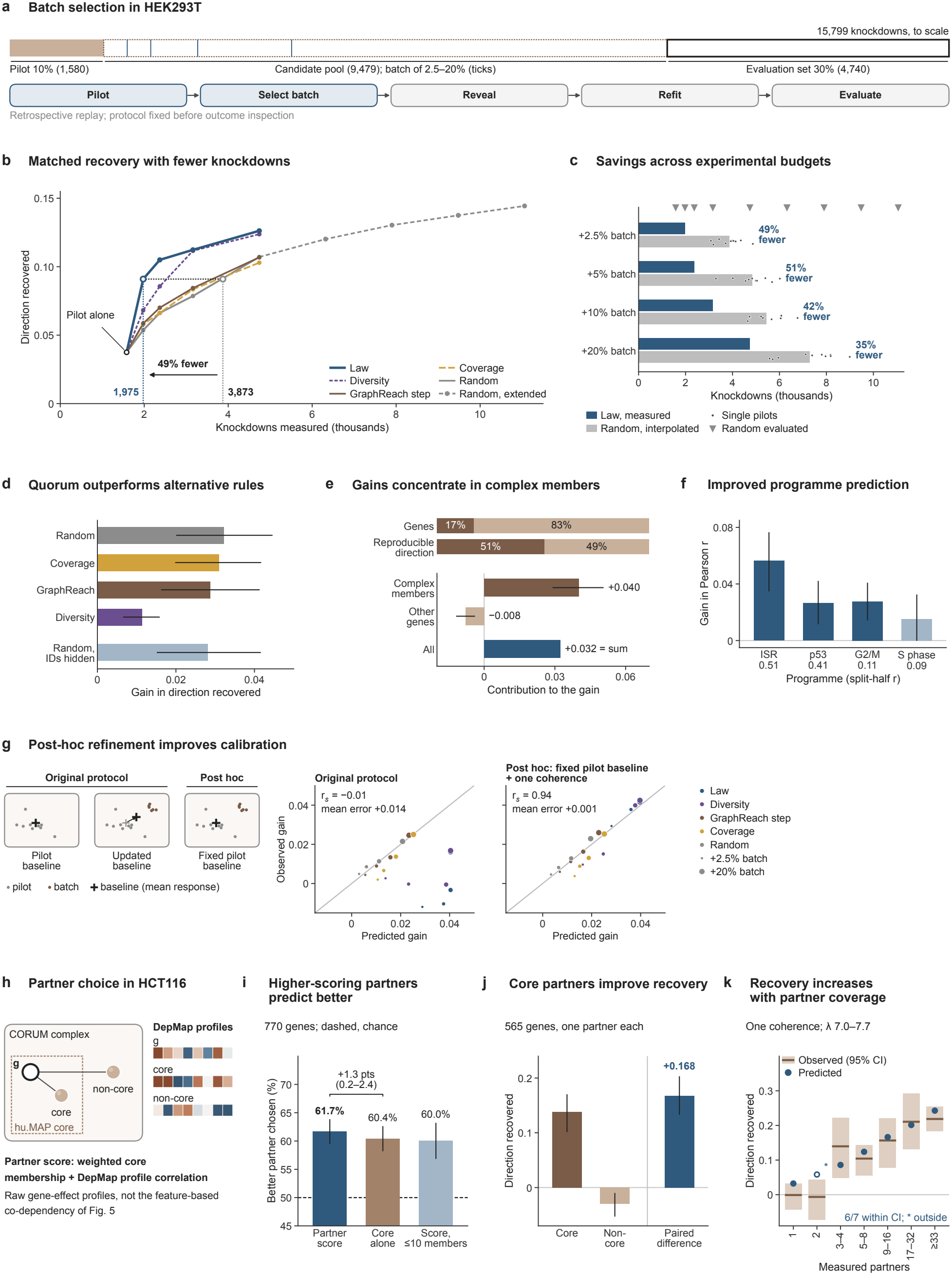
Quorum improves experimental selection in independent genome-wide screens. **a**–**g**, Batch selection in the HEK293T genome-wide screen. **a**, Protocol-fixed retrospective batch selection, drawn to scale. Of 15,799 eligible HEK293T knockdowns, 4,740 (30%) form a held-out evaluation set and ten random pilots of 1,580 knockdowns (10%) are drawn from the remaining targets. Each strategy ranks its 9,479 candidates using the available pilot responses and gene knowledge, selecting batches of 2.5%, 5%, 10% or 20% of all eligible knockdowns (ticks). Evaluation responses are excluded from acquisition and training. Selected responses from the published screen are revealed, the five-source model is refitted on pilot plus batch and direction recovery is scored against a common reference. The protocol was fixed before outcomes were inspected. **b**, Matched recovery with fewer knockdowns. Direction recovered (1 − *ε*_⊥_, pooled over the 4,740 evaluation genes; mean of ten pilots) against knockdowns measured (pilot plus batch), for batches selected by Quorum (the law-guided acquisition rule), by a diversity rule that spreads measurements over complexes, by the GraphReach selection step, by one-partner coverage and at random; random selection is extended to larger batches (grey dashed) only to read off the knockdowns it needs. From 0.04 with the pilot alone, the law’s batches recover 0.09–0.13, against 0.05–0.11 for random batches of the same size (mean difference 0.032, 95% CI 0.020–0.045). Dotted lines, with the smallest batch the law reaches with 1,975 knockdowns the recovery that random selection reaches with an estimated 3,873 (49% fewer). 95% CIs use 1,000 bootstrap resamples of evaluation genes, averaging the ten pilots within each draw and pairing strategy comparisons. **c**, Savings across budgets. For each batch size, knockdowns measured by the law (blue) and knockdowns random selection needs for the same direction recovered (grey; mean over pilots of a linear interpolation between evaluated random batch sizes, triangles; points, single pilots); percentages, knockdowns saved by the law (35–51%). The ten pilots share the evaluation set and candidate pool. **d**, Comparison with alternative acquisition rules. Mean gain in direction recovery across the four budgets for Quorum versus random selection, one-partner coverage, the GraphReach selection step and the diversity rule: 0.032 (95% CI 0.020– 0.045), 0.031 (0.019–0.043), 0.029 (0.015–0.041) and 0.011 (0.006–0.016), respectively. With evaluation-target identities withheld from acquisition, the gain over random selection is 0.028 (0.015–0.042; random, IDs hidden). 95% CIs use 1,000 bootstrap resamples of evaluation genes, averaging the ten pilots within each draw and pairing strategy comparisons. **e**, Gains concentrate in complex members. Top, CORUM complex members make up 17% of the evaluation targets (827 of 4,740) but 51% of their reproducible direction. Bottom, contribution of complex members (+0.040, 0.029–0.052) and of other genes (−0.008, −0.012 to −0.004) to the law’s gain over random selection (+0.032), both normalized by the reproducible direction of the whole evaluation set. 95% CIs use 1,000 bootstrap resamples of evaluation genes, averaging the ten pilots within each draw and pairing strategy comparisons. **f**, Prediction of biological programme scores. Difference between Quorum and random batches in Pearson correlation of predicted and measured scores for ISR, p53 targets, G2/M and S phase, computed from direction. Gains for ISR, p53 and G2/M are 0.056, 0.026 and 0.028, respectively, with 95% CIs excluding zero. Numbers below, split-half reproducibility (0.51, 0.41, 0.11 and 0.09, respectively); light bar, 95% CI includes zero. 95% CIs use 1,000 bootstrap resamples of evaluation genes, averaging the ten pilots within each draw and pairing strategy comparisons. **g**, Calibration of partner-based gain forecasts. Left, partner predictor reference (cross): mean response updated after acquisition under the original protocol, or fixed at the pilot in the post-hoc analysis. Right, observed versus forecast gain for 20 strategy–budget combinations (five strategies, four sizes; colour, strategy; point size, batch size); grey line, identity. The original protocol with complex-specific coherence gives Spearman *r*_*s*_ = −0.01 and mean forecast-minus-observed error +0.014 (Quorum +0.039, diversity +0.024). Retaining the pilot baseline and using common coherence in the post-hoc analysis gives *r*_*s*_ = 0.94 and mean error +0.001 (95% CI −0.006 to 0.007). The batch-selection comparisons in **b**–**d** use the original protocol. 95% CIs use 1,000 bootstrap resamples of evaluation genes, averaging the ten pilots within each draw and pairing strategy comparisons. **h**–**k**, Partner choice and the law in the HCT116 genome-wide screen (16,500 targets after initial filtering; halves from odd and even GEM batches). **h**, Ranking individual molecular partners. For a held-out target *g*, eligible candidate pairs comprise one measured partner sharing its hu.MAP core and one measured non-core partner within the same CORUM complex. A score combining core membership and correlation of raw DepMap dependency profiles (HCT116 column excluded) is fitted on the four development lines and fixed for HCT116. Each candidate independently predicts *g* using the same single-partner shrinkage coefficient fitted in development data. **i**, Accuracy of individual-partner ranking. Percentage of gene-weighted comparisons in which the higher-scoring candidate yields lower direction error, averaged first over eligible pairs within each target and then over targets (equal candidate scores excluded; tied prediction errors count as half). Pair score, 61.7% (95% CI 59.5–63.9%; 770 targets in 518 complexes); core membership alone, 60.4%; pair score for complexes with at most ten annotated members, 60.0% (483 targets). Bracket, gain from adding raw dependency-profile correlation, +1.3 percentage points (paired 95% CI 0.2–2.4). Dashed line, 50% (random choice). Error bars, 95% CIs from 10,000 bootstrap resamples of targets. **j**, Direction recovered from one core partner (0.138, 0.103–0.172) and from one non-core partner (−0.030, −0.052 to −0.010; worse than the mean-response baseline), and their paired difference (+0.168, 0.133–0.203), over 565 targets with positive reproducible direction energy, using a single-partner shrinkage weight fixed from the development lines. Error bars for the two levels, 95% CIs from 2,000 bootstrap resamples of targets; the stated paired difference interval uses 10,000 resamples. **k**, Coverage-law calibration in HCT116. Observed direction recovery under random folds (horizontal line; box, 95% CI) and forecast (points) for the common-coherence partner predictor across seven partner-count groups, comprising 2,844 held-out targets with measured partners. Forecasts fall within six of seven intervals; asterisk and open symbol, the two-partner group outside its interval. Pooled forecast and observed recovery are 0.160 and 0.147, respectively; 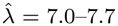 across folds, versus approximately 2 in development lines. 95% CIs use 1,000 bootstrap resamples of targets.

Quorum improved direction recovery over random selection at every budget (0.09–0.13 versus 0.05–0.11; mean difference 0.032, 95% CI, 0.020–0.045; Fig. 8b). At the smallest budget, 1,975 Quorum-selected and pilot knockdowns achieved the recovery requiring an estimated 3,873 randomly selected knockdowns. Across budgets, matched recovery required 35–51% fewer knockdowns (Fig. 8c). These savings were achieved despite substantially slower accumulation of predictive information in HEK293T (*λ* ≈ 7 versus approximately two in the development lines). Quorum also exceeded one-partner coverage, the GraphReach selection step and a molecular-diversity rule (prioritizing complexes with fewest measured members) by 0.031, 0.029 and 0.011, respectively, averaged across budgets, with all confidence intervals excluding zero. When evaluation-target identities were withheld, Quorum improved recovery by 0.028 over random selection, with savings of 26– 51% (Fig. 8d; Supplementary Table 6). Accounting for the additional recovery expected from each candidate therefore complements the benefit of broad molecular coverage.

How were these predictive gains distributed across the screen? The improvement was concentrated among complex members, which accounted for a disproportionately large fraction of reproducible direction energy. The 827 CORUM-annotated targets represented 17% of the evaluation set but 50.7% of reproducible direction energy. Their contribution to the additional recovery was 0.040, compared with −0.008 for other targets, yielding the net improvement of 0.032 (Fig. 8e). These gains extended to biologically meaningful transcriptional programmes: Quorum improved prediction of ISR, p53 and G2/M programme scores, with correlation gains of 0.056, 0.026 and 0.028, respectively, and confidence intervals excluding zero. The improvement for S-phase genes was smaller, with an interval including zero. The greater reproducibility of the ISR and p53 scores (split-half correlations of 0.51 and 0.41 versus 0.11 and 0.09 for G2/M and S phase) provides context for the differences in programme-level prediction (Fig. 8f). Removing both the mean-response axis and the axis defined by the mean response to common-essential gene knockdowns in a post-hoc sensitivity analysis retained a direction recovery gain of 0.032, while reducing the full-response-equivalent gain from approximately 1.6 to 0.9 percentage points (Supplementary Results, Section 2.9).

Successful experimental selection and accurate forecasting of the resulting gains are distinct objectives. Although Quorum improved selection in HEK293T, forecasting the magnitude of these gains presented an additional challenge. Under the protocol-fixed evaluation, forecasts overestimated gains for Quorum and diversity-selected batches (mean excess 0.039 and 0.024), with an overall mean forecast excess of 0.014 and a Spearman correlation of −0.01 between forecasts and observed gains across the 20 strategy–budget combinations (Fig. 8g). Molecularly enriched batches shifted the measured mean response, changing predictions even for targets acquiring no additional partners. Such changes in the reference response introduce a source of predictive variation beyond the gains attributed to increasing partner coverage. A post-hoc analysis retaining the pilot baseline and using common coherence increased the forecast–observation correlation to 0.94, with a mean forecast error of 0.001. Quorum’s mean predicted and observed gains were then 0.036 and 0.038 (Supplementary Results, Section 2.8). The retrospective selection benefit was established under the original protocol, while the refined calibration identifies a role for baseline stability that can be tested prospectively.

The second principle applies at the level of an individual complex: can molecular knowledge identify the more informative partner before measurement? In HCT116 (3.4 million cells, 16,500 targets after the initial filters), we compared candidate pairs within the same CORUM complex, one sharing a hu.MAP core with the target and one outside it. A score combining core membership and the correlation of raw DepMap dependency profiles was fitted in the development lines and fixed for external evaluation (Fig. 8h). Across 770 targets in 518 complexes, the higher-scoring partner yielded more accurate prediction in 61.7% of gene-weighted comparisons (95% CI, 59.5–63.9%; chance 50%), including 60.0% in complexes with at most ten members. Adding raw dependency-profile correlation improved core-only ranking (60.4%) by 1.3 percentage points (95% CI, 0.2–2.4; Fig. 8i). Among 565 targets with positive pooled reproducible direction, a core partner recovered 0.138, compared with −0.030 for a non-core partner, at a common shrinkage weight fixed from the development lines (paired gain 0.168, 95% CI, 0.133–0.203; Fig. 8j). The advantage persisted using local shrinkage (0.090 versus 0.023; Supplementary Results, Section 2.7). Structural and functional relationships therefore identify particularly informative partners within individual complexes, and their predictive value transfers to a cellular context outside the development datasets.

Finally, the partner-coverage law also generalized to HCT116: among 2,844 held-out targets with measured partners, common-coherence forecasts fell within six of seven observed intervals, with predicted and observed pooled recovery of 0.160 and 0.147 (*λ* = 7.0–7.7; Fig. 8k). Recovery remained near zero with one or two partners, and the law overestimated the two-partner group. The predictor using the unified complex rule also matched six of seven intervals but overestimated pooled recovery (0.196 predicted versus 0.145 observed; excess 0.051, 95% CI, 0.029–0.076) (Supplementary Results, Section 2.7). Together, the external genome-wide evaluations demonstrate how molecular organization can guide experimental design at two complementary scales: allocating measurements across a screen according to their expected predictive gains and identifying particularly informative partners within individual molecular assemblies. Supplementary Table 6 summarizes the findings across cellular contexts.

### Cellular context and experimental coverage shape perturbation predictability

The partner-coverage law was developed in essential-gene screens, where measured molecular partners are relatively abundant. Does the same relationship between coherence, coverage and recovery hold in cellular contexts with different biological and experimental characteristics? We examined iPSCs and primary CD4^+^ T cells in three activation states, where fewer targets have measured partners[29, 30]. Estimating the law’s parameters from local measurements with cross-line coherence priors (Fig. 9a), forecasts fell within observed intervals in 22 of 24 partner-count groups (Fig. 9b). Across the development lines, iPSCs, T cells and HCT116, 53 of 58 forecasts fell within the observed intervals (Supplementary Table 6). Pooled iPSC recovery was 0.244 versus 0.281 predicted, with forecast-minus-observed differences between −0.030 and 0.031 across T-cell states. These calibration comparisons, including the pooled iPSC estimate, are summarized in Supplementary Table 6. The same quantitative relationship therefore extends across contexts with different biological and experimental characteristics.

**Fig. 9.**
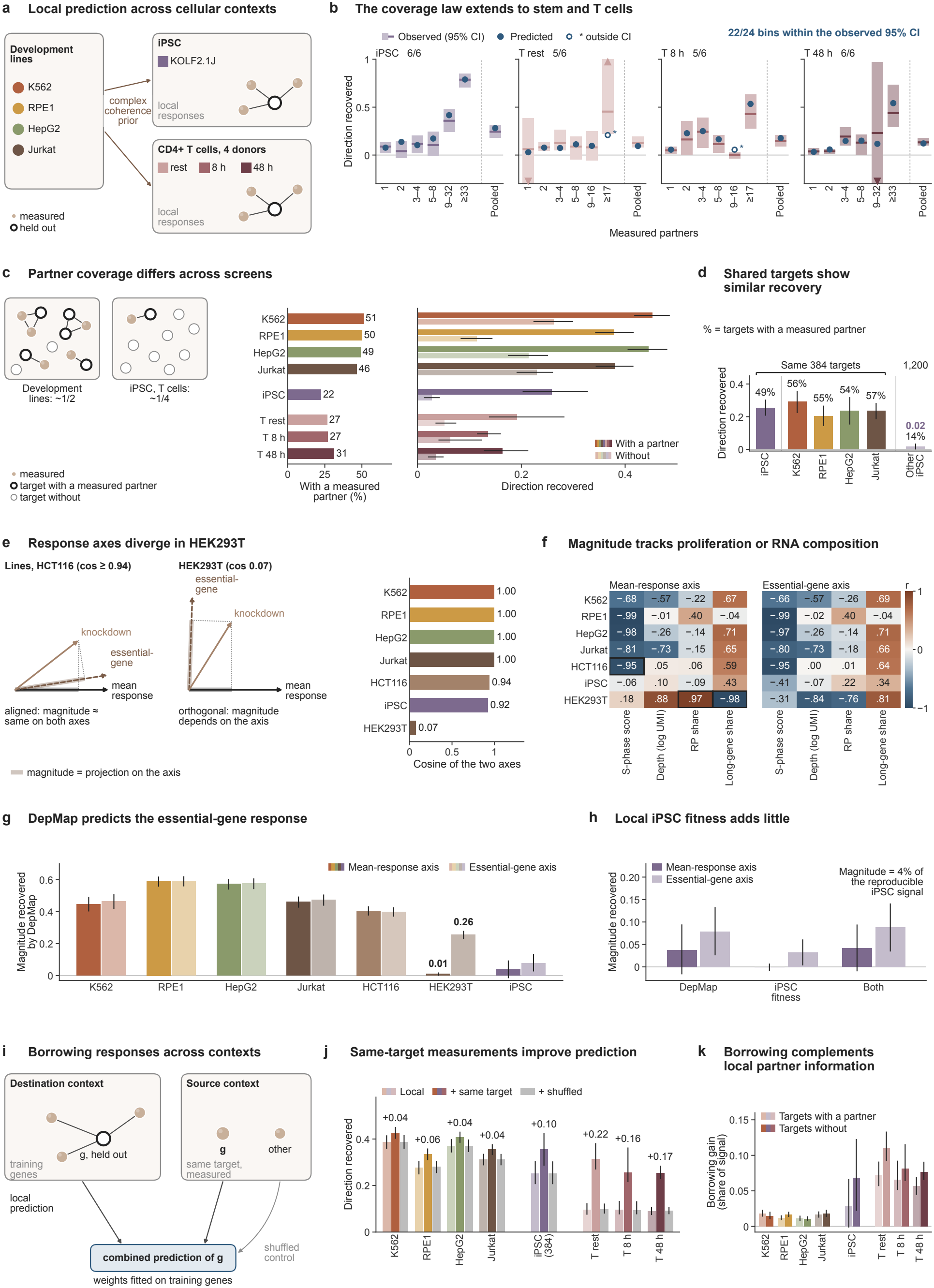
Cellular context and experimental coverage shape perturbation predictability. **a**, Prediction across cellular contexts. Local models for iPSCs (1,584 targets) and each primary CD4^+^ T-cell state (four donors; 1,240–1,299 targets per state) use measured responses in the destination training fold. Coherence estimates from the four development lines provide a prior for sparsely measured complexes. **b**, The coverage law extends to stem and T cells. Direction recovered (1 − *ε*_⊥_) by the partner predictor with the unified complex rule under random folds, by partner-count bin and pooled over all genes with a measured partner: observed (horizontal line; box, 95% CI) and forecast from training-only parameter estimates, pooled using measured reproducible direction energy (points), each state with its own forecast; bins merged where genes are few are labelled with their ranges. Forecasts lie within the observed 95% intervals in 22 of 24 bins (6/6 in iPSCs, 5/6 in T rest, 5/6 in T 8 h and 6/6 in T 48 h); asterisk and open symbol, forecasts outside the interval (T rest, ≥17 partners; T 8 h, 9–16 partners). Intervals beyond the axis end in an arrowhead. 28–108 genes per bin (354 genes with a partner in iPSCs; 329, 350 and 395 in the T-cell states). Error bars, 95% gene-bootstrap CIs (1,000 draws, paired for predictor differences). **c**, Partner coverage differs across screens. Left, schematic: about half of targets in the development lines, but about a quarter in iPSCs and T cells, have a measured partner. Middle, percentage of targets with at least one measured CORUM partner. Right, direction recovered by the five-source model under random folds, pooled over targets with (dark) and without (light) a measured partner; recovery is higher with a partner in every dataset. Error bars, 95% gene-bootstrap CIs (1,000 draws, paired for predictor differences). **d**, Library composition and direction recovery. Five-source direction recovery for the 384 iPSC targets also represented in at least one development library (0.25), for their corresponding subsets in each development line (254–341 targets per line; 0.20–0.29), and for the remaining 1,200 iPSC targets (0.02). Paired differences between overlapping subsets have CIs including zero. Percentages, targets with a measured CORUM partner (49% in overlapping iPSC targets, 54–57% in development lines, 14% in remaining iPSC targets). Error bars, 95% gene-bootstrap CIs (1,000 draws, paired for predictor differences). **e**, Response axes diverge in HEK293T. Left, when the mean-response axis and the essential-gene axis (mean response of knockdowns of common-essential genes, defined from DepMap) are aligned, magnitude is nearly the same along either; when they are orthogonal, magnitude depends on the axis. Right, cosine similarity of the two axes in each screen (0.92–1.00 except HEK293T, 0.07). **f**, Magnitude tracks proliferation or RNA composition. Noise-adjusted correlations calculated from cross-half covariances averaged over five splits (one odd/even batch split in HCT116 and HEK293T), between knockdown magnitude along the mean-response axis (left) or essential-gene axis (right) and changes relative to same-batch controls in S-phase score, sequencing depth (ln UMI), the ribosomal-protein (RP) count fraction and the long-gene count fraction. **g**, Genetic dependencies and the essential-gene response. Magnitude recovery (1 − *ε*_*M*_) by DepMap alone along the mean-response axis (dark) and essential-gene axis (light). Mean-response magnitude recovery is 0.45–0.59 in development lines, 0.41 in HCT116 and 0.01 in HEK293T; in HEK293T, recovery along the essential-gene axis is 0.26. Error bars, 95% gene-bootstrap CIs (1,000 draws, paired for predictor differences). **h**, Local iPSC fitness adds little. iPSC magnitude recovered by DepMap, by KOLF2.1J fitness measured in the same line, or by both, along each axis. Magnitude along the mean-response axis accounts for about 4% of the reproducible iPSC signal. Error bars, 95% gene-bootstrap CIs (1,000 draws, paired for predictor differences). **i**, Prediction using same-target measurements across contexts. The destination five-source prediction for held-out target *g* is combined with measured source responses of *g*, centred in each source, aligned by gene and projected orthogonally to the destination mean-response axis. Two weights are fitted using destination training genes and nested cross-fitted local predictions. In the shuffled control, source target identities are permuted and the combination weights refitted. T-cell states share donors and guide designs. **j**, Direction recovery from same-target measurements. Local five-source prediction (light), local prediction combined with same-target source measurements (dark), and shuffled-source control (grey). Recovery increases by 0.037–0.057 in development lines, from 0.25 to 0.36 for 384 overlapping iPSC targets, and from 0.09–0.10 to 0.25–0.32 across T-cell states (numbers above, rounded gains). Source contexts are the other three development lines, the development lines for iPSCs and the other two activation states for T cells. Shuffled sources change recovery by −0.002 to 0.003. Error bars, 95% gene-bootstrap CIs (1,000 draws, paired for predictor differences). **k**, Borrowing complements local partner information. Gain from borrowing contributed by targets with (light) and without (dark) a measured CORUM partner, each expressed as a share of the reproducible response of all held-out targets in the development lines and T-cell states and of the 384 shared iPSC targets in iPSCs. Error bars, 95% gene-bootstrap CIs (1,000 draws, paired for predictor differences).

Despite the agreement between predicted and observed recovery, overall direction recovery was lower in iPSCs and T cells. Is this a property of the cellular context or of what has been measured in it? Only 22% of iPSC targets and 27–31% of T-cell targets had a measured CORUM partner, compared with 46–51% in the development lines, and in every dataset the five-source model recovered more direction for targets with measured partners (Fig. 9c). To examine the contribution of library composition, we compared targets represented in both settings. For 384 iPSC targets overlapping at least one development library, direction recovery was 0.25, comparable to 0.20–0.29 for the corresponding subsets in development lines, with confidence intervals for paired differences including zero. Partner coverage was also similar (49% in iPSCs and 54–57% in development lines). Among the remaining 1,200 iPSC targets, only 14% had a measured partner and direction recovery was approximately 0.02 (Fig. 9d). Library composition and molecular coverage thus contribute to the observed differences in predictability across cellular systems.

Magnitude revealed a different source of context dependence: the variation represented by the common response. The mean-response axis aligned closely with the axis defined by common-essential knockdowns in development lines and HCT116 (cosine 0.94–1.00), and in iPSCs (0.92), but in HEK293T the axes were nearly orthogonal (0.07; Fig. 9e). What, then, does the HEK293T mean response represent? Noise-adjusted correlations with cellular covariates revealed that magnitude was associated with lower S-phase scores in development lines and HCT116 (−0.68 to −0.99), whereas HEK293T magnitude along the mean response was closely associated with RNA composition and sequencing depth: correlations with ribosomal-protein fraction, long-gene fraction and sequencing depth were 0.97, −0.98 and 0.88 (Fig. 9f). Along the essential-gene axis, the S-phase correlation became negative (−0.31), while the associations with sequencing depth and the ribosomal-protein and long-gene fractions changed sign. In iPSCs, the weak association of mean-response magnitude with S phase (−0.06) strengthened along the essential-gene axis (−0.41). These results distinguish the common response to essential-gene knockdown from a composition-associated response (Supplementary Results, Section 2.9).

This distinction has direct consequences for prediction. DepMap recovered 0.45–0.59 of mean-response magnitude in development lines and 0.41 in HCT116, but only 0.01 in HEK293T, increasing to 0.26 along the essential-gene axis (Fig. 9g). The predictive value of genetic dependencies thus depends on the variation represented by the response axis. In iPSCs, changing the axis improved recovery only from approximately 0.04 to 0.08, and adding local fitness measurements produced little additional recovery (Fig. 9h; Supplementary Results, Section 2.10). Magnitude accounts for only about 4% of reproducible response in iPSCs, whose principal opportunity for improved prediction lies in direction.

Where measured partners are sparse, the target itself may have been measured elsewhere. Can such measurements of the same perturbation complement locally available molecular information? In this separate prediction setting, we combined the local five-source prediction with source-context measurements of the same target, aligned to destination readouts and projected onto its direction subspace, using weights fitted within destination training data (Fig. 9i; equation (28)). Direction recovery increased by 0.037–0.057 in development lines, from 0.25 to 0.36 for overlapping iPSC targets and from 0.09–0.10 to 0.25–0.32 across T-cell states, while shuffling source target identities changed recovery by at most 0.003 (Fig. 9j). Importantly, the improvement extended to targets without locally measured complex partners: direction recovery increased from 0.09 to 0.27 for overlapping iPSC targets without partners and from 0.04–0.06 to 0.20–0.25 across T-cell states (Supplementary Results, Section 2.10). Across development lines, gains expressed relative to full reproducible response were similarly distributed among targets with and without measured partners, while in iPSCs and T cells the latter group contributed more (Fig. 9k). Cross-context measurements thus provide complementary target-associated information, including possible shared guide effects and, across T-cell states, shared donor effects. The predictive gains obtained beyond local partner coverage raise a final question: how much of the remaining response information is accessible through additional molecular partner measurements, and how much requires complementary sources of information?

### Reproducible direction beyond complex coverage guides targeted measurements

By forecasting the gains available from additional partner measurements, the law also identifies where completing annotated complex coverage would offer limited further recovery. We partitioned reproducible response into recovered and missing magnitude and direction, and divided missing direction into that of targets outside annotated complexes, the forecast gain from remaining partners of the assigned complexes, and the residual expected after completing their coverage (Fig. 10a,b; Methods). Across eight datasets, completing partner coverage of the assigned CORUM complexes was predicted to recover only 3.4–6.1% of missing direction, including both screened partners withheld during evaluation and previously unscreened partners. The latter accounted for 3.0–4.5% of missing direction. Measuring these unscreened partners (828–976 additional knockdowns per development line) was predicted to add 0.013–0.025 of the full reproducible response; gains were 0.032 in iPSCs and 0.022–0.030 in T cells (Fig. 10c; Supplementary Table 7). The remaining missing direction lies in targets outside annotated complexes or in responses not recovered through completion of the assigned complexes. In iPSCs and T cells, where 59–67% of targets lacked annotated complex membership, missing direction from these targets alone represented 0.39–0.50 of the full reproducible response (Fig. 10b; Supplementary Table 7). Substantial further recovery in these contexts therefore requires exploring sources of predictive information beyond currently annotated partners.

**Fig. 10.**
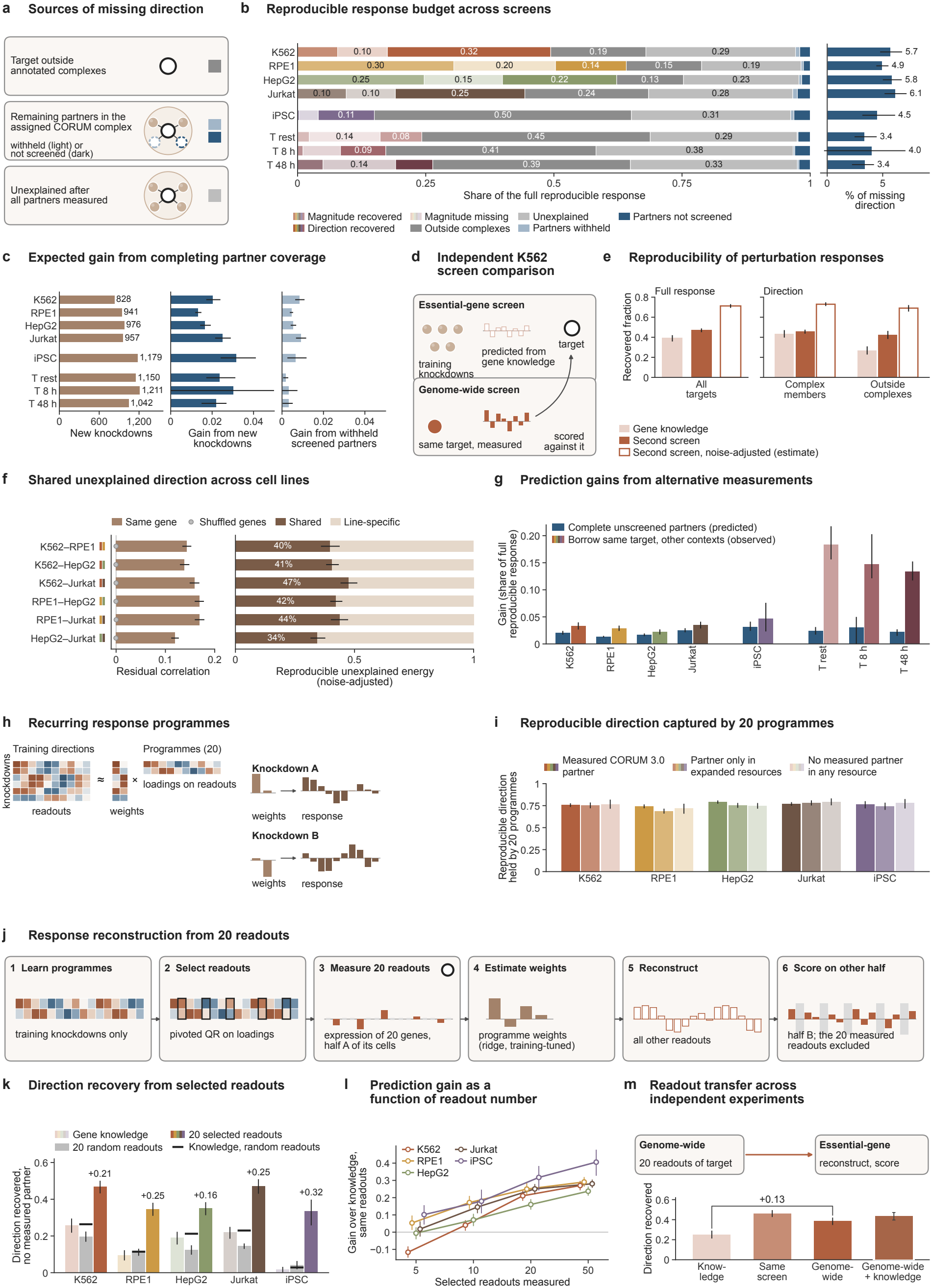
Reproducible direction beyond complex coverage guides targeted measurements. **a**, Partition of missing direction. Unrecovered direction is assigned to targets outside CORUM 3.0 complexes (dark grey), expected gains from remaining annotated partners that are screened but withheld in the evaluation fold (light blue) or not screened (dark blue), and direction expected to remain unrecovered after completing the selected complex’s coverage under the law (light grey). **b**, Reproducible-response budget across screens. Five-source recovery under random folds for all held-out targets (1,338– 1,534 per development line, 1,584 in iPSCs and 1,240–1,299 per T-cell state). Recovered and unrecovered magnitude and direction are pooled as shares of total reproducible response energy (each bar sums to 1). Missing direction is partitioned as in **a**, with partner gains forecast under the unified complex rule and jointly capped at the unrecovered direction of complex members. Values of at least 0.08 are labelled. Right, predicted share of missing direction recoverable from remaining annotated partners (withheld plus unscreened; 3.4–6.1%). Error bars, 95% CIs from 1,000 bootstrap resamples of the genes. **c**, Expected gains and experimental requirements for completing annotated partner coverage. Left, number of distinct unscreened genes in the complexes selected for targets (828–976 per development line, 1,179 in iPSCs and 1,042–1,211 in T cells). Middle, forecast gain from measuring these genes (0.013–0.025 in development lines, 0.032 in iPSCs and 0.022– 0.030 in T cells). Right, forecast gain from including screened partners withheld in evaluation folds (0.002–0.009). Gains are shares of the full reproducible response. Error bars, 95% CIs from 1,000 bootstrap resamples of the genes. **d**, Independent K562 screen comparison. For 1,351 targets represented in both essential-gene and genome-wide K562 screens, essential-screen responses are predicted by the five-source model trained on other knockdowns or by the centred and rescaled genome-wide measurement of the same target. Both use the essential-screen reference and 2,000 readouts (1,963 shared with the genome-wide screen). **e**, Recovered fraction of the full response for all targets (left) and of direction for complex members and targets outside complexes (right), for gene knowledge (light), the genome-wide screen (dark) and the genome-wide screen corrected for its sampling noise (open; estimate). Full response, 0.39, 0.47 and 0.71; direction, 0.43, 0.46 and 0.73 for complex members and 0.27, 0.42 and 0.69 for targets outside complexes. Error bars, 95% CIs from 1,000 bootstrap resamples of the genes. **f**, Shared unexplained direction across cell lines. The unexplained direction of a gene (its measured direction minus the five-source held-out prediction) compared between two development lines on the readouts both measure. Left, mean cosine similarity of the same gene’s unexplained directions (bars; 0.12–0.17) and the same with genes shuffled (grey points; 0.000 in every pair, s.d. over 100 draws at most 0.003). Right, the noise-adjusted share of reproducible unexplained energy shared between the two lines (dark; 34–47%) and not shared between the two lines (light). The development screens share guide designs, so the shared part may include guide-associated effects. Error bars, 95% CIs from 1,000 bootstrap resamples of the genes. **g**, Prediction gains from alternative measurements, as shares of the full reproducible response: forecast gain from screening all unscreened partners (blue; **c**) and observed gain from borrowing the same target’s measured direction from other contexts (dataset colours; the other three lines, the development lines for iPSCs and the other two states for T cells). Borrowing adds 0.022–0.035 in the development lines, 0.047 (0.023–0.076) across all 1,584 iPSC targets and 0.133–0.183 in T cells. Error bars, 95% CIs from 1,000 bootstrap resamples of the genes. **h**, Shared transcriptional programmes. The direction matrix of training knockdowns (targets *×* readouts) is represented by 20 programmes, each defined by loadings across readouts. Weighted combinations of these programmes describe different response directions (examples A and B). **i**, Share of reproducible direction captured by the 20 programmes for held-out targets with a measured CORUM 3.0 partner, targets with a measured partner only under expanded resources, and targets with no measured partner in any resource (69–80% across the two groups without a measured partner in the development lines, 74–78% in iPSCs; 74–79% for targets with a measured partner in the development lines). Error bars, 95% CIs from 1,000 bootstrap resamples of the genes. **j**, Partial-response reconstruction from 20 selected readouts. (1) Programme basis learned from training knockdowns only. (2) Readouts selected by pivoted QR decomposition of the unrotated programme loadings augmented with the mean-response template. (3) Selected expression changes for a held-out target without a measured CORUM 3.0 partner obtained from half A of its cells, using the transcriptome-wide normalization. (4) Magnitude and programme weights fitted jointly by ridge regression with an unpenalized magnitude coefficient; penalty and scale estimated in training data. (5) Direction reconstructed on complementary readouts. (6) Recovery evaluated against half B, with both half assignments evaluated. Selected readouts are excluded from scoring, and knowledge-based comparators are evaluated on the same remaining readouts. **k**, Direction recovered for targets without a measured CORUM 3.0 partner by gene knowledge (light), 20 random readouts (grey), gene knowledge scored on the complementary readouts of the random panels (black lines) and 20 selected readouts (dataset colour); numbers, gain of the selected readouts over gene knowledge (+0.16 to +0.25 in the development lines; +0.32 in iPSCs, from 0.017 to 0.334). Error bars, 95% CIs from 1,000 bootstrap resamples of the genes. **l**, Gain over gene knowledge, measured on the same remaining readouts at each panel size, against the number of selected readouts (5, 10, 20 and 50; 21 initial QR pivots plus 29 maximum-leverage additions for the 50-readout panel; from −0.12 to 0.10 with 5 readouts and 0.24–0.41 with 50). Error bars, 95% CIs from 1,000 bootstrap resamples of the genes. **m**, Transfer of partial measurements across independent experiments. The 20 selected readouts of each target measured in the genome-wide K562 screen are used to reconstruct its essential-screen direction; panel selection is restricted to shared readouts, using the essential-screen training basis. Bars, direction recovery by gene knowledge, within-screen selected readouts, genome-wide selected readouts (+0.13 over knowledge, 95% CI 0.10–0.17, versus +0.21 within screen) and the combined genome-wide readout and gene-knowledge predictor (0.44; gain of 0.18 over gene knowledge, 95% CI, 0.16–0.21). The same complementary readouts and essential-screen scoring episodes are used for the 668 of 677 K562 targets in **k** with eligible genome-wide profiles. Combination coefficients use nested cross-fitted five-source predictions on training genes. Error bars, 95% CIs from 1,000 bootstrap resamples of the genes.

How much of the direction that remains unexplained by molecular knowledge can be recovered from independent experimental measurements? We compared 1,351 shared targets in the essential-gene and independent genome-wide K562 screens (Fig. 10d). The five-source model recovered 0.39 of the full response, compared with 0.47 for the centred and rescaled repeat measurement and an estimated 0.71 after adjustment for its cell-sampling noise. For direction, the knowledge-based prediction was closer to repeat-measurement recovery for complex members (0.43 versus 0.46) than for targets outside complexes (0.27 versus 0.42), despite similar noise-adjusted repeat recovery for the two groups (0.73 versus 0.69; Fig. 10e). The opportunity for complementary measurements was therefore particularly evident among targets outside annotated complexes. Moreover, residual responses recurred across development lines: mean same-target cosine similarities of 0.12–0.17 exceeded the shuffled reference of 0.000, and 34–47% of reproducible unexplained energy was estimated to be shared between lines (Fig. 10f). This shared signal can include target-associated and guide-associated effects. Consistent with this, borrowing same-target measurements from other contexts added 0.022–0.035 of full-response recovery in development lines, comparable to or greater than the expected gains from unscreened annotated partners. The corresponding gain was 0.05 across all iPSC targets, compared with 0.03 predicted from partners, with overlapping confidence intervals, and 0.13–0.18 across T-cell states, five- to eightfold the predicted partner gain (Fig. 10g; Supplementary Results, Sections 2.10–2.11). Substantial reproducible information beyond complex coverage therefore remains accessible experimentally.

What kinds of measurements could recover this information? We asked whether poorly predicted perturbations produce largely distinct expression patterns or engage a shared set of transcriptional programmes that could be exploited for prediction. We extracted 20 recurring programmes from training directions (Fig. 10h). For targets without measured CORUM 3.0 partners, these programmes represented 69–80% of reproducible direction in development lines and 74–78% in iPSCs, including targets without a measured partner in expanded molecular resources. The proportion represented was comparable to that for targets with measured partners (Fig. 10i; Supplementary Table 8). A compact response space therefore exists even for perturbations poorly predicted from molecular knowledge, with programmes associated with mitochondrial transcription, RNA exosome perturbation and the ISR recurring across development lines (Supplementary Results, Section 2.12). The limited gains from predicting programme weights using gene knowledge reveal a distinction between two prediction problems: reconstructing a response from its programme weights and determining how an individual perturbation engages those programmes. The low-dimensional structure of perturbation responses provides a basis for the former, while the latter requires additional predictive information.

The compact response space suggests that measuring a small number of informative readouts of the target itself could reveal how it engages shared transcriptional programmes. Within each fold, we selected 20 readouts by pivoted QR decomposition of the programme loadings and mean-response template. Using expression values from one half of a held-out target’s cells, we jointly estimated magnitude and programme weights and reconstructed direction on the remaining readouts, evaluating against the other half with both assignments exchanged (Fig. 10j; Methods). For targets without measured CORUM partners, this partial measurement increased direction recovery over gene knowledge by 0.16–0.25 in the development lines; in iPSCs, recovery increased from approximately 0.02 to 0.33 (Fig. 10k). The choice of readouts was critical: random panels of 20 readouts provided little additional recovery over their matched knowledge baseline, with gains from larger random panels varying among contexts (Supplementary Results, Section 2.12). Increasing the selected panel to 50 readouts yielded gains of 0.24–0.41 (Fig. 10l; Supplementary Table 9). Shared transcriptional programmes thus provide a basis for selecting informative expression measurements that support reconstruction of the remaining response.

Would such a panel have to be measured in the same experiment? To evaluate the transfer of partial measurements between independent experiments, we used 20 readouts from the genome-wide K562 screen to reconstruct essential-screen responses for the 668 of 677 targets without measured partners that had eligible genome-wide profiles. Direction recovery increased by 0.13 over gene knowledge (95% CI, 0.10–0.17), compared with a gain of 0.21 from within-screen readouts. Combining transferred readouts with gene knowledge increased recovery to 0.44, a gain of 0.18 over gene knowledge alone (95% CI, 0.16–0.21; Fig. 10m; Supplementary Table 10). These findings establish partial response measurement as a complementary setting to the prediction of entirely unmeasured perturbations, with predictive gains extending across independent experiments. Together, partner acquisition, cross-context measurements and selected-readout panels provide complementary routes to extending the predictive reach of perturbation atlases. The appropriate choice of measurement depends on where predictive information remains accessible: through molecular relationships, through measurements of the same perturbation in other contexts, or through informative expression readouts that reveal how a perturbation engages shared transcriptional programmes.

## Discussion

A central challenge in designing predictive perturbation atlases is to determine which additional measurements will provide information that is still missing. Our findings suggest that the predictive reach of a perturbation atlas depends on how its measurements are distributed across the molecular organization of the cell. Two screens of the same size may contain substantially different information about unmeasured perturbations, depending on which genes have been targeted, how their partners respond and how extensively those partners have been characterized. Quorum establishes a quantitative relationship between these properties and perturbation predictability, making the expected contribution of additional experiments estimable before their outcomes are observed. This shifts the question from how to extract predictive information from an existing atlas to how that information becomes available and how future experiments can supply it.

A first distinction underlying this shift is between biological knowledge and experimental information. Interaction networks, complex annotations and gene representations provide a means of relating genes whose responses have not been measured, but the existence of a molecular relationship does not specify how its members respond to perturbation. Annotations identify relationships through which response information can be shared, and the information available through those relationships depends strongly on experimental coverage. Withholding measured partners removed 80–90% of direction recovery among complex members in the development lines, with only partial compensation by nonlinear predictors. Matched-removal experiments further show that the biological composition of a training set shapes its predictive value at a fixed size. This dependence on experimental coverage offers a possible explanation for why more expressive architectures do not consistently improve prediction[12, 15]. It suggests that progress in perturbation prediction depends not only on developing better models but also on identifying and acquiring the experimental information those models need.

The distinct contributions of biological knowledge and experimental measurements become apparent when magnitude and direction are evaluated separately. Genetic dependencies capture much of the common response to essential-gene perturbation, while molecular relationships and measured responses inform direction. Conventional metrics can obscure this distinction[17]; evaluating the components separately, accounting for experimental reproducibility and controlling the availability of related perturbations can reveal which information a model has actually recovered. Such evaluation is particularly important for biological discovery, where expression changes distinguishing interventions may be more informative about gene function than their common response.

The second distinction, between limited coverage and limited shared information, is what the partner-coverage law makes quantitative. It extends the well-established observation that complex members produce similar responses[2] by expressing what this similarity implies for the next experiment, and its mathematical form draws on established principles of prediction reliability, with parallels to genomic selection[28]. Coherence determines the expected limiting recovery under the shared-response model, while the half-saturation count describes how rapidly that information accumulates. A poorly predicted perturbation in a coherent but sparsely sampled complex may benefit substantially from measuring partners; an equally poorly predicted target in a weakly coherent complex may require a different source of information; and a highly predictable perturbation may already have little additional partner information left to acquire. Prediction accuracy alone cannot distinguish these situations.

Separating these situations yields an interpretable acquisition objective that accounts for molecular reach and diminishing returns. A highly connected perturbation may reach many targets yet contribute little additional information if their shared responses are already well characterized. In an independent retrospective genome-wide evaluation, selection based on expected gains reduced the number of knockdowns required for matched direction recovery by 35–51% relative to random selection. The expected gain can be evaluated from the measured library and candidate memberships without repeatedly retraining a prediction model for each candidate, complementing active-learning and graph-based approaches[25, 26] and experimental innovations such as compressed Perturb-seq[48].

The hierarchical organization of predictive information suggests that the appropriate resolution of molecular knowledge depends on the experimental decision it supports. Across a screen, distributing measurements across complexes while accounting for diminishing returns captures much of the benefit of informed selection. Within a complex, partner identity can be decisive: shared structural cores and co-dependency help identify informative members, while specialized functions can generate distinct responses, as illustrated by RPL5/RPL11, EIF2B1 and RPP21. Complex-level relationships can therefore guide broad acquisition, whereas finer molecular substructure informs individual partner choices. The member-specific component of the coverage model can also contain biologically meaningful information about specialized molecular functions. Understanding these departures from shared responses is important both for improving prediction and for discovering functional differences among members of the same assembly.

The generalization of the coverage law across screens shows that a transferable principle need not imply universal parameter values. Although the relative coherence of complexes recurred across cellular contexts, the rate at which predictive information accumulated differed substantially between screens. These differences reflect molecular response sharing and measurement precision, while library composition shapes the molecular relationships available for prediction. The comparable recovery of overlapping iPSC and development-line targets illustrates how experimental coverage can shape apparent differences in predictability between cell types. Similarly, the common response defining magnitude represents different sources of variation across contexts, tracking proliferation-associated responses in several screens and RNA composition in HEK293T. Perturbation predictability should therefore be understood in relation to cellular context, the response component being predicted and the experimental information available.

Quantifying expected gains also identifies where additional partner measurements offer limited opportunities for further recovery. Completing partner coverage of the assigned CORUM complexes was predicted to recover only 3.4–6.1% of missing direction across the evaluated datasets. This estimate concerns the model and molecular resources considered here; independent measurements demonstrate that substantial reproducible information remains accessible beyond them. Our programme analysis reveals a distinction between the structure of a response and its predictability: responses can occupy a compact shared space even when gene knowledge cannot accurately specify the weights of individual programmes. Learning the space of possible responses and learning how interventions map into that space are distinct challenges. This raises a further question: to what extent can direction be separated into a component shared across perturbations and a component specific to an intervention relative to the available library? Such a decomposition could clarify which response information can be inferred from existing experiments and which requires direct characterization.

Where additional partner measurements offer limited expected gains, the organization of the remaining response information can guide the choice of complementary experiments. Cross-context measurements provide recurring target-associated information, while a small selected expression panel helps resolve how a target engages shared transcriptional programmes. Partial measurement constitutes a distinct prediction setting from that of entirely unmeasured perturbations. Together with partner acquisition, these approaches extend experimental design from deciding which genes to perturb to deciding which aspects of their responses to measure. Beyond perturbation choice, an equally fundamental question is how deeply each perturbation should be characterized, since shared and individual response components may require different numbers of cells and molecules per cell. Extending the quantitative coverage principle to cellular sampling and molecular depth could provide a more comprehensive basis for allocating experimental resources according to the biological information being sought.

The framework estimates expected recovery under a shared-response model, with aggregate gain forecasts more accurate than individual-target rankings. Specialized subunit functions and context-dependent responses can cause individual targets to depart from their partners, and additional molecular and same-target information offers opportunities to refine target-specific estimates. The HEK293T post-hoc calibration identifies the importance of a stable prediction baseline and coherence estimation. The experimental selection and targeted-readout evaluations were retrospective, and aggregate hide-and-reveal forecasts used measured reproducible direction energy. Prospective experiments will be important for evaluating acquisition strategies, estimating the relevant response properties from pilot measurements and validating the utility of targeted expression panels. Recurrence across screens with shared guides or donors may include experimental effects alongside biological information. More context-resolved molecular maps, broader perturbation libraries and independent guide designs offer opportunities to extend the framework and characterize the sources of predictive information more precisely.

Ultimately, building predictive virtual cells requires understanding which observations provide the information needed to predict cellular responses. Quorum establishes a quantitative link between the molecular organization of the cell, the predictive information contained in existing measurements and the gains accessible through additional experiments. This provides a foundation for designing perturbation atlases in which measurements are selected not only for the biological responses they reveal but also for the unmeasured responses they make possible to predict.

## Methods

### Study design and perturbation datasets

We used published CRISPR interference (CRISPRi) screens to investigate three questions: which information supports prediction of unmeasured perturbations, how much additional recovery can be expected from candidate measurements, and how these expectations can guide experimental selection. The development datasets were essential-gene Perturb-seq screens of K562 and RPE1 cells[2] and HepG2 and Jurkat cells[3], obtained from the knockdown-filtered release distributed with State[49]. The release retains perturbations whose mean raw target-gene count is below 30% of the control mean, cells whose target-gene count is below half of the control mean, and perturbations with at least 30 retained cells. The resulting datasets contained 1,338–1,534 eligible targets per line (median 53–109 cells per target). The original CRISPRi and Perturb-seq protocols are described in refs. [1, 50].

For evaluation across additional cellular contexts, we analysed a genome-scale CRISPRi screen of KOLF2.1J induced pluripotent stem cells (iPSCs)[29, 51] and a genome-scale screen of primary human CD4^+^ T cells from four donors[30]. Applying the same raw-count knockdown filters to the iPSC screen yielded a strong-perturbation subset of 1,584 targets with knowledge features. For T cells, we used released log fold changes and standard errors for pooled donors and each donor pair, retaining 1,240–1,299 targets per state after excluding off-target and non-knockdown targets. Cells at rest and 8 or 48 h after stimulation were analysed as three separate contexts. These datasets, together with the four development lines, constitute the eight datasets used in the principal cross-context analyses.

An independent genome-wide K562 screen[2] provided a second experimental measurement for shared targets and a test of the recurrence of subunit-specific responses. We retained 9,266 of 9,865 targets with at least 30 cells and no evidence of knockdown failure, defined as a target expressed in controls for which at least 70% of control expression remained.

For external selection tests, we analysed the genome-wide X-Atlas/Orion screens[31]. HCT116 (109 GEM batches, 3,409,169 cells and 18,292 targets before filtering) was used to evaluate individual-partner selection and coverage-law calibration. HEK293T (223 GEM batches, 4,534,299 cells and 18,310 targets before filtering) was used to evaluate batch acquisition. Cell-level expression contrasts were summed within targets and experimental halves. HCT116 partner-choice and coverage-law analyses started from 16,500 targets with at least 30 cells and no knockdown failure. Of these, three lacked a unique HGNC symbol and 180 had a batch-disjoint half with fewer than 15 cells, leaving 16,317 targets for the response-axis analyses. Applying the corresponding filters and requiring available knowledge features retained 15,799 HEK293T targets.

The four development screens and the genome-wide K562 screen used dual-guide constructs, with most targets represented by one construct and a minority by multiple constructs. Every shared target between pairs of development screens shared at least one construct. HCT116 and HEK293T used a common dual-guide library, with approximately 9,700 targets in each released screen carrying guide pairs also used in genome-wide K562. The iPSC genome-scale library used three individual CRISPick-designed guides per gene, with one guide represented per cell. The CD4^+^ T-cell library comprised two individual guides for most targets and partially shared guide sequences with the development screens under a 19-nucleotide matching criterion. Shared guide designs may contribute to cross-experiment response recurrence (Supplementary Methods, Section 1.1).

### Quantification of perturbation responses and readout selection

For count-based datasets, let *x*_*ij*_ be the raw count for readout gene *j* in cell *i*, and *L*_*i*_ the total UMI count of that cell as supplied by the data release. Expression was normalized as

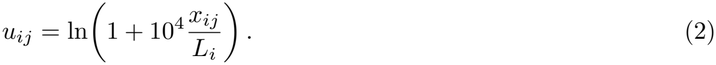

For a knockdown target *g*, let *I*_*g*_ denote its retained cells, *b*(*i*) the experimental batch containing cell *i*, and *ū*_0,*b,j*_ the mean normalized expression of readout *j* in non-targeting control cells from batch *b*. The perturbation response is the vector of mean expression changes relative to matched controls,

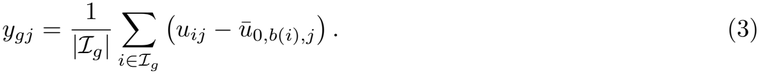

For the four development lines, we used released log(1+CP10k) values. All count-based screens, including HCT116 and HEK293T, used this cell-weighted response definition: summed contrasts were divided by the number of contributing cells. When a batch contained fewer than 50 control cells, controls were pooled across batches (three HepG2 GEM groups, one Jurkat GEM group, three genome-wide K562 GEM groups and one HEK293T batch). For primary T cells, released log fold changes and standard errors were retained on their original scale.

For each count-based screen except the genome-wide K562 reference, we selected 2,000 readouts using non-targeting control cells. The selection statistic was the log variance-to-mean ratio of CP10k expression, standardized within 20 equal-frequency bins of log mean expression. Targeted genes were excluded in the essential-gene and iPSC screens. Genome-wide K562 measurements were aligned to the essential-gene readouts for the repeat-measurement comparison; subunit-specific gene-set scores used the available expression measurements across all 8,248 released genes. For T cells, we retained 7,932 of 10,273 readouts whose median standard error across eligible knockdowns, valid splits and both donor halves was at most 0.5 in each of the three states.

For each target, we masked the perturbed gene, readouts with transcription start sites within 10 kb of the target’s transcription start site, and missing T-cell estimates or standard errors. Let *J*_*g*_ denote the unmasked readouts for target *g* and *M*_*g*_ its binary mask on the screen’s *d*-dimensional readout space.

### Experimental splits and estimation of reproducible signal

We estimated reproducible response variation using non-overlapping experimental halves A and B, with no batch shared between halves. The development datasets and iPSCs used five random batch-disjoint splits, each with at least 15 cells per half. The T-cell states used the three possible splits into disjoint donor pairs. The genome-wide K562 reference used one random split of GEM groups; HCT116 and HEK293T used one odd/even GEM-batch split. Standard evaluation scores predictions against half B; noise estimation uses sampling variances and both halves of training responses. Partial-response reconstruction evaluates both assignments of the input and evaluation halves.

Write the measured response in half *h* ∈ {*A, B*} as 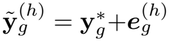, where 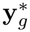 is the underlying reproducible response and 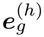 is measurement error. Under the assumptions of zero-mean errors that are uncorrelated across halves and with the underlying response,

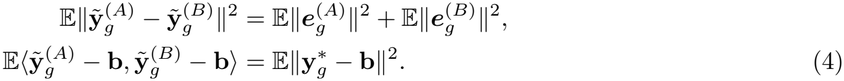

Here **b** is a reference estimated independently of the evaluated target. These identities separate reproducible signal from experimental noise without requiring equal sampling variances in the two halves.

For split *s* and half *h*, the sampling variance 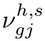 was estimated by dividing the sample variance of cell-level contrasts (equation (3); denominator *n*_*h*_ − 1 about the half mean) by the half-cell count *n*_*h*_. For T cells, it was the squared released standard error of the donor-pair estimate. Additional between-batch variance was estimated from the first valid split of each training target. We computed per-readout variances and covariances across training targets with that readout unmasked, retaining readouts represented in at least three such targets. The total additional variance was

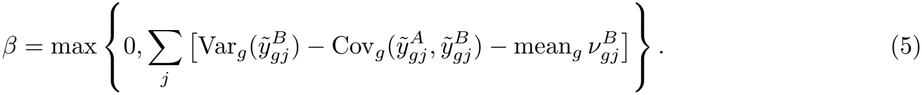

The fold-specific *β/d* was added to the sampling variance of each unmasked readout in each valid half-B split, giving 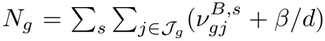. Subtracting *N*_*g*_ from the squared error of the mean-response baseline estimates reproducible response energy, following ref. [27].

### Response decomposition and noise-adjusted prediction metrics

Within each training fold and cellular context, let **b** be the mean response of the training knockdowns, and define the unit mean-response axis **t** = **b**/∥**b**∥ for non-zero **b**. For a response **y**_*g*_, the centred response **y**_*g*_ − **b** decomposes into a signed scalar magnitude and an orthogonal direction vector:

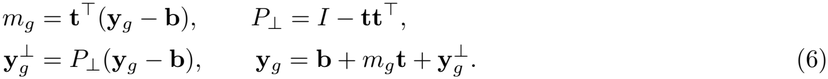

Magnitude is the signed departure from the training mean along its axis: for **y**_*g*_ = *k***b**, *m*_*g*_ = (*k* − 1) ∥**b**∥. Direction is the orthogonal expression vector with its original norm. Measured and predicted responses share the same reference and projection. With a global unit template, 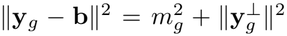. Applying this decomposition to zero-filled residuals preserves exact additivity of magnitude and direction errors in the recovered-fraction metric.

For a prediction **ŷ**_*g*_, write 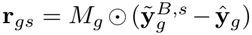 and 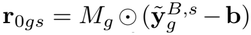, where ⊙ denotes entrywise multiplication. The prediction and baseline errors are *D*_*g*_ = ∑_*s*_∥**r**_*gs*_∥^2^ and *D*_0*g*_ = ∑_*s*_∥**r**_0*gs*_∥^2^, summing over all valid splits of each target. The recovered fraction over an evaluation set *G* is

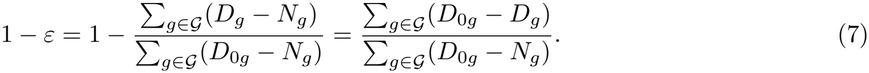

Recovery of zero corresponds to the mean-response baseline, one to recovery of all estimated reproducible signal, and negative values to errors larger than the baseline error. Finite-sample estimation allows values outside [0, 1]. We pool errors and energies before division, thereby weighting targets by their reproducible response energy rather than averaging target-level recovery ratios. The pooled denominator must be positive and sufficiently well estimated.

The recovered fraction builds on squared-error measures of prediction accuracy and noise-adjusted measures of explainable variance. Using the mean training response as the reference accounts for the substantial transcriptional changes shared among perturbations[12, 16, 17]. Normalizing residual error by the estimated reproducible response energy follows the formulation of ref. [27], with parallels to the fraction of explainable variance explained used in sensory neuroscience[52, 53]. We extend this formulation by decomposing reproducible response variation into additive magnitude and direction components and accounting for correlated measurement noise along the mean-response axis.

The magnitude errors are *D*_*M,g*_ = ∑_*s*_(**t**^⊤^**r**_*gs*_)^2^ and *D*_0*M,g*_ = ∑_*s*_(**t**^⊤^**r**_0*gs*_)^2^. Direction errors are *D*_⊥,*g*_ = *D*_*g*_ − *D*_*M,g*_ and *D*_0⊥,*g*_ = *D*_0*g*_ − *D*_0*M,g*_. To account for correlated measurement noise along the template, the fold-specific factor is estimated on the first valid split of training targets:

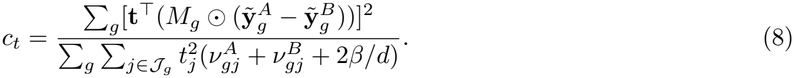

The magnitude noise is 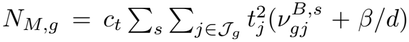, and direction noise is *N*_⊥,*g*_ = *N*_*g*_ − *N*_*M,g*_. Substituting the component errors and noise into equation (7) yields 1 − *ε*_*M*_ and 1 − *ε*_⊥_. Both the numerator and denominator of whole-response recovery equal the sums of their magnitude and direction counterparts.

When both models are evaluated with the same baseline, projection, readouts, noise estimate and targets, their difference in recovered direction is

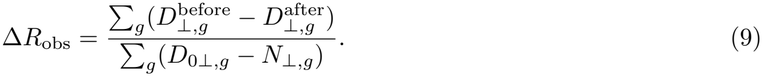

Retrospective acquisition comparisons use this common-reference formulation. The scoring reference may be estimated from all non-evaluation responses, including those revealed later, to keep the evaluation axis and denominator fixed. It is separate from the information available for candidate selection or forecasting.

The training reference **b** was calculated separately for each readout using its unmasked training entries. We zero-filled masked entries of centred training responses before projection onto the global unit template; ridge regression used these zero-filled centred responses, and partner moments used inner products in the full projected readout space. At evaluation, residuals relative to the prediction and baseline were likewise zero-filled before projection, whereas noise sums included only unmasked readouts. The recovered-fraction metric uses the global template without target-specific renormalization. Readout-level metrics use each target’s unmasked readouts; the illustrative Fig. 2d,e analyses renormalize the template over those readouts.

### Gene-level evaluation metrics

Pearson delta was calculated between predicted and half-B expression changes relative to controls over the 20 readouts with the largest absolute measured changes. Direction correlation was the Pearson correlation between predicted and measured directions after removal of the mean-response component. For sign agreement, we selected the 50 readouts with the largest absolute direction changes in half A and compared predicted signs with half-B signs; agreement between the two measured halves on the same readouts provided a reproducibility reference. Supplementary Methods, Section 1.2, specifies the readout-level metrics, heatmap selection and related evaluations.

### Gene holdouts and prediction settings

Five-fold cross-validation was performed over genes, using shared fold assignments among the four development lines and among the three T-cell states, and separate assignments for iPSCs and HCT116. The response-axis analyses used separate random folds over 16,317 HCT116 and 15,799 HEK293T targets (Supplementary Methods, Section 1.11). Random gene folds allow measured complex partners of an evaluation target to remain in training. Complex-grouped folds place targets linked by CORUM membership, including overlapping complexes, into common groups; connected groups larger than a fold are split along their weakest links and targets outside complexes balance the fold sizes. For the matched comparison of random and complex-grouped folds, we evaluated only CORUM-annotated targets with all measured complex partners absent from their complex-grouped training set. The target set and five knowledge sources were identical in both comparisons (Fig. 2c; Supplementary Methods, Section 1.3).

We distinguished three prediction settings by the information available about the evaluation target.

#### Unseen perturbations

The target’s measured response is not an input to the predictor in any cellular context. Prediction uses gene knowledge and measured responses of other perturbations in the destination context. Cross-line coherence priors may use other targets’ responses, excluding evaluation genes by name.

#### Cross-context prediction

Measurements of the same target in another cell type or state are additional inputs. The borrowing and conformity analyses use this setting.

#### Partial-response reconstruction

Selected expression readouts of the target are available and its remaining readouts are predicted. This includes within-screen reconstruction and transfer across independent experiments.

Model weights, feature standardization, regularization, training references and axes, noise parameters, complex moments and programme loadings were estimated from the relevant training data. The procedures for the cross-line priors, the development-fitted HCT116 partner score and nested cross-fitting for the combination coefficients are specified below. During retrospective screen replay, evaluation responses were reserved for scoring; evaluation-target identities were available for acquisition only in the target-informed setting. The external evaluations used within-target partner contrasts and random-fold calibration in HCT116, and a pilot-and-batch replay in HEK293T.

### Prior biological knowledge and the five-source prediction model

The five knowledge sources were STRING v12 protein-interaction neighbour profiles[32]; CORUM 3.0 protein complexes accessed through OmniPath[23, 54]; Reactome pathways[33] (release 97, pathway file dated 21 June 2026); Gene Ontology biological processes[34, 35] (ontology version 2026-07-26, from the 5 August 2026 release; human annotation file generated 21 May 2026); and DepMap 24Q2 Chronos genetic dependency profiles[36, 37, 55]. Reactome and GO files were downloaded on 11 October 2026. Each resource was represented by 64 features per gene using unsupervised reduction (feature construction and missing-value handling in Supplementary Methods, Section 1.3). Within a fold, features were standardized using training-gene means and standard deviations, replacing standard deviations below 10^−8^ by one, and clipped to [−6, 6]. Denote the standardized feature vector of gene *g* from source *s* by **z**_*gs*_ ∈ ℝ^64^.

The five-source predictor is a multi-output ridge regression with source-specific regularization[56]. If *d* is the number of response readouts, *B*_*s*_ ∈ ℝ^64×*d*^ and *w*_*s*_ ≥ 0 is a source weight with ∑_*s*_ *w*_*s*_ = 1, its prediction has the form

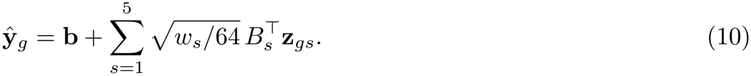

For fixed source weights, concatenating the scaled feature vectors 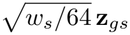 gives a ridge model with a common penalty *α* and objective

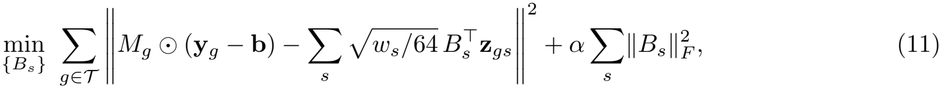

where *T* is the training set. Equivalently, the coefficients on the original standardized features have penalties 64*α/w*_*s*_ for *w*_*s*_ *>* 0, with zero-weight sources excluded. Source weights and regularization were selected by generalized cross-validation on training genes[57]. For a common design matrix *Z* of scaled features and centred response matrix *Y*, ordinary ridge has fitted values *H*_*α*_*Y*, with *H*_*α*_ = *Z*(*Z*^⊤^*Z* + *αI*)^−1^*Z*^⊤^; the generalized cross-validation criterion is 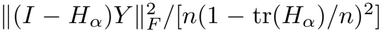, with *n* = |*T*| and masked centred entries of *Y* set to zero. We fitted ridge models by thin singular value decomposition, searching a logarithmic penalty grid and simplex source weights. Supplementary Methods, Section 1.3, specifies the search and residual-degrees-of-freedom constraint used for acquisition.

We quantified source contributions to magnitude and direction using exact Shapley attribution. For each of the 31 non-empty source subsets, we retained the relative weights of the full model, floored zero weights at 10^−6^ before renormalization, and reselected the ridge penalty by GCV. The empty subset was the mean-response baseline. For response component *q*, let *v*_*q*_(*A*) be its recovered fraction with knowledge subset *A* ⊆ *S*, |*S*| = 5. The exact Shapley contribution of source *s* is[58]

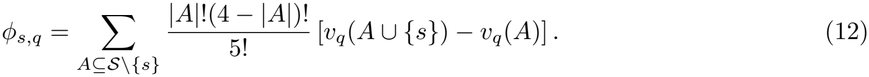

Contributions sum to *v*_*q*_(*S*) − *v*_*q*_(∅) and may be negative; we expressed them as percentages of this total. We evaluated DepMap alone, the four relational sources and the complete model on the same knockdowns. To relate measured magnitude to dependency, we calculated the fraction of DepMap lines with a target gene effect below −0.5 and computed Spearman correlation across targets.

Kernel ridge regression and multilayer perceptrons (MLPs) were evaluated using the same five sources, gene folds and matched complex-holdout targets. MLP performance was averaged over five training seeds. Supplementary Methods, Section 1.4, specifies the architectures, hyperparameter selection, ensembles, gene-embedding analyses and PIE comparison. As sensitivity analyses for potential information leakage through prior knowledge, we used resource versions predating the perturbation screens and excluded screened cell lines from DepMap (Supplementary Methods, Section 1.14). Although the knowledge resources were not constructed from the analysed response matrices, more recent annotations may incorporate findings from the published screens; the historical-resource analyses address this possibility.

### Derivation of the partner-coverage law

For a target gene *g* in molecular complex *c*, we model the reproducible direction and its measured counterpart as

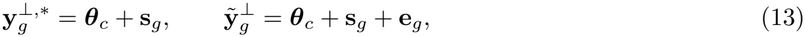

where ***θ***_*c*_ is the direction shared by complex members, **s**_*g*_ is the member-specific direction and **e**_*g*_ is measurement error. Define the second-moment energies *T* = E∥***θ***_*c*_∥^2^, *S* = E∥**s**_*g*_∥^2^ and *V* = E∥**e**_*g*_∥^2^. The three components are assumed mutually uncorrelated in second-moment inner products, with member-specific deviations and measurement errors also uncorrelated between genes. Under the homogeneous-complex model, all members have the same component energies; a new member has expected reproducible direction energy *T* +*S*.

Let *P*_*g*_ be the set of *n* measured partners used to predict *g*, with *g* ∉ *P*_*g*_, and let 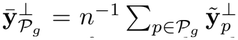 *n* > 0. The partner mean preserves the shared direction while reducing the contributions of uncorrelated member-specific responses and noise. The relevant second moments are

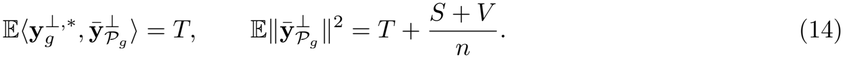

For a scalar-shrunk partner predictor 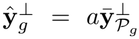, the expected error with respect to the underlying reproducible direction is therefore

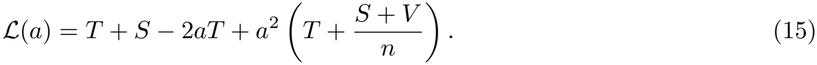

Minimizing this quadratic gives the optimal scalar shrinkage coefficient

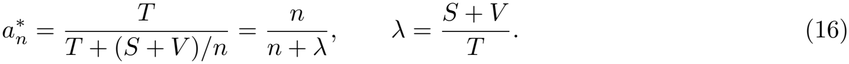

Under the homogeneous-complex model, the measured partners have symmetric second moments. When the covariance matrices of the shared response, member-specific response and measurement error are proportional to a common readout covariance matrix, the optimal linear predictor is a scalar multiple of the equally weighted partner mean (Supplementary Methods, Section 1.5). The expected reduction in squared error is *T* ^2^/[*T* + (*S* + *V*)*/n*]. Dividing by the reproducible energy *T* + *S* yields equation (1), namely

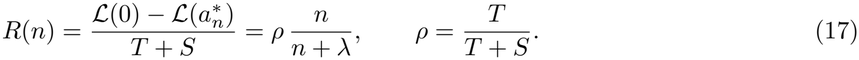

For *T >* 0, 0 *< ρ* ≤ 1 and *λ* = (1 − *ρ*)*/ρ* + *V/T*, linking half-saturation to member-specific variation and measurement noise. With no measured partners, the predictor returns zero direction. The asymptotic recovery *ρ* pertains to this homogeneous shared-response model.

The expected benefit of increasing the measured partner count from *n* to *n* + *k* is

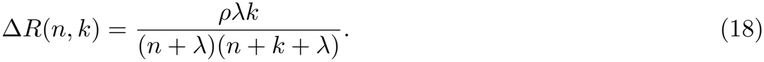

For fixed positive *ρ* and *λ*, marginal gains decrease with *n*. Extensions to non-exchangeable partners and the acquisition objective are given in Supplementary Methods, Section 1.5.

### Estimation of coherence and half-saturation

Prediction moments were estimated using training responses only. Let *T*_+_ contain training genes with at least one measured training partner, *P*_*g*_ the union of their distinct CORUM partners in training, and *N*_*g*_ = *T* \ (*P*_*g*_ ∪ {*g*}). The direction parts are formed by zero-filling centred responses and projecting onto the direction subspace over the full readout space. Write 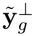 for the full-cell direction, and 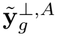 and 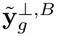 for the first valid split. The screen-wide estimators are

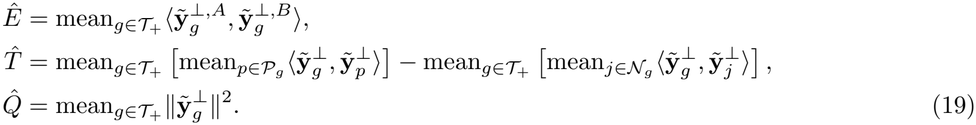

Inner products were averaged within genes before averaging across genes. The estimates were 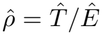 and 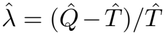. A non-positive shared-energy or half-saturation estimate resulted in zero direction prediction (the mean-response baseline) and zero forecast recovery.

For complex-specific estimation, let *m*_*c*_ be the number of measured training members of complex *c* and *M*_*c*_ = *m*_*c*_(*m*_*c*_ − 1)/2 the number of unordered pairs. Duplicate screened membership sets are counted once. The local shared energy 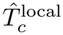 was the mean measured member-pair inner product minus the pair-weighted background (mean inner product across all non-partner training pairs). Local reproducible energy *E*_*c*_ was the mean first-split cross-half inner product, and total energy *Q*_*c*_ the mean full-cell squared direction norm across complex members. For each matched complex in the other development lines, we estimated the ratio of shared to reproducible energy using the source line’s own reference, excluding current evaluation genes by name. Ratios from lines with positive energy and at least one measured pair are clipped to [0, 1] and averaged with member-pair counts as weights to obtain 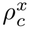. The prior energy 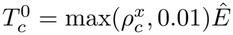, or 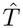 when the cross-line estimate is unavailable. The four development lines provide this prior for iPSCs, T cells and the genome-wide evaluations using complex-specific coherence. With a prior weight of three member pairs, *w*_*c*_ = *M*_*c*_/(*M*_*c*_ + 3), the estimates were

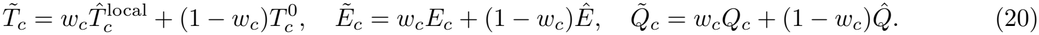

We capped the shared energy at the unshrunk *E*_*c*_ when positive, then applied a floor of 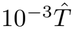. From the resulting 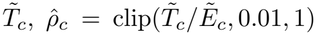 and 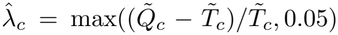. Sensitivity analyses used prior weights of one and ten member pairs.

### Molecular partner definitions and prediction rules

The primary molecular complex resource was CORUM 3.0, the version used to construct the knowledge features. Additional analyses used CORUM 5.3[42] (released 14 April 2026) and hu.MAP 3.0[24]. CORUM provides curated experimental complex memberships; hu.MAP integrates mass-spectrometry-based proteomic evidence and classifies assemblies into six confidence levels. Level-1 hu.MAP assemblies were defined as molecular cores. A core partner of a target is a member of its CORUM complex that also shares at least one hu.MAP core with that target. Analyses using hu.MAP partners irrespective of CORUM membership were performed separately.

The unified complex rule aligned partner prediction, recovery forecasts and rankings. For a target annotated to multiple complexes, we selected the complex with the greatest measured training membership among those with at least one measured member pair, breaking ties by predicted recovery and then membership order. Distinct training members of the selected complex, excluding the target, constituted its measured partner set 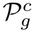, with 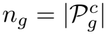. For a target *g* assigned to complex *c*, the predicted direction was

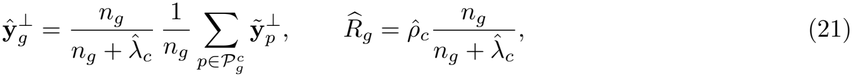

for *n*_*g*_ *>* 0, and zero direction and zero predicted recovery otherwise. When no complex has a measured pair, the screen-wide parameters and the union of distinct training partners replace the selected-complex parameters and set.

The common-coherence alternative used distinct partners across all annotated complexes (the union) and screen-wide parameters 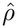 and 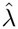. This rule was used for the measurement-depth comparison, hu.MAP-versus-CORUM comparison and primary HCT116 calibration. Knowledge-version controls compared the membership-ridge law and the most-measured-members partner predictor with local estimates, without cross-line priors or the energy cap (Supplementary Methods, Section 1.14). In the expanded-annotation hide-and-reveal arm, coherence was capped without the cross-line prior. The matched membership-shuffling control used the most-measured-members rule, capped coherence and local training measurements for each original and shuffled resource. The core-weighted and complex-specific acquisition variants used capped estimates without the cross-line prior.

### Calibration, controlled partner counts and matched-removal experiments

We compared the predicted recovery with the recovery of the partner predictor for held-out genes grouped by the number of distinct measured partners across all their CORUM complexes (the union count): 1, 2, 3–4, 5–8, 9–16, 17–32 and ≥ 33, merging bins with fewer than 20 genes into lower bins as specified in Supplementary Methods, Section 1.6. For each group, the observed recovery was calculated by pooling direction errors and reproducible energies (equation (7)). Define *E*_⊥,*g*_ = *D*_0⊥,*g*_ − *N*_⊥,*g*_. The corresponding predicted group recovery was

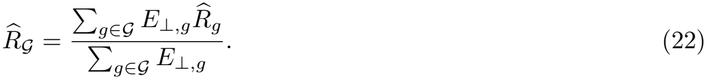

This retrospective weighting matches the denominator of observed recovery; measured target energies were used for calibration, not as prospective acquisition inputs. The pooled comparison included all evaluation genes with a measured partner. We summarized calibration by the number of coverage bins with forecasts inside the observed 95% bootstrap intervals and by the pooled forecast-minus-observed difference. Forecasts and observations were resampled jointly over genes where paired differences were evaluated. The coverage-law evaluation comprised 27 groups in the four development lines, 24 in iPSCs and T-cell states and seven in HCT116 (58 groups overall).

To isolate coverage effects within the same targets, we selected targets whose assigned complexes contained at least nine measured training members. Each target was predicted from 1, 2, 4 or 8 partners (20 random subsets at each count), or all available members. Recovery gains were computed relative to one partner on the same targets and scoring reference; paired intervals resampled complexes. For matched removal, we removed 25% or 50% of the training partner pool, or an equal number of training non-partners, in three random repeats. We refitted the five-source and partner predictors and evaluated the same targets with initially measured partners against the reference from the complete training fold.

### Analysis of forecast calibration and molecular substructure

To examine differences between forecast and observed recovery, we rebuilt the unified-rule calibration on the same targets, folds and fitted predictors, using the cross-line prior excluding evaluation genes. For each dataset, we decomposed the pooled forecast-minus-observed difference into terms arising from target–prediction alignment, predicted-response energy, reproducible-energy weighting and parameter clipping. Each term was normalized by the same pooled reproducible direction energy. The alignment term was further separated into the difference between regularized and raw training-pair shared energy, the difference between raw training-pair shared energy and realized held-out partner excess, and the held-out non-partner background. Relative shortfalls in partner excess were also computed with equal target weights. To assess the contribution of overlapping annotations, we calculated a training-only estimate of shared energy using leave-one-member-out partner excess for training members that would be assigned to the complex by the same selection rule. If this estimate was unavailable, the original pair estimate was retained. These diagnostics retained the original evaluated predictions.

Response strength was defined as *E*_⊥,*g*_*/S*_*g*_, where *S*_*g*_ is the number of valid evaluation splits. We compared gap contributions across within-dataset strength quintiles and repeated the pooled evaluation on targets above the lowest quintile with model fits and parameters unchanged. For the four development lines, an alternative strength ranking used the mean full-screen cross-half direction inner product of the same target in the other available development lines. We pooled line-level estimates by their arithmetic mean and obtained intervals using 1,000 gene-cluster bootstrap draws across shared gene symbols, preserving a sampled gene’s observations across lines.

To examine molecular substructure, we calculated the fraction of training partners used by the unified predictor that shared a high-confidence level-1 hu.MAP 3.0 core with each target. Targets assigned to complexes were grouped into those with exclusively same-core partners, mixed partners, exclusively outside-core partners with an annotated core, and no annotated core. Targets using the fallback predictor formed a separate group. Within each dataset, we calculated forecast-minus-observed recovery within each combination of core group and response-strength quintile. We standardized differences between the exclusively outside-core and exclusively same-core groups over the five strength quintiles using the dataset’s reproducible direction-energy shares as weights (classes assigned to complexes). The four-line analysis was repeated using the strength ranking from other development lines. These retrospective comparisons characterize associations with calibration at fixed response strength; the fitted predictor and evaluated outcomes were unchanged.

### Molecular substructure and assembly-specific partner selection

We compared core partners with random subsets of measured complex members of the same size and with all measured members, using a common screen-wide shrinkage rule. The all-eligible-complex analysis assigned each target to its CORUM complex with most measured training members among those with at least two, resolving ties by membership order. Targets required both a measured core and a measured non-core partner; random recovery was averaged over 20 matched subsets. The broad-complex analysis required at least 30 screened members and assigned targets to the largest eligible complex by screened membership, with five matched random draws at the actual core count. Sensitivity analyses varied the size threshold and excluded the spliceosome and mitochondrial-ribosome families.

We estimated pair coherence as the mean full-cell direction inner product minus the non-partner background, divided by the mean reproducible direction energy of the genes in the comparison. For the mitochondrial ribosome, we compared own-subunit, other-subunit and whole-assembly pools at partner counts of 1, 2, 4 and 8 (20 random draws per count). To distinguish response sharing from screen composition, we extended the partner moment model using within- and between-module moments and sampling probabilities without replacement, retaining a common shrinkage factor at each partner count across compositions. Supplementary Methods, Section 1.7, specifies the module assignments, moment equations, aggregation and counterfactual comparisons.

### Molecular membership and expansion of annotation coverage

To test whether specific molecular memberships carry predictive information, we randomized the screened gene–complex membership matrix by double-edge swaps, preserving complex sizes and each gene’s membership count. Original and randomized memberships were evaluated using the same most-measured-members rule, capped coherence estimates and local training measurements, without cross-line priors. To evaluate expanded annotations, we held the outer-fold five-source predictions and features fixed, changing only the partner predictions combined with them. Combination coefficients were fitted by least squares on training responses, using leave-self-out partner predictions and nested cross-fitted five-source predictions. For each outer evaluation fold, the five-source model was refitted for each remaining fold using the other three folds, excluding both the outer evaluation fold and the corresponding inner held-out fold. These inner predictions were used to estimate the combination coefficients, independently of the outer evaluation responses. Supplementary Methods, Section 1.7, specifies the membership controls, combination fit and separate feature-replacement analyses.

### Structural and functional determinants of complex coherence

For the descriptive analysis of complex properties, we estimated coherence from all eligible measured targets in complexes with at least four measured members and positive reproducible energy. These descriptive estimates were separate from held-out prediction. Core fraction was the proportion of member pairs sharing a level-1 hu.MAP core; co-dependency was the mean pairwise correlation of the members’ 64-dimensional DepMap feature vectors. Across 667 complex–cell-line observations (236 distinct complexes), we regressed coherence jointly on core fraction, log CORUM size, hu.MAP coverage, mean memberships per member, co-dependency, mean member essentiality and log measured-member count, with standardized features and line-specific intercepts. To examine recurrence across contexts, we calculated Spearman correlations of coherence over complexes with at least four measured members in both screens. Complex-level bootstrap draws kept repeated observations of each complex together (Supplementary Methods, Section 1.7).

### Biological analysis of subunit-specific responses

We examined ribosomal proteins, eIF2B and RNase P/MRP subunits using p53 and integrated stress response (ISR) target-gene scores. For gene set *A*, eligible readouts *U*_*g*_ defined for the corresponding analysis, and response vector **v**_*g*_, the score was the mean change over unmasked gene-set readouts, 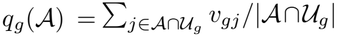. Measured subunit scores used full-cell expression changes. HEK293T programme comparisons used direction. In the ribosomal-protein p53 analysis, measured scores and corresponding out-of-fold five-source predictions used the same p53 target genes among the 2,000 local model readouts, with identical target-specific masks. The other subunit comparisons used their respective gene sets and available unmasked entries in the union of local and shared readouts, or among all 8,248 released expression measurements for genome-wide K562. Supplementary Methods, Section 1.7, specifies the gene sets, target eligibility, uncertainty estimation and individual subunit comparisons.

### Retrospective prediction of gains from additional partner measurements

For each fold in the eight principal datasets, we identified training knockdowns linked to at least one evaluation target under either annotation resource being compared. We randomly hid 25%, 50% or 75% of this pool (three repeats per fraction). Candidate identities and memberships were available, while hidden responses were excluded from predictor fitting and estimation of law parameters. The pre-reveal forecast for target *g* was

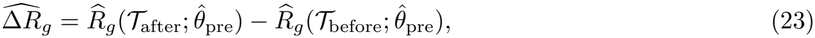

where 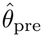 denotes parameters estimated from the initial measurements. We reapplied the unified complex rule at both coverage levels, allowing the assigned complex to change. Complexes without pre-reveal measured members receive the screen-wide pre-reveal parameters. The union-count fallback applies when no complex has a measured pair. For a fixed complex the difference equals equation (18). After reveal, we refitted both predictors. We scored pre- and post-reveal predictions on identical evaluation targets using the reference (mean, template and noise estimate) from the complete training set (equation (9)). For comparison with observed gains, we pooled forecasts using measured reproducible direction energies (equation (22)). Neither this common scoring reference nor these retrospective energy weights were inputs to pre-reveal candidate selection.

We quantified both target coverage and reproducible-signal coverage. If *G*_+_ is the subset of evaluation targets acquiring at least one measured partner upon reveal, target coverage is |*G*_+_|/|*G*| and reproducible-signal coverage is 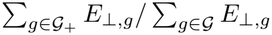. We calculated the observed and predicted gains separately in reached and unreached targets, using each subgroup’s reproducible direction energy as the denominator. To control for training-set size in the five-source model, an equal number of training knockdowns that were not partners of any held-out target under either annotation were hidden and subsequently revealed.

For the annotation–measurement factorial comparison, we evaluated CORUM 3.0 and CORUM 5.3 plus hu.MAP cores, before and after revealing hidden measurements. Let *R*_*am*_ be the direction recovered by the partner predictor, with *a* = 0, 1 denoting the original or expanded annotations and *m* = 0, 1 denoting the initial or expanded measurements. All conditions were scored on a common evaluation reference. The annotation-only effect was *R*_10_ − *R*_00_, the measurement-only effect was *R*_01_ − *R*_00_, the combined effect was *R*_11_ − *R*_00_, and their interaction was

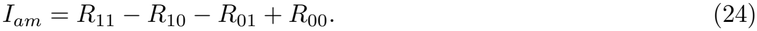

We report paired differences over the same evaluated targets and hiding repeats.

For individual-target gain ranking, we defined conformity as the uncentred cosine between a target’s full-cell direction and its measured CORUM partner mean in a source screen, using the source’s all-target reference. Available cosines were averaged across the other three development lines for development-line targets, or the four development lines for iPSC and T-cell targets, and clipped to [0, 1]. The conformity-adjusted forecast is 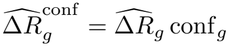. We evaluated the 50% hiding runs with CORUM 5.3 as the second annotation, restricting comparisons to genes with positive reproducible energy, increased CORUM 3.0 partner counts and available conformity. Observed per-gene gain is the change in direction error divided by *E*_⊥,*g*_. Spearman correlations use the three pooled hiding repeats. Fig. 6h uses 1,000 bootstrap resamples of genes, retaining their available repeat observations together; the separate comparison in Supplementary Methods Section 1.8 uses 1,000 independent resamples of gene–repeat rows.

### Quorum: law-guided selection of additional perturbations

Let *C* be the candidate set, *M*_0_ the initial measured set and *H* the evaluation set. The indicator *a*_*gh*_ equals one when candidate *g* is an annotated partner of recipient *h* in the union CORUM 3.0 partner graph, and zero otherwise. For any acquired set *A* ⊆ *C*, the available count for recipient target *h* is

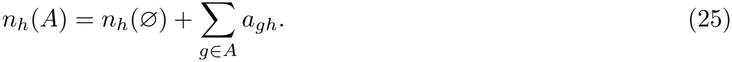

The primary Quorum rule uses common coherence and half-saturation across recipients. Omitting the common multiplicative coherence factor gives the acquisition objective, the summed expected increment in normalized recovery:

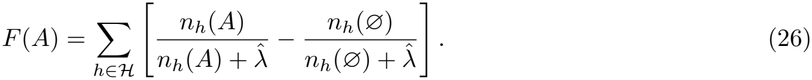

The candidate *g* ∉ *A* is scored by its marginal contribution

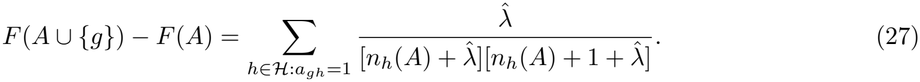

Candidate scores require molecular memberships, current partner counts and 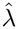, without candidate responses or evaluation-target energies. We selected greedily within each batch, updating counts after each selection. Ties within 10^−12^ of the largest gain were broken uniformly at random; once no positive gain remained, candidates were chosen at random. The acquisition objective is separate from the empirical five-source recovery evaluated after reveal.

For fixed recipients, non-negative partner weights and fixed positive law parameters, the objective is normalized, monotone and submodular; greedy selection achieves at least (1 − 1*/e*) of its optimum under a cardinality constraint (Supplementary Methods, Section 1.5). The guarantee applies to the fixed within-batch objective; empirical five-source recovery and acquisition with changing recipient sets were evaluated separately.

We evaluated complex-specific and core-weighted acquisition variants. In the weighted rule, the effective partner count was the sum of partner weights. A partner sharing the recipient’s hu.MAP core was assigned weight 1; other partners were assigned 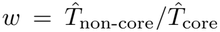, clipped to 0.05–1 and re-estimated from the available measurements at each acquisition round. The weight is set to one if either pair class has fewer than ten measured pairs or the estimated core shared energy is non-positive. The weighted rules use the same screen-wide 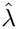 as the count-based rule. Recipient coherence is taken from its complex with most measured members among those with at least one measured member (ties by higher coherence), capped without the cross-line prior; recipients without measured members use clipped screen-wide coherence. All coherences, weights and half-saturation parameters are held fixed within a round. Before ten measured genes have a measured partner, the sequential rule uses *λ* = 2; if no partner signal is available, recipient coherences are set to one. The weighted marginal score is ∑_*h*_ *ρ*_*h*_[*f* (*n*_*h*_ + *w*_*hg*_) − *f* (*n*_*h*_)], with 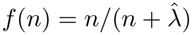.

One-partner coverage maximized the number of evaluation genes acquiring their first measured partner. Random selection sampled candidates without a biological score. GraphReach[26] was reimplemented as its selection step on the GO gene graph released with GEARS[6] (Harvard Dataverse 6934319), retaining the 20 neighbours of highest Jaccard similarity per gene and using one-hop reachability, with two hops as a sensitivity analysis. We compared the GraphReach selection step rather than its complete prediction pipeline, evaluating every selected set using the common five-source predictor. The alternative most-partners rule and additional selection controls are described in Supplementary Methods, Section 1.9.

### Sequential screen replay and measurement efficiency

Each development line was evaluated in ten random sequential replays. We reserved 30% of targets for evaluation, randomly selected 10% of all targets as a pilot, and used the remaining 60% as the candidate pool. Each round acquired another 5% of the full target set until 70% was measured. All strategies shared the pilot, candidate pool, evaluation set, acquisition budget and five-source predictor. After a batch was selected, its published responses were revealed, the law parameters updated and the five-source model refitted. We evaluated on the fixed reference calculated from all non-evaluation genes. The target-informed rule used evaluation-target identities but not their responses. Target-blind variants summed expected gains over all currently unmeasured targets (candidates and evaluation genes), with or without charging a selected candidate its own forecast (Supplementary Methods, Section 1.9).

We compared acquisition trajectories by trapezoidal integration of the difference in direction recovery from random selection, and by the number of measured knockdowns, including the pilot, required to match random selection’s recovery at approximately 25% coverage. For each split, the matched count was obtained by linear interpolation at the first crossing of the running maximum of the acquisition trajectory, with the random recovery at the evaluated budget closest to 25% as reference. Counts were averaged over splits reaching this recovery. If *m*_rule_ and *m*_random_ are the resulting mean counts, the saving is 100(1 − *m*_rule_*/m*_random_)%.

For K562, we counted reached complexes at 25% coverage (at least one measured target, including the pilot, and one evaluation target; duplicate screened membership sets counted once) and selections shared with Quorum’s first 50 post-pilot choices. Paired trajectory comparisons and their uncertainty used resampling of the ten random splits.

In a separate partial-reveal experiment, we withheld half of the CORUM 3.0 training partner pool, then revealed one quarter of those measurements selected by Quorum (using the pre-reveal half-saturation estimate), one-partner coverage or random selection. Using the unified partner predictor, we calculated Δ*R*_quarter_/Δ*R*_all_ on held-out targets with at least one CORUM partner among screened genes and positive reproducible direction energy. Both gains used the same initial measurement set. The gain fractions were ratios of repeat-averaged pooled gains; paired intervals for differences in gain fraction used 1,000 gene bootstrap draws retaining each gene’s available repeats together. Paired differences in absolute direction recovery between strategies used 1,000 independent resamples of gene–repeat rows.

### Measurement breadth versus depth and predictability ranking

We compared recovery from *n* partners measured using half of their cells with recovery from *n* − 1 partners using all their cells. The forecasts used common coherence and half-saturation estimates specific to each depth. We compared the signs of predicted and observed paired recovery differences across four coverage groups. The nominal total cell budgets were comparable at *n* = 2; for larger *n*, the deeper option used more cells. To assess predictability ranking, we ranked held-out genes by measured partner count or law-forecast recovery and evaluated the top 10% and 25% with the five-source predictor. Supplementary Methods, Section 1.9, specifies the depth resampling, forecasts and ranking procedures.

### External batch selection in HEK293T

The HEK293T acquisition and evaluation protocol was fixed before outcome inspection. Of 15,799 eligible targets, 4,740 formed a fixed evaluation set. Ten random pilots of 1,580 targets were drawn from the remaining genes, leaving 9,479 candidates per pilot. Each strategy selected one batch comprising 2.5%, 5%, 10% or 20% of all eligible targets, using pilot responses and gene knowledge. After reveal, we refitted the common five-source model and evaluated it on the fixed reference from all non-evaluation genes. Matched-recovery counts included the pilot.

For numerical gain calibration, we estimated complex-specific parameters and response-energy weights from pilot measurements only. Forecast recovery was calculated before and after acquisition using fixed pilot parameters and reapplying the unified complex rule; realized partner-predictor gains were evaluated after refitting on the expanded measured set. Under the protocol fixed in advance, the partner-predictor calibration used the updated measured-set mean and template. Separate post-hoc calibration analyses held the partner predictor’s mean and template at the pilot (the scoring reference was unchanged) and compared complex-specific and common-coherence forecasts. We also partitioned gains by CORUM membership, evaluated prediction of transcriptional programme scores and examined an alternative direction definition orthogonal to both response axes. Supplementary Methods, Sections 1.10–1.11, details the strategies, pilot-derived energy weights, statistical comparisons and sensitivity analyses.

### External single-partner selection and coverage-law calibration in HCT116

To test transfer of individual-partner selection, we formed HCT116 comparisons between two measured candidates in the same CORUM complex as a held-out target, one sharing a hu.MAP core and one outside it. The score combined core membership and the correlation of raw DepMap dependency profiles (HCT116 column excluded). Its coefficients were fitted in the four development lines and fixed before HCT116 evaluation. We required at least 50 cells per gene and 25 cells in each target half. Single-partner predictions were scored against half B using a leave-target-out reference. Ranking success was averaged first across eligible candidate pairs within each target and then across targets; equal scores were excluded and equal prediction errors counted as half a success. The pooled core-versus-non-core recovery comparison used a common single-partner shrinkage weight fixed in the development lines, with local shrinkage evaluated separately. We calibrated both the common-coherence predictor and the predictor using the unified complex rule in random gene folds (Supplementary Methods, Section 1.10).

### Cross-context coverage, response axes and magnitude prediction

We compared direction recovery and partner coverage across targets with and without measured CORUM partners in their training folds, including the 384 iPSC targets represented in at least one development library. To examine the meaning of magnitude across contexts, we constructed an essential-gene axis from the mean training response of common-essential knockdowns (DepMap gene effect below −0.5 in at least half of models), retaining the mean-response reference. In HEK293T we also evaluated direction orthogonal to both axes. Descriptive associations used screen-wide axes and correlations from cross-half covariances between magnitude and S-phase transcription, total UMI count, ribosomal-protein count fraction and long-gene count fraction. We evaluated the contribution of local iPSC fitness measurements under matched folds. Supplementary Methods, Section 1.11, specifies the projections, noise-adjusted correlations and covariate and fitness definitions.

### Prediction using same-target measurements across cellular contexts

In the cross-context prediction setting, we combined the local five-source prediction with the measured response of the same target in other cellular contexts. The source contexts were the other three development lines for each development line, the four development lines for iPSCs (384 overlapping targets), and the other two activation states for each T-cell state. We centred each source response on its screen-wide masked mean, aligned readouts by gene symbol and averaged available centred values across sources measuring both target and readout. Entries unavailable in every source were set to zero. After applying the destination mask, we projected the vector orthogonally to the destination fold’s global template. Let 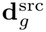 denote the averaged, aligned and projected source direction and 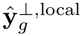 the destination five-source prediction. The combined prediction is

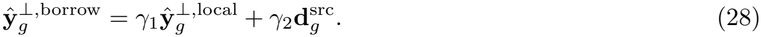

The coefficients were fitted by least squares using training genes with destination and source measurements. Training-gene local predictions were obtained by nested cross-fitting: for training fold *j*, the model was refitted excluding both fold *j* and the outer evaluation fold. Targets without a source response receive the scaled local prediction 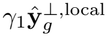. For the shuffle control, source vectors were permuted once per fold among training targets and among evaluation targets with a source profile, and combination weights were refitted. We compared the combined and local predictions on the same evaluated genes and readouts, using paired resampling of targets. T-cell source and destination measurements come from the same four donors and guide-design framework.

To express cross-context gains on the full-response scale, we partitioned evaluation targets by the presence of a measured CORUM partner. For subgroup 𝒢_*s*_, the gain contributed to the full reproducible response was calculated as

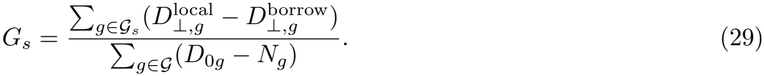

For Fig. 9k, 𝒢 includes all evaluated targets in the development lines and T-cell states, and the 384 shared targets in iPSCs. For Fig. 10g, 𝒢 includes all 1,584 iPSC targets, including the scaled local predictions of targets without source measurements. Both the numerator and denominator refer to the same designated target set. The contributions of the two subgroups sum to the total gain.

### Quantitative budget of unrecovered response

For the random-fold five-source evaluation, let *E*_*q*_ = ∑_*g*_ (*D*_0*q,g*_ − *N*_*q,g*_) be the pooled reproducible energy of component *q* ∈ {*M*, ⊥} and let *E*_all_ = ∑_*g*_(*D*_0*g*_ − *N*_*g*_). Recovered and unrecovered energies of that component are

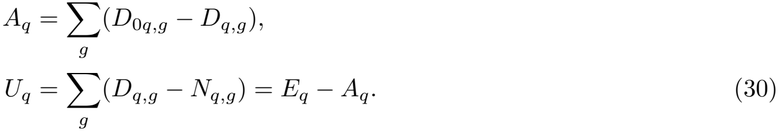

By additivity of the component errors and noise, *E*_all_ = *E*_*M*_ + *E*_⊥_ = *A*_*M*_ + *U*_*M*_ + *A*_⊥_ + *U*_⊥_. The budget expresses all four quantities relative to *E*_all_. We then partitioned unrecovered direction into contributions from targets outside CORUM 3.0 complexes and complex members, using each target’s unrecovered direction energy *U*_⊥,*g*_ = *D*_⊥,*g*_ − *N*_⊥,*g*_.

For a target *g* belonging to an annotated complex, let *n*_train,g_, *n*_screen,g_ and *n*_full,g_ be the numbers of its other complex members in the training fold, in the entire screen and in the annotation resource, respectively. With 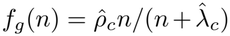 for the complex selected by the unified rule, the forecast gains from incorporating withheld screened partners and from measuring new, previously unscreened partners are

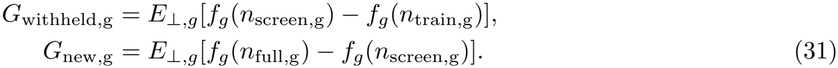

For this budget, if no complex has a training pair, the complex with most training members receives screen-wide parameters; if no other member is screened, the largest CORUM record containing the target is used with *n*_train,g_ = *n*_screen,g_ = 0. The full count is the greater of the selected record’s size minus one and its screened partner count. Per-target energies and increments enter the sums directly. Within each dataset and bootstrap draw, we capped the sum of predicted gains at the non-negative pooled unrecovered direction of complex members. When the cap bound, both gains were scaled by the same ratio of unrecovered energy to summed predicted gain. The remaining unexplained direction was the unrecovered energy of complex members minus these capped gains. The gain shares in the full-response budget are ∑_*g*_ *G*_withheld,g_*/E*_all_ and ∑_*g*_ *G*_new,g_*/E*_all_. The fraction of missing direction attributed to remaining annotated partners is

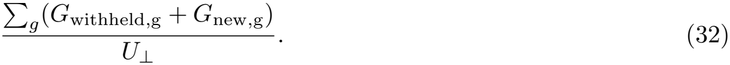

We counted the union of unscreened members of selected complexes, counting each new knockdown once. Intervals used the paired gene-bootstrap draws of the five-source response budget. The resulting partition describes estimated remaining recovery under the specified partner model and annotations.

### Independent-screen reference and recurrence of unexplained direction

We evaluated repeat measurements for the 1,351 shared targets between the essential-gene and genome-wide K562 screens on all 2,000 essential-screen readouts (1,963 shared). Genome-wide responses were centred and rescaled using shared training genes and evaluated on the same destination reference, masks and scoring episodes. A separate analysis adjusted the repeat-measurement reference for source cell-sampling variance. To examine cross-line recurrence, we projected full-cell and half-specific prediction residuals in their respective contexts, aligned common readouts and compared same-target cosines with randomized target identities. We estimated shared unexplained energy using cross-line inner products and within-line split-half energies. Supplementary Methods, Section 1.12, specifies the repeat-measurement and residual-energy estimators and randomized control.

### Recurring transcriptional programmes and partial-response reconstruction

We fitted a programme basis within each training fold using singular value decomposition of the centred, zero-filled full-cell direction matrix. The first *K* = 20 right singular vectors *V*_*K*_ were rotated by orthogonal varimax to obtain loadings *L* for programme coverage; descriptive programme labels used a basis learned from all valid targets (Supplementary Methods, Section 1.13). For first-valid-split directions 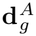 and 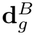, the represented share of reproducible direction is

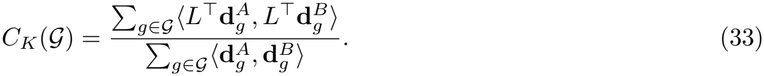

We grouped targets into those with a measured CORUM 3.0 partner, those lacking such a partner but having one in CORUM 5.3 or hu.MAP 3.0, and those without a measured partner in any of these resources. All partner counts were defined within the training fold.

For reconstruction, we used unrotated loadings scaled by 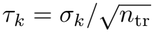. Here *n*_tr_ is the number of training genes. Readouts were selected by column-pivoted QR of [*V*_*K*_, **t**]^⊤^; larger panels were extended by maximum leverage. The 50-readout panel contained 21 QR pivots and 29 leverage additions. For a target’s unmasked selected readouts *R*, we used only the selected normalized expression changes centred on the training mean, 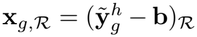, and jointly estimated magnitude and programme weights using *A*_*R*_ = [*V*_*K,R*_ diag(***τ***), **t**_*R*_]:

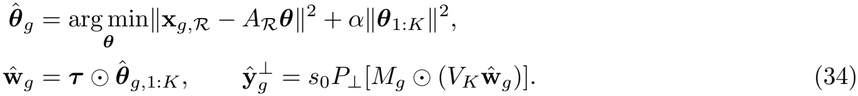

The magnitude coefficient was unpenalized, and the penalty and scale *s*_0_ were fitted using training data. Input expression changes retained whole-library UMI normalization from the transcriptome-wide experiment.

Reconstruction and matched knowledge predictions were scored on the same unmeasured readouts, using zero-filled residuals before global projection. The independent experimental half supplied the evaluation response, with both input/evaluation assignments scored for each valid split. We compared selected panels with 20 nested random panels, averaging gene-level errors and energies over draws before pooling.

For independent-screen transfer, 668 of 677 essential-screen K562 targets without measured CORUM 3.0 partners had eligible genome-wide profiles. Inputs were the selected expression coordinates from the genome-wide screen; the programme basis was learned from essential-screen training genes. Transfer scales and combination coefficients were fitted within the training-gene split. As in the expanded-annotation comparison, combination coefficients were fitted using nested cross-fitted five-source predictions of training genes, obtained from models excluding both the outer evaluation fold and the corresponding inner held-out fold. All comparisons used identical essential-screen scoring episodes and complementary readouts. Supplementary Methods, Section 1.13, details the selection algorithm, regularization, noise calculation, cross-experiment normalization, combination fitting and paired evaluation.

### Statistical analysis and software

Unless otherwise specified, we calculated 95% percentile confidence intervals from 1,000 gene-bootstrap draws, using paired draws for comparisons on the same targets. Pooled recovery and gains were recalculated from resampled error and energy sums, retaining individual energies without clipping and requiring positive pooled reproducible energy. For cell-based splits, each half required at least 15 cells; genes without a valid split were omitted.

For within-complex coverage subsampling (Fig. 3d) and coherence analyses (Fig. 5), we resampled complexes, retaining repeated line observations together in the coherence analyses. Matched-count and pair-coherence comparisons (Fig. 4) used gene-level resampling. Figure 6h and the partial-reveal gain-fraction comparisons resampled genes with their repeat observations together; the supplementary absolute-gain and conformity comparisons independently resampled gene–repeat rows. Development-line screen replays resampled the ten splits, whereas HEK293T comparisons resampled evaluation genes with pilots averaged within each draw. Programme and module analyses resampled genes using stored per-gene sums, after averaging random-panel or random-partner draws. Bootstrap calculations reweighted evaluated outcomes with fitted predictors held fixed. Complex-block resampling provided an additional sensitivity analysis.

Analyses were performed in Python 3.12 using NumPy, SciPy, scikit-learn and PyTorch. Code, data sources and stored analysis outputs are described in Code availability and Data availability. Supplementary Methods, Sections 1.1–1.15, provides additional implementation settings and derivations; supporting analyses are reported in Supplementary Results, Sections 2.1–2.13.

## Data availability

All source datasets analysed are public. The knockdown-filtered release of the K562, RPE1, HepG2 and Jurkat screens is distributed with State on Hugging Face (arcinstitute/Replogle-Nadig-Preprint, file replogle.h5ad); the original K562 and RPE1 data, including the genome-wide K562 screen, are on figshare (doi:10.25452/figshare.plus.20029387) and the HepG2 and Jurkat data on GEO (GSE264667). The KOLF2.1J iPSC screen is on figshare (doi:10.25452/figshare.plus.27261219), the CD4^+^ T-cell screen on GEO (GSE314342), with the processed files analysed here in the authors’ public bucket (s3://genome-scale-tcell-perturb-seq/marson2025_data/), and the X-Atlas/Orion HCT116 and HEK293T screens on figshare (doi:10.25452/figshare.plus.29190726) and Hugging Face (Xaira-Therapeutics/X-Atlas-Orion). Knowledge sources were obtained from STRING v12.0, CORUM 3.0 (through OmniPath) and 5.3, hu.MAP 3.0, Reactome, the Gene Ontology and DepMap 24Q2 (doi:10.25452/figshare.plus.25880521); versions, sources and checksums, and release dates and licences where recorded, are listed in the code repository (DATA_SOURCES.tsv). The X-Atlas/Orion screens are distributed under the CC BY-NC-SA 4.0 licence, which also applies to the values derived from them in the source data. No explicit licence is stated for the knockdown-filtered four-line release, the original GEO HepG2 and Jurkat deposit, or the analysed CD4^+^ T-cell files; public redistribution of their derived files remains subject to confirmation of applicable permissions. The repository indexes the analysis outputs and available panel-level Source Data tables underlying the figures (paper/source_data.md).

## Code availability

The analysis code and the command-line tool Quorum, which applies the partner-coverage law to gene lists, are hosted at https://github.com/JeanWen-Lab/quorum-screen. The code is deposited in Zenodo with reserved DOI 10.5281/zenodo.25322956. The intermediate and result files underlying the reported findings are organized into four Zenodo records according to the licences of the source datasets (reserved DOIs: 10.5281/zenodo.25322972, 10.5281/zenodo.25322976, 10.5281/zenodo.25326448 and 10.5281/zenodo.25322981). Private access to the archived code and files is provided to editors and reviewers during peer review. The code and data records will be released upon publication, subject to applicable source-data licences and redistribution permissions.

## Author contributions

L.D. conceived the original research idea, designed the study, developed the theoretical framework and computational methods, implemented the algorithms, performed the analyses, and prepared the initial manuscript and figures. J.W. supervised the research and contributed to the conceptual development, methodological refinement, design of additional analyses and interpretation of the findings. L.D. and J.W. jointly refined the scientific concepts, mathematical formulations and biological interpretations. J.W. led the substantial redesign of the figures and restructuring of the manuscript’s scientific narrative, with contributions from L.D. Both authors critically evaluated the results, revised the manuscript and approved the final version.

## Acknowledgements

We thank the members of the Wen laboratory at the John Curtin School of Medical Research for valuable discussions and feedback, and Peiran Lin for providing computing resources. We gratefully acknowledge the researchers and consortia who generated and made publicly available the perturbation datasets and molecular knowledge resources used in this study.

## References

[1] Dixit, A. et al. Perturb-Seq: dissecting molecular circuits with scalable single-cell RNA profiling of pooled genetic screens. Cell 167, 1853–1866.e17 (2016).

[2] Replogle, J. M. et al. Mapping information-rich genotype-phenotype landscapes with genome-scale Perturb-seq. Cell 185, 2559–2575.e28 (2022).

[3] Nadig, A. et al. Transcriptome-wide analysis of differential expression in perturbation atlases. Nature Genetics 57, 1228–1237 (2025).

[4] Bunne, C. et al. How to build the virtual cell with artificial intelligence: Priorities and opportunities. Cell 187, 7045–7063 (2024).

[5] Roohani, Y. H. et al. Virtual Cell Challenge: toward a Turing test for the virtual cell. Cell 188, 3370–3374 (2025).

[6] Roohani, Y., Huang, K. & Leskovec, J. Predicting transcriptional outcomes of novel multigene perturbations with GEARS. Nature Biotechnology 42, 927–935 (2024).

[7] Wenkel, F. et al. TxPert: using multiple knowledge graphs for prediction of transcriptomic perturbation effects. Nature Biotechnology 10.1038/s41587-026-03113-4 (2026).

[8] Lin, Z. et al. Evolutionary-scale prediction of atomic-level protein structure with a language model. Science 379, 1123–1130 (2023).

[9] Chen, Y. & Zou, J. Simple and effective embedding model for single-cell biology built from ChatGPT. Nature Biomedical Engineering 9, 483–493 (2025).

[10] Cui, H. et al. scGPT: toward building a foundation model for single-cell multi-omics using generative AI. Nature Methods 21, 1470–1480 (2024).

[11] Verma, R. et al. PIE: generalizing perturbation effects across unseen perturbations, contexts and datasets. Preprint at 10.64898/2026.10.02.756297 (2026).

[12] Ahlmann-Eltze, C., Huber, W. & Anders, S. Deep-learning-based gene perturbation effect prediction does not yet outperform simple linear baselines. Nature Methods 22, 1657–1661 (2025).

[13] Csendes, G., Sanz, G., Szalay, K. Z. & Szalai, B. Benchmarking foundation cell models for post-perturbation RNA-seq prediction. BMC Genomics 26, 393 (2025).

[14] Kernfeld, E., Yang, Y., Weinstock, J. S., Battle, A. & Cahan, P. A comparison of computational methods for expression forecasting. Genome Biology 26, 388 (2025).

[15] Wu, Y. et al. PerturBench: benchmarking machine learning models for cellular perturbation analysis. Advances in Neural Information Processing Systems 38, 106937–106977 (2025).

[16] Miller, H. E. et al. Deep learning perturbation models can outperform baselines on calibrated metrics. Nature Biotechnology 10.1038/s41587-026-03307-w (2026).

[17] Viñas Torné, R. et al. Systema: a framework for evaluating genetic perturbation response prediction beyond systematic variation. Nature Biotechnology 44, 1050–1059 (2026).

[18] Liang, H. & Singh, R. COMPASS: component-wise inference of shared and gene-specific perturbation response. Preprint at 10.64898/2026.08.03.742643 (2026).

[19] Liu, Q. et al. Transcriptional perturbation effects remain structured beyond the leading global trend. Preprint at 10.64898/2026.10.05.756839 (2026).

[20] Molina, A. & Zhang, X. Perturbation response decomposition enables biologically aligned generalization to unseen perturbations and cellular contexts. Preprint at 10.64898/2026.07.24.740459 (2026).

[21] Pan, J. et al. Interrogation of Mammalian Protein Complex Structure, Function, and Membership Using Genome-Scale Fitness Screens. Cell Systems 6, 555–568.e7 (2018).

[22] Wainberg, M. et al. A genome-wide atlas of co-essential modules assigns function to uncharacterized genes. Nature Genetics 53, 638–649 (2021).

[23] Giurgiu, M. et al. CORUM: the comprehensive resource of mammalian protein complexes—2019. Nucleic Acids Research 47, D559–D563 (2019).

[24] Fischer, S. N. et al. hu.MAP3.0: atlas of human protein complexes by integration of >25,000 proteomic experiments. Molecular Systems Biology 21, 911–943 (2025).

[25] Huang, K. et al. Sequential optimal experimental design of perturbation screens guided by multi-modal priors. Research in Computational Molecular Biology (RECOMB 2024), Lecture Notes in Computer Science 17–37 (2024).

[26] Panagopoulos, G., Lutzeyer, J. F., Ennadir, S., Vazirgiannis, M. & Pang, J. Graph-based subset selection for efficient training of gene perturbation models. Transactions on Machine Learning Research https://openreview.net/forum?id=S5YDiO3Oox (2026).

[27] Anonymous. How many measured genes is a prior worth? Unseen-perturbation prediction as decoding. Accepted at ICLR 2027; OpenReview preprint at https://openreview.net/forum?id=Q7VeIf1Ekn (2026).

[28] Rincent, R. et al. Maximizing the reliability of genomic selection by optimizing the calibration set of reference individuals: comparison of methods in two diverse groups of maize inbreds (Zea mays L.). Genetics 192, 715–728 (2012).

[29] Nourreddine, S. et al. A genome-scale CRISPRi perturbation atlas of human induced pluripotent stem cells. Nature Biotechnology (2026).

[30] Zhu, R. et al. Genome-scale perturb-seq in primary human CD4+ T cells maps context-specific regulators of T cell programs and human immune traits. Cell 189, 6988–7012.e17 (2026).

[31] Huang, A. C., Hsieh, T.-H. S., Zhu, J., Michuda, J. et al. X-Atlas/Orion: genome-wide Perturb-seq datasets via a scalable fix-cryopreserve platform for training dose-dependent biological foundation models. Preprint at bioRxiv 10.1101/2025.06.11.659105 (2025).

[32] Szklarczyk, D. et al. The STRING database in 2023: protein–protein association networks and functional enrichment analyses for any sequenced genome of interest. Nucleic Acids Research 51, D638–D646 (2023).

[33] Milacic, M. et al. The Reactome pathway knowledgebase 2024. Nucleic Acids Research 52, D672–D678 (2024).

[34] Ashburner, M. et al. Gene Ontology: tool for the unification of biology. Nature Genetics 25, 25–29 (2000).

[35] Gene Ontology Consortium. The Gene Ontology knowledgebase in 2023. Genetics 224, iyad031 (2023).

[36] Tsherniak, A. et al. Defining a cancer dependency map. Cell 170, 564–576.e16 (2017).

[37] Dempster, J. M. et al. Chronos: a cell population dynamics model of CRISPR experiments that improves inference of gene fitness effects. Genome Biology 22, 343 (2021).

[38] Spearman, C. Correlation calculated from faulty data. British Journal of Psychology 3, 271–295 (1910).

[39] Brown, W. Some experimental results in the correlation of mental abilities. British Journal of Psychology 3, 296–322 (1910).

[40] Henderson, C. R. Best linear unbiased estimation and prediction under a selection model. Biometrics 31, 423–447 (1975).

[41] Falconer, D. S. & Mackay, T. F. C. Introduction to Quantitative Genetics 4th edn (Longman, Harlow, 1996).

[42] Steinkamp, R. et al. CORUM in 2024: protein complexes as drug targets. Nucleic Acids Research 53, D651–D657 (2025).

[43] Donati, G., Peddigari, S., Mercer, C. A. & Thomas, G. 5S ribosomal RNA is an essential component of a nascent ribosomal precursor complex that regulates the Hdm2-p53 checkpoint. Cell Reports 4, 87–98 (2013).

[44] Fischer, M. Census and evaluation of p53 target genes. Oncogene 36, 3943–3956 (2017).

[45] Schoof, M. et al. eIF2B conformation and assembly state regulate the integrated stress response. eLife 10, e65703 (2021).

[46] Pavitt, G. D., Yang, W. & Hinnebusch, A. G. Homologous segments in three subunits of the guanine nucleotide exchange factor eIF2B mediate translational regulation by phosphorylation of eIF2. Molecular and Cellular Biology 17, 1298–1313 (1997).

[47] Smith, E. M., Ly, J., Haug, S. & Cheeseman, I. M. RNase MRP subunit composition and role in 40S ribosome biogenesis. Nature Structural & Molecular Biology 33, 20–33 (2026).

[48] Yao, D. et al. Scalable genetic screening for regulatory circuits using compressed Perturb-seq. Nature Biotechnology 42, 1282–1295 (2024).

[49] Adduri, A. K. et al. Predicting cellular responses to perturbation across diverse contexts with State. Cell 189, 5914–5931.e20 (2026).

[50] Gilbert, L. A. et al. Genome-scale CRISPR-mediated control of gene repression and activation. Cell 159, 647–661 (2014).

[51] Pantazis, C. B. et al. A reference human induced pluripotent stem cell line for large-scale collaborative studies. Cell Stem Cell 29, 1685–1702.e22 (2022).

[52] Sahani, M. & Linden, J. F. in How linear are auditory cortical responses? (eds Becker, S., Thrun, S. & Obermayer, K.) Advances in Neural Information Processing Systems, Vol. 15 109–116 (MIT Press, Cambridge, MA, 2003). URL https://proceedings.neurips.cc/paper/2002/hash/7b4773c039d539af17c883eb9283dd14-Abstract.html.

[53] Cadena, S. A. et al. Deep convolutional models improve predictions of macaque V1 responses to natural images. PLOS Computational Biology 15, e1006897 (2019).

[54] Türei, D. et al. Integrated intra- and intercellular signaling knowledge for multicellular omics analysis. Molecular Systems Biology 17, e9923 (2021).

[55] DepMap, Broad. DepMap 24Q2 Public. Figshare+ 10.25452/figshare.plus.25880521 (2024).

[56] Nunez-Elizalde, A. O., Huth, A. G. & Gallant, J. L. Voxelwise encoding models with non-spherical multivariate normal priors. NeuroImage 197, 482–492 (2019).

[57] Golub, G. H., Heath, M. & Wahba, G. Generalized cross-validation as a method for choosing a good ridge parameter. Technometrics 21, 215–223 (1979).

[58] Shapley, L. S. in A value for n-person games (eds Kuhn, H. W. & Tucker, A. W.) Contributions to the Theory of Games, Volume II 307–317 (Princeton University Press, Princeton, NJ, 1953).

